# Towards automated development of computational biology methods

**DOI:** 10.64898/2026.12.01.770660

**Authors:** Alistair Turcan, Elizabeth Dorans, Jason Kwon, Kangcheng Hou, Jane Siwek, Jishnu Das, Maria Chikina, Luca Pinello, Lei Li, Alkes L. Price, Kexin Huang, Martin Jinye Zhang

## Abstract

Computational method development is central to biological discovery, but struggles to keep pace with rapidly evolving and increasingly complex data types, as developing each new method requires extensive literature review, experimentation with diverse modeling and data integration strategies, and time-consuming software implementation. AI agents hold great promise for automating and accelerating method development, but existing approaches struggle to scale to large codebases and overlook substantial opportunities for integrating vast and diverse biological datasets. We introduce TusoAI, an agentic AI system that autonomously develops novel computational biology methods through a joint code-and-data-space optimization over repository scale codebases and dozens of auxiliary biological datasets. TusoAI emulates the research cycle by grounding the search space in scientific literature and iteratively experimenting with new modeling and data integration strategies while prioritizing efficiency and interpretability and requiring little in LLM API cost to run. We further integrate TusoAI’s optimization strategy with the general-purpose biomedical AI agent Biomni to enable fully open-ended method development purely from natural language. We applied TusoAI to advance the state of the art across 14 problems in computational biology, spanning single-cell and spatial genomics, protein biology, and statistical and functional genetics. Across 9 single-cell and spatial genomics tasks with established benchmarks, TusoAI developed novel, domain-specific algorithms for just 10$ that achieve 4.3–40.6% improvements in predictive performance and 4.9–59.8x improvements in computational efficiency over the best published methods. In peptide-MHC interaction prediction, TusoAI substantially redesigns the machine learning model behind the leading method to improve cross-MHC-class prediction AUROC from 0.744 to 0.928. Applied to enhancer-gene linking, TusoAI parses dozens of functional genomics data sources to build a supervised framework with 23 new features that achieves up to 375.7% greater enrichment of distal enhancer-gene links compared to the next best methods. To enhance regulatory variant-effect prediction, TusoAI autonomously built a shared supervised framework on top of AlphaGenome integrating 42 complementary genomic features such as conservation and population-level information with cross-validation over thousands of candidate models to improve 14 separate prediction tasks by up to 45%. In missense variant-effect prediction, TusoAI develops a zero-shot, functionally informed method integrating 18 protein and genomic context priors to predict pathogenicity and functional fitness, outperforming on ClinVar and DMS benchmarks. Applied to unseen gene perturbation prediction, TusoAI develops a CPU-based machine learning framework integrating 9 carefully tuned gene embeddings with an ensemble of models each capturing perturbation-specific effects to achieve up to 32.17% higher performance across 27 distinct evaluation metrics. In summary, TusoAI represents a powerful and accessible foundation towards automating computational method development and accelerating biological discovery.

## Introduction

Recent advances in high-throughput sequencing have enabled the measurement of diverse molecular phenotypes at unprecedented speed and scale, providing deep biological insights and accelerating therapeutic development^1–4^. However, the development of effective computational methods has struggled to keep pace with the rapid emergence of increasingly complex data types, as developing such methods manually requires reviewing extensive literature, testing numerous modeling strategies, integrating diverse data modalities, and implementing robust software^5–10^. AI agents have demonstrated strong capabilities in performing complex scientific tasks^11^, such as synthesizing relevant literature^12^, reasoning about biological and methodological questions based on empirical data^13^, and generating domain-specific code^14^. Leveraging agentic AI to automate computational biology method development holds great promise for accelerating the scientific research cycle and thereby advancing discoveries in biology and medicine at scale.

General-purpose biomedical AI systems can construct complex bioinformatics workflows and perform large-scale data analyses^15–19^, but are less well suited to developing and optimizing the individual computational methods underlying these workflows, which may require extensive code development and experimentation with diverse modeling and data integration strategies. Specialized agentic systems can develop and optimize computational methods using feedback from quantitative benchmarks^20–27^, but they typically focus on optimizing relatively short scripts rather than large codebases containing thousands of lines of code^20–23,27^, which are challenging for agents to comprehend and optimize within realistic budget constraints. Moreover, they primarily focus on code-space optimization^20–27^, overlooking the common and effective paradigm for improving computational biology methods through the integration of heterogeneous auxiliary datasets^28–31^. A more detailed summary of existing work is provided in Supp. Table 1. Developing an agentic system that enables scalable joint code-and-data optimization could substantially accelerate computational biology method development.

Here, we introduce TusoAI, an agentic AI system that autonomously develops novel computational biology methods through joint code-and-data-space optimization over repository-scale codebases and dozens of auxiliary biological datasets. TusoAI emulates a scientist’s research cycle by grounding the search space in scientific literature and iteratively experimenting with candidate methods, adaptively prioritizing promising search directions based on empirical feedback and favoring simpler solutions among similarly performing candidates, while requiring little in LLM API cost to run. We further integrate TusoAI with the general-purpose biomedical AI agent Biomni^15^ to enable fully open-ended method development beyond prespecified repositories and datasets from purely natural language. We applied TusoAI to advance the state of the art across 14 problems in computational biology (Table 1), including 9 well-recognized tasks in single-cell and spatial genomics with extensive established benchmarks alongside 5 major research challenges: peptide-MHC binding prediction^32^, enhancer-gene linking^30,31^, regulatory variant-effect prediction^29^, missense variant-effect prediction^33,34^, and unseen-gene perturbation prediction^28,35,36^. We followed the evaluation procedures and used the benchmarks from the corresponding original studies, and evaluated the developed methods on independent datasets and in new evaluation settings not encountered during method development to assess generalizability.

**Table 1.**
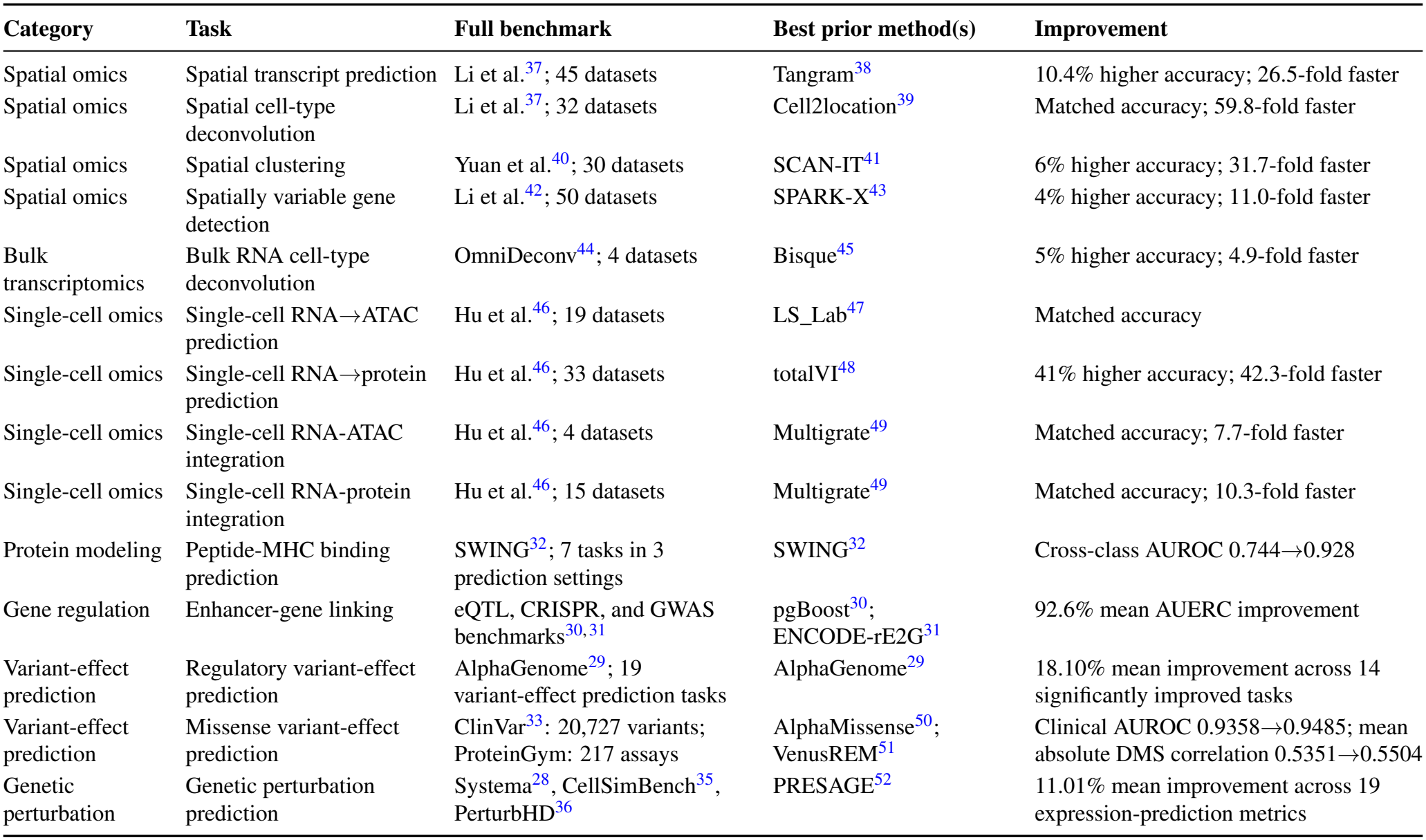
Applications of TusoAI. We report the biological categories, tasks, complete benchmark coverage, reference methods, and principal improvements for the 14 problems studied. Benchmark counts include development and evaluation data; improvements use the evaluation populations specified in the corresponding Results sections. “Matched” denotes no significant difference under the benchmark comparison rule. Runtime speedups are reference-to-developed-method runtime ratios. For enhancer-gene linking, the mean averages relative AUERC gains across both reference methods, all 3 benchmarks, and 6 minimum-distance thresholds, using odd-chromosome eQTL and CRISPR evaluations and all-chromosome GWAS evaluations. The regulatory variant-effect prediction mean includes the 14 significantly improved tasks. The perturbation mean includes the 19 Systema, CellSimBench, and PerturbHD expression-prediction metrics compared with PRESAGE, using the direction-adjusted score ratios defined in Fig. 7. These results correspond to Figs. 2–7. Numerical results and benchmark definitions are reported in Supp. Tables 2, 4, 7, 8, 10, 12, and 14.

| **Category** | **Task** | **Full benchmark** | **Best prior method(s)** | **Improvement** |
|---|---|---|---|---|
| Spatial omics | Spatial transcript prediction | Li et al.<sup>37</sup>; 45 datasets | Tangram<sup>38</sup> | 10.4% higher accuracy; 26.5-fold faster |
| Spatial omics | Spatial cell-type deconvolution | Li et al.<sup>37</sup>; 32 datasets | Cell2location<sup>39</sup> | Matched accuracy; 59.8-fold faster |
| Spatial omics | Spatial clustering | Yuan et al.<sup>40</sup>; 30 datasets | SCAN-IT<sup>41</sup> | 6% higher accuracy; 31.7-fold faster |
| Spatial omics | Spatially variable gene detection | Li et al.<sup>42</sup>; 50 datasets | SPARK-X<sup>43</sup> | 4% higher accuracy; 11.0-fold faster |
| Bulk transcriptomics | Bulk RNA cell-type deconvolution | OmniDeconv<sup>44</sup>; 4 datasets | Bisque<sup>45</sup> | 5% higher accuracy; 4.9-fold faster |
| Single-cell omics | Single-cell RNA→ATAC prediction | Hu et al.<sup>46</sup>; 19 datasets | LS_Lab<sup>47</sup> | Matched accuracy |
| Single-cell omics | Single-cell RNA→protein prediction | Hu et al.<sup>46</sup>; 33 datasets | totalVI<sup>48</sup> | 41% higher accuracy; 42.3-fold faster |
| Single-cell omics | Single-cell RNA-ATAC integration | Hu et al.<sup>46</sup>; 4 datasets | Multigrate<sup>49</sup> | Matched accuracy; 7.7-fold faster |
| Single-cell omics | Single-cell RNA-protein integration | Hu et al.<sup>46</sup>; 15 datasets | Multigrate<sup>49</sup> | Matched accuracy; 10.3-fold faster |
| Protein modeling | Peptide-MHC binding prediction | SWING<sup>32</sup>; 7 tasks in 3 prediction settings | SWING<sup>32</sup> | Cross-class AUROC 0.744→0.928 |
| Gene regulation | Enhancer-gene linking | eQTL, CRISPR, and GWAS benchmarks<sup>30,31</sup> | pgBoost<sup>30</sup>; ENCODE-rE2G<sup>31</sup> | 92.6% mean AUERC improvement |
| Variant-effect prediction | Regulatory variant-effect prediction | AlphaGenome<sup>29</sup>; 19 variant-effect prediction tasks | AlphaGenome<sup>29</sup> | 18.10% mean improvement across 14 significantly improved tasks |
| Variant-effect prediction | Missense variant-effect prediction | ClinVar<sup>33</sup>: 20,727 variants; ProteinGym: 217 assays | AlphaMissense<sup>50</sup>; VenusREM<sup>51</sup> | Clinical AUROC 0.9358→0.9485; mean absolute DMS correlation 0.5351→0.5504 |
| Genetic perturbation | Genetic perturbation prediction | Systema<sup>28</sup>, CellSimBench<sup>35</sup>, PerturbHD<sup>36</sup> | PRESAGE<sup>52</sup> | 11.01% mean improvement across 19 expression-prediction metrics |

## Results

### TusoAI overview

TusoAI is an agentic AI system that autonomously develops novel computational biology methods by reviewing the literature and iteratively testing new ideas to improve candidate methods as human computational biologists do (Fig. 1a). It takes as input a computational method, optional auxiliary datasets, and a benchmark with an evaluation metric *J*(·); it returns an improved method through automatic optimization over code and data to maximize *J*(·). The method codebase may span a large repository, with individual code sections specified by the user for local optimization to ensure scalability; the auxiliary datasets provide complementary biological information and are typically from different modalities than the primary benchmark measurements used for method development and evaluation; and the evaluation metric *J*(·) returns a scalar score for a given method. TusoAI consists of 2 main steps. First, TusoAI generates a search space for code and data optimization in the form of a 3-level knowledge tree based on existing literature, LLM domain knowledge, and initial exploration of auxiliary datasets: (i) optimization targets such as individual code sections or auxiliary datasets, (ii) high-level directions within each target such as cell-state representation multimodal integration, (iii) and concrete strategies within each direction such as accounting for cross-individual variation or engineering new distance-based SNP-gene features. Second, TusoAI iteratively improves the method by adaptively sampling optimization targets and the corresponding directions, performing local mutations by implementing and evaluating the corresponding strategies, and using empirical feedback to maintain a diverse set of promising solutions for subsequent iterations. Please see Methods for more details.

**Fig. 1.**
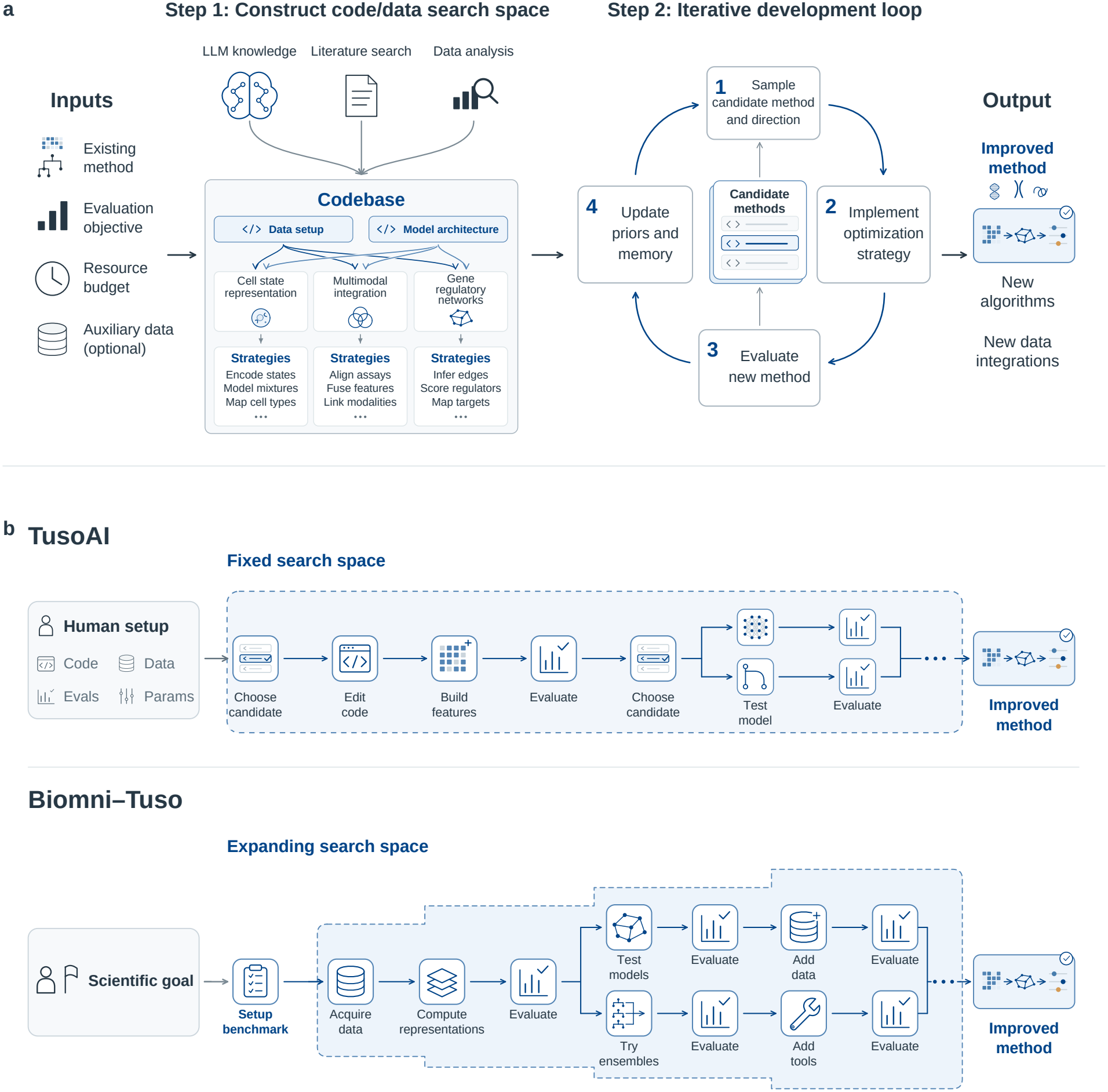
Overview of TusoAI and Biomni-Tuso. **(a)** Schematic of computational biology method development using TusoAI. Inputs comprise an initial computational method, a benchmark returning an evaluation metric, a resource budget, and optional auxiliary datasets. Existing literature, domain knowledge, and data analysis guide the construction of a knowledge tree comprising optimization targets, research directions, and implementation strategies. Candidate modifications are implemented and evaluated iteratively. Evaluation feedback updates the search priorities, while candidate selection preserves diverse methods satisfying the performance and efficiency criteria. **(b)** Comparison of the method-development workflows of TusoAI and Biomni-Tuso. TusoAI operates on prespecified code and data targets. Starting from a natural-language task description, Biomni-Tuso can establish the initial method and evaluation procedure and expand the available datasets, representations, and tools during development. Details of both workflows are provided in Methods.

We highlight 3 key advances. First, TusoAI supports joint code-and-data-space optimization, going beyond code-only optimization to enable the systematic integration of diverse auxiliary datasets. Second, TusoAI achieves robust and efficient optimization, scaling to repository-scale codebases and dozens of large-scale auxiliary datasets at low LLM API cost by explicitly modeling how a computational biologist develops methods: grounding the search space in scientific literature, adaptively prioritizing promising search directions based on empirical feedback, and favoring simpler and more computationally efficient candidate methods. This reduces the burden of the agent to reason over massive histories to prioritize useful directions, thus enabling the use of smaller and cheaper language models. Third, we deeply integrate TusoAI’s method development strategies with the general-purpose biomedical AI agent Biomni^15^ (Fig. 1b), which enables substantially more flexible and powerful method development, including optimization over the full codebase rather than prespecified code sections and dynamic incorporation of new auxiliary datasets, with optimization starting from natural language rather than manual setup. We refer to this integrated version as Biomni-Tuso. Please see Methods and Supplementary Note 1 for more details, including comparisons with the preliminary version^23^ and between TusoAI and Biomni-Tuso.

We applied TusoAI and Biomni-Tuso to develop and improve methods for 14 problems in computational biology, spanning single-cell and spatial genomics, protein biology, and statistical and functional genetics (Table 1). We first applied TusoAI to systematically develop computational methods across 9 well-recognized challenges in single-cell and spatial genomics, for which extensive benchmarks have been constructed to facilitate method development and evaluation. We next leveraged TusoAI to directly improve established state-of-the-art methods for 2 problems: improving SWING’s machine learning model^32^ for peptide-MHC binding prediction and improving pgBoost^30^ by integrating ENCODE-rE2G’s raw genomics datasets^31^ for enhancer-gene linking. Finally, we leveraged Biomni-Tuso to perform open-ended method development from just natural language without prespecifying any modeling framework or auxiliary datasets for 3 major challenges in computational biology: regulatory variant-effect prediction for 19 benchmarks from AlphaGenome^29^, missense variant-effect pathogenicity and functional fitness prediction^33,34^, and unseen-gene perturbation prediction^28,35,36^. We used the same evaluation procedures and benchmarks as in the corresponding original studies, evaluated the developed methods on independent datasets and in new evaluation settings not encountered during method development to assess generalizability, and compared the methods with both established state-of-the-art methods for each task and methods developed by 4 alternative agents: AutoResearch^21^, AutoScientists^24^, OpenEvolve^27^, and Biomni^15^ (Table 1; Supp. Tables 2, 4, 7, 8, 10, and 12; Methods).

### Systematically advancing the state-of-the-art across single-cell and spatial genomics

We first applied TusoAI to build new state-of-the-art methods across 9 diverse settings in single-cell and spatial genomics, for which large-scale benchmarks have been constructed to evaluate performance and robustness across realistic biological settings^37,40,42,44,46^ (mean 25.8 datasets per benchmark; Table 1; Supp. Table 2; Data Availability). This includes molecular prediction accuracy (RNA-to-protein, RNA-to-ATAC, spatial transcript prediction), cell alignment (RNA–ATAC and RNA–protein integration), composition estimates (bulk and spatial deconvolution), tissue-region recovery (spatial clustering), and spatial expression patterns (spatially variable gene detection) each evaluated using paired experimental measurements, annotated tissue sections, or simulations with known cell proportions or spatial expression patterns. These benchmarks are substantially more comprehensive than those commonly used in evaluating machine learning agents^53,54^. We used TusoAI without additional data because these tasks can be addressed primarily using new algorithms instead of new data, alongside providing a fair comparison across agents with the same budget; Biomni-Tuso is compared in an alternate iteration-matched setting below. We considered AutoResearch^21^, AutoScientists^24^, and OpenEvolve^27^, an open-source implementation of AlphaEvolve^26^, as agent baselines; ERA^25^ was not included because it is not publicly available. Each agent received the same $10 budget, development data, evaluation procedure, and simple starter code, implemented as a single Python function to facilitate agentic evolution. TusoAI used GPT-5.4 Nano, and we used Claude 5 Sonnet for the comparator agents following related work^24^ and the Claude Code requirement of AutoScientists and AutoResearch. Developed methods were evaluated against the strongest published method using the original benchmark’s metrics. We exclude the subset of the benchmark used for development from evaluation to remain cautious, although we note that methods built by agents do not memorize the development data the same way a machine learning model memorizes its training data and thus further analyze the generalization across development and evaluation datasets. Please see the Methods section for more details.

Results are reported in Fig. 2a,b and Supp. Table 2. We reached 2 main conclusions. First, TusoAI developed new methods that significantly improved upon the previous state of the art in 5 of 9 tasks (*P* < 0.001 in each), and tied state of the art performance in the other 4. The relative improvements were 40.6% for RNA-to-protein prediction over totalVI, 10.4% for spatial transcript prediction over Tangram, 6.0% for spatial clustering over SCAN-IT, 5.1% for bulk RNA cell-type deconvolution over Bisque, and 4.3% for spatially variable gene detection over SPARK-X. AutoResearch and OpenEvolve significantly improved 2 tasks each and matched another 4 and 2, respectively, whereas AutoScientists improved in 0 and matched 3. TusoAI was the only evaluated agent whose methods consistently improved or matched the leading method on all 9 tasks. Detailed accuracy and runtime comparisons are reported in Supp. Fig. 1. We attribute this advantage to the combination of domain knowledge and efficient search over biological algorithms. The comparator agents’ greater emphasis on general machine learning approaches, rather than task-specific biological modeling, likely contributed to their lower performance. Second, the methods developed by TusoAI were substantially more efficient than the leading published methods in 8 of 9 tasks (Fig. 2c; Supp. Table 2). Remarkably, TusoAI built CPU-based methods for 8 tasks, including those where the leading methods relied on GPUs for acceleration, such as 26.5-fold faster spatial transcript prediction than Tangram^38^ and 59.8-fold faster spatial cell-type deconvolution than Cell2location^39^. In contrast, the other agents did not explicitly reward efficient implementations and produced methods that were less accurate, slower, or both across several tasks (Supp. Fig. 1). TusoAI’s efficiency criteria favors algorithms that retain predictive performance with simpler code and lower computational requirements. As single-cell and spatial studies start to measure orders of magnitude more cells across larger tissue regions and more patients, accurate and computationally efficient methods will be critical for interpretation^55^.

**Fig. 2.**
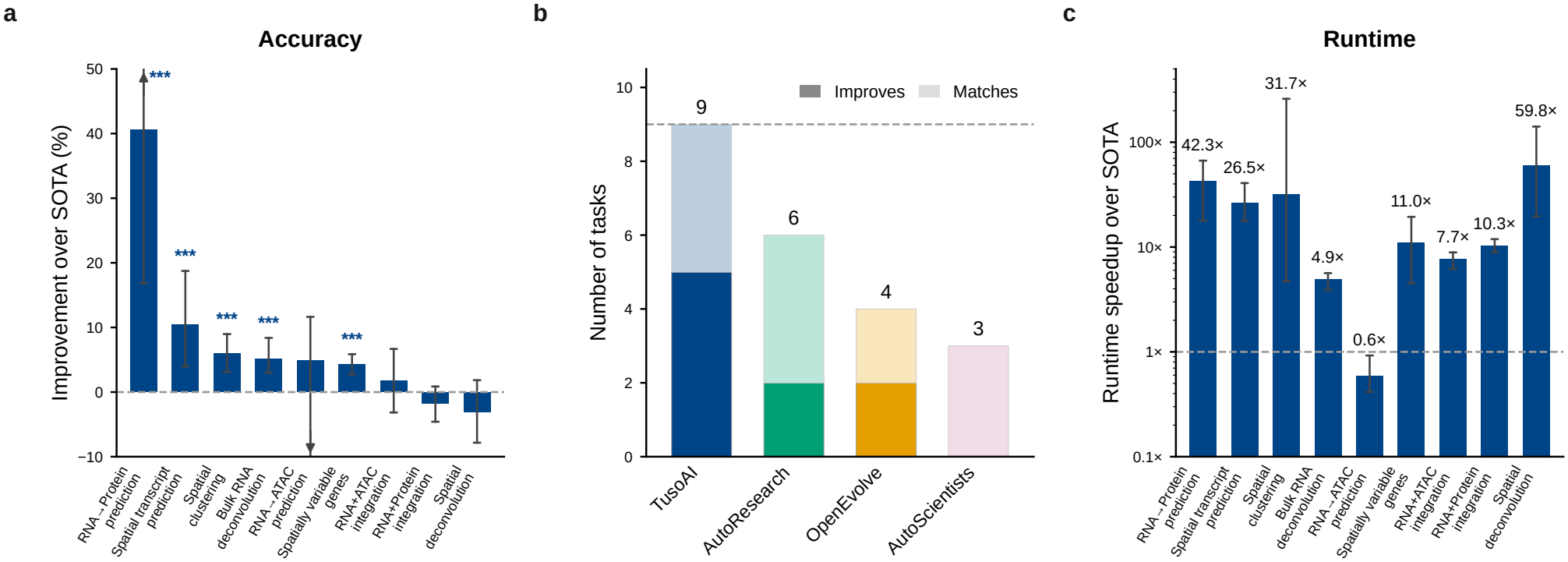
Single-cell and spatial genomics benchmark results. **(a)** Percentage improvement in task-specific benchmark performance over the strongest eligible published reference across 9 tasks. Error bars denote 95% confidence intervals from 10,000 paired bootstrap samples of the evaluation data, using the task-specific aggregation and resampling procedures described in Methods. Stars indicate significant improvements over the reference (one-sided normal-approximation tests; *, *P* < 0.05; **, *P* < 0.01; ***, *P* < 0.001). **(b)** Numbers of tasks significantly improved or matched by TusoAI, AutoResearch, AutoScientists, and OpenEvolve. Each agent received the same starting method, development benchmark, and $10 budget. “Matched” denotes no significant difference under the task-specific comparison rule. **(c)** Runtime speedup relative to the most accurate published method. Values are geometric means of published-to-developed-method runtime ratios; values greater than 1 indicate faster execution. Unless otherwise specified, runs used an Intel x86 CPU with eight threads and an NVIDIA A10G GPU for GPU-enabled methods. Among the single-cell and spatial agent-developed methods, only RNA-Protein integration used a GPU. Numerical results and benchmark definitions are reported in Supp. Table 2. Additional agent, LLM-backbone, benchmark, and development-versus-evaluation comparisons are reported in Supp. Figs. 1–4, and development histories are reported in Supp. Fig. 5. The developed methods are described in Supp. Notes 3-11.

We highlight two representative examples of the methods developed by TusoAI and how they incorporate intuitive, domain-specific modeling choices (descriptions of all methods reported in Supp. Notes 3-11). For spatial transcript prediction, TusoAI constructed a weighted similarity mapping from spatial measurements to single-cell reference expression, emphasizing informative shared genes and transferring unmeasured transcripts through normalized similarity weights. In contrast, leading method Tangram uses iterative gradient-based optimization of a cell-to-location mapping^38^ with a direct expression-transfer calculation. Explicitly weighting informative genes may improve the identification of reference cells with similar biological states and reduce the influence of noisy or uninformative genes on the predicted spatial expression. For RNA-to-protein prediction, TusoAI combined complementary RNA representations, data-derived gene modules, and sequencing-quality covariates with regularized regressions for shared protein programs and protein-specific residuals. This approach directly targets protein prediction, in contrast to totalVI’s joint variational generative model^48^, and may improve accuracy by capturing protein-specific departures from shared expression programs while accounting for sequencing-quality differences that can obscure biological RNA-protein relationships.

We performed 4 secondary analyses to support our conclusions. First, we compared GPT-5.4 Nano with three alternative LLM backbones: Kimi-K3, GLM 5.2, and Claude 5 Sonnet. Results are reported in Supp. Fig. 2 and Supp. Table 2. The numbers of tasks improved were 5 for GPT-5.4 Nano, 3 for Kimi-K3, 3 for GLM 5.2, and 2 for Claude 5 Sonnet, and in only 2 tasks (spatial transcript prediction and spatially variable genes) is the performance significantly different between each alternate LLM and GPT-5.4 Nano. Second, we applied Biomni-Tuso to 6 protein-biology tasks from MLS-Bench^56^, using an iteration-matched comparison with 20 iterations per task to improve selected components of deep learning models, following the MLS-Bench protocol. We used Biomni-Tuso in this setting because GPU computation costs outweighed LLM API costs and the benchmark required a small, fixed iteration budget. Results are reported in Supp. Fig. 3 and Supp. Table 3. Biomni-Tuso significantly improved upon the best benchmarked model in 4 tasks and matched it in the remaining 2, compared with 0-1 improved tasks for each precomputed MLS-Bench agent baseline and 0 for directly applying Biomni. Third, we compared the difference in developed methods’ performance on development and evaluation data. Results are reported in Supp. Fig. 4. We found no significant difference between datasets for 7 tasks (all *P* ≥0.08), while bulk deconvolution and RNA-ATAC integration each had only 2 datasets per split and were unable to assess cross-split significance. Fourth, we analyzed the search trajectory for TusoAI, AutoResearch, AutoScientists, and OpenEvolve on two representative tasks, spatial transcript prediction and spatially variable gene detection. Results are reported in Supp. Fig. 5. We observe that TusoAI performed a significantly greater amount of iterations within the $10 budget and continued to find performance improvements throughout, while other methods plateaued early or struggled to perform any iterations.

In summary, these results show that TusoAI can develop efficient, domain-specific algorithms across diverse problems in single-cell and spatial genomics.

### Improving interaction language models for peptide-MHC binding prediction

*In silico* prediction of peptide-major histocompatibility complex (MHC) interactions can provide critical insights into adaptive immunity, but remains challenging due to the large number of possible peptide-MHC combinations and limited generalizability across different MHC classes and alleles^32,57^. Here, we focused on SWING^32^, a state-of-the-art method that converts interacting protein and peptide sequences into a biochemical interaction language, generates interaction embeddings using Doc2Vec^58^, and trains an XGBoost classifier^59^ for prediction. We retained the SWING interaction embeddings and applied TusoAI to optimize its predictive model, as the original paper primarily focused on developing the interaction vocabulary, leaving opportunities to improve predictive accuracy through further optimization of the supervised model^32^. We provided TusoAI with a $10 budget, the SWING codebase, and a fixed 90% train/10% test development partition for the DRB1*01:02 allele in the unseen-target and cross-class settings (Fig. 3a; Methods). Method development used only this allele. We then applied the resulting method without further algorithmic changes to all other alleles across 3 evaluation settings: unseen-target, cross-class, and cross-species prediction, spanning 7 individual transfer-tasks total. The cross-species tasks were not used for development and improvements here must come from generalization of TusoAI’s developed algorithms to entirely new tasks. Task definitions and evaluation populations are provided in Supp. Table 4.

**Fig. 3.**
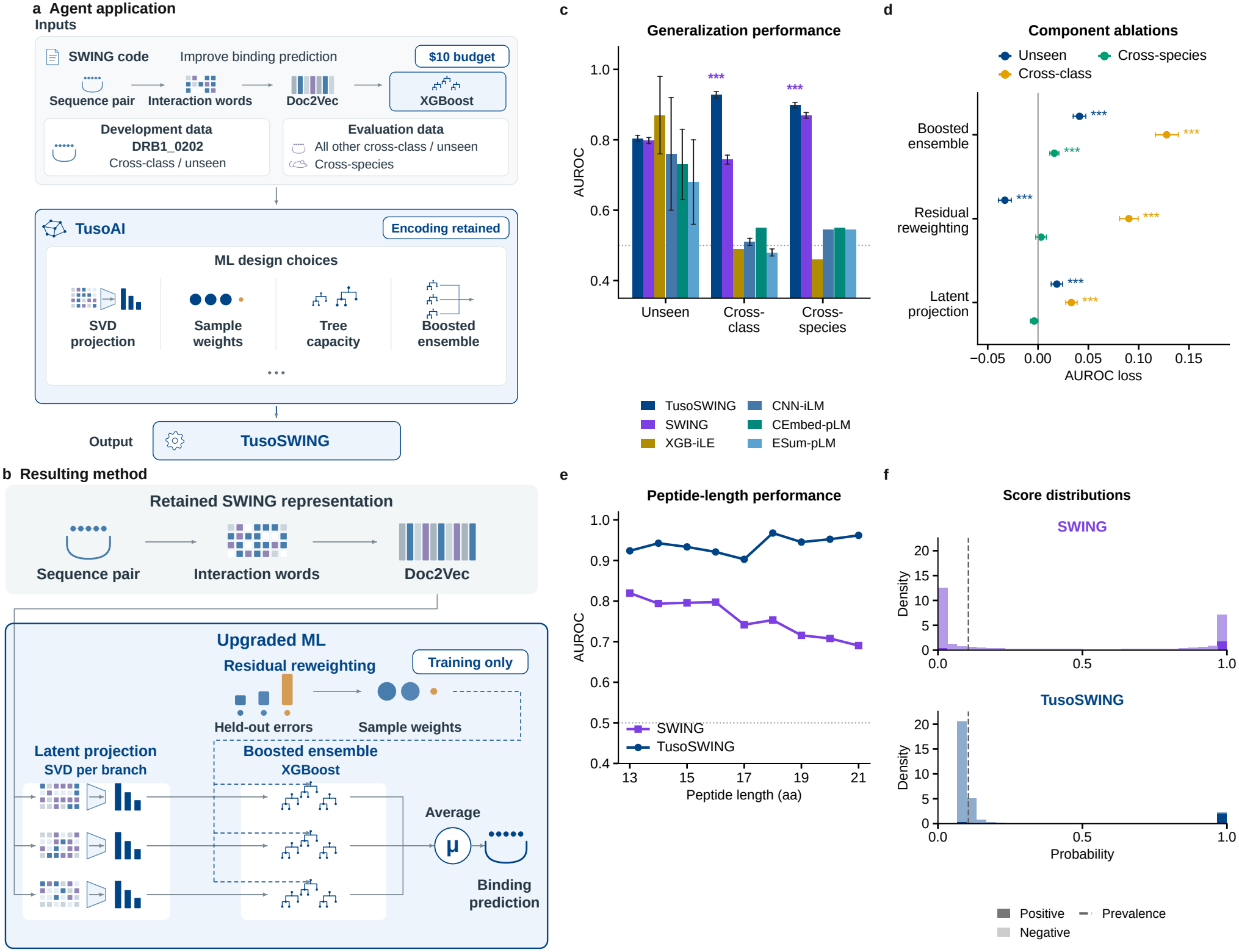
Peptide-MHC binding prediction using TusoSWING. **(a)** Schematic of method development using TusoAI with a $10 budget and a fixed 10% development partition for the DRB1*01:02 allele, followed by evaluation in unseen-target, cross-class, and cross-species prediction. **(b)** Overview of TusoSWING. SWING’s interaction language and Doc2Vec embeddings are combined with latent projection, residual-based training weights, and a calibrated ensemble of boosted classifiers. **(c)** Area under the receiver operating characteristic curve (AUROC) for the three prediction settings. Values are equally weighted means across the individual transfer tasks within each setting; the development allele is excluded. Published-model results are shown as references. **(d)** Loss of AUROC after replacing the boosted classifiers with logistic regression or removing residual reweighting or latent projection. Positive values indicate lower performance after ablation. **(e)** Cross-class AUROC stratified by peptide length, measured in amino acids. **(f)** Distributions of predicted binding probabilities for binding and non-binding interactions in the cross-class evaluation. Error bars for SWING and TusoSWING denote 95% confidence intervals from 10,000 paired peptide-cluster bootstrap samples. Stars indicate significant paired differences (two-sided normal tests using bootstrap standard errors; *, *P* < 0.05; **, *P* < 0.01; ***, *P* < 0.001). Numerical results are reported in Supp. Table 4. Results for the 7 individual transfer tasks are reported in Supp. Fig. 6a. Additional evaluation, runtime, peptide-length, and prediction-score analyses are reported in Supp. Figs. 7–10, and development histories are reported in Supp. Fig. 11. Recovered peptide examples are reported in Supp. Table 5. The method is described in Supp. Note 12.

TusoAI developed a new interaction prediction framework, TusoSWING, with three principal changes to SWING’s supervised predictor (Fig. 3b; Supp. Note 12). First, a truncated singular-value decomposition projects interaction embeddings into a compact latent space, followed by scaling coordinates according to their between-class relative to within-class variation. This concentrates prediction on informative interaction patterns. Second, auxiliary cross-fitted classifiers estimate the probability of each training interaction’s observed label; a robust weighting rule downweights the highest-loss tail to limit its influence on the final fit. Third, TusoSWING fits an ensemble of regularized XGBoost classifiers with lower learning rates, controlled tree depth, and row and feature subsampling, calibrates each branch on an internal held-out subset, and averages their binding probabilities. The interaction language and Doc2Vec representation are unchanged.

Results of TusoSWING across the three evaluation settings are reported in Fig. 3c, Supp. Fig. 6, and Supp. Table 4. We draw two main conclusions. First, TusoSWING significantly improved upon SWING in 2 of the 3 evaluation settings, with the largest gain in cross-class prediction: AUROC increased from 0.744 to 0.928 (*P* < 0.001). Mean AUROC in the unseen-target setting remained similar (0.804 for TusoSWING compared with 0.798 for SWING), although significant improvements were observed for individual transfer tasks (Supp. Fig. 6a). We conclude there remained substantial room for improvement on top of SWING’s interaction representation achievable through engineering a more powerful machine learning model. Second, TusoSWING improved performance in the new cross-species setting that was not seen during development, increasing mean AUROC from 0.870 to 0.898 (*P* < 0.001). The gains in this setting demonstrate TusoAI’s ability to build models that generalize to entirely new settings.

We ablate the three key components of TusoSWING’s model to identify what contributed the most improvements (Fig. 3d; Supp. Table 4). First, replacing the boosted classifiers with logistic regression reduced AUROC across all three transfer settings, with the largest loss in cross-class prediction, supporting the contribution of nonlinear interactions among latent features. Second, removing residual reweighting reduced cross-class AUROC by 0.09, indicating that limiting the influence of high-loss source interactions improves transfer across MHC classes. Third, removing latent projection reduced cross-class AUROC by 0.03 and increased cross-class fitting time by 1,345.1% (Supp. Fig. 8), showing that the compact representation contributes to both predictive accuracy and computational efficiency.

We performed two analyses of peptide length and prediction scores to characterize TusoSWING’s gains in cross-class performance. Results are reported in Fig. 3e,f and Supp. Tables 4 and 5. We draw two main conclusions. First, TusoSWING’s cross-class advantage extends across longer peptides. The Class I data used for training contain peptides of 8-10 amino acids, whereas the cross-class evaluation contains peptides of 13-21 amino acids, creating a challenging shift in both length and MHC class. TusoSWING maintained AUROC above 0.90 throughout the longer-peptide range, whereas SWING’s AUROC declined from 0.82 at length 13 towards 0.69 at length 21; Pearson correlations between peptide length and AUROC are *r* = −0.9634 (*P* = 0.0000298) for SWING and *r* = 0.5529 (*P* = 0.1226) for TusoSWING (Supp. Table 4). Second, TusoSWING assigned high binding probabilities to biologically informative peptides that SWING assigned very low probabilities. For instance, for two 18-amino-acid CD74/CLIP-derived peptides, predicted probabilities increased from 0.0000219 and 0.0149 to > 0.9999 and 0.99987, respectively (Supp. Table 5). CD74 encodes the invariant chain, whose CLIP fragment occupies the MHC-II binding groove before HLA-DM-mediated peptide exchange^60^. Both recovered peptides contain the CLIP2 core, whose binding has structural support in HLA-DQ2.5^60^, and both exact peptides have been naturally eluted from HLA-DQ7.5^61^. TusoSWING also recovered an ERAP1-derived 19-amino-acid peptide, increasing its score from 0.000354 to > 0.9999. ERAP1 trims peptide precursors during MHC-I antigen processing^62^. These results show that TusoAI developed an improved predictor for SWING that was able to recover previously missed biology.

We performed 2 secondary analyses to support our conclusions. First, we examined the individual transfer tasks and the original SWING evaluation groups. Results are reported in Supp. Figs. 6a and 7. TusoSWING significantly improved upon SWING in 5 of the 7 individual evaluation tasks (*P* < 0.05). Individual unseen-target improvements were observed for HLA-A02:02 (0.73 to 0.79) and DRB1*04:04 (0.93 to 0.95; both *P* < 0.05). Cross-species improvements were consistent for both H-2-IEk (0.834 to 0.867) and H-2-IAg7 (0.905 to 0.929). Second, we compared TusoAI with AutoResearch using Claude 5 Sonnet and the same $10 development budget. Evaluation results are reported in Supp. Fig. 6. AutoResearch achieved AUROCs of 0.791, 0.795, and 0.865 in unseen-target, cross-class, and cross-species prediction, respectively, compared with 0.804, 0.928, and 0.898 for TusoSWING. TusoAI’s superior performance is consistent with the two agents’ development trajectories (Supp. Fig. 11); TusoAI tested many genuinely new modeling tricks whereas AutoResearch focused largely on tuning SWING’s default XGBoost parameters.

Together, these results show that TusoAI developed a substantially improved machine learning predictor for peptide-MHC interactions that generalized across alleles, peptide lengths, and prediction settings.

### Linking regulatory variants to target genes by integrating large-scale functional regulatory data

Linking non-coding regulatory elements to their target genes can provide critical insights into the disease mechanisms underlying genetic associations identified by genome-wide association studies (GWAS), but remains an open challenge^1,63^. Previous studies have integrated diverse functional regulatory datasets, such as expression quantitative trait loci (eQTL), single-cell multiome enhancer-gene links, and Hi-C chromatin conformation data, but effective integration remains challenging because of the complexity of *cis*-regulatory mechanisms and differences across data modalities^30,31,64,65^. pgBoost uses gradient boosting trained on fine-mapped eQTL links to combine genomic distance and functional regulatory evidence into a probabilistic score for each candidate variant-gene pair^30^. Here, we applied TusoAI to improve enhancer-gene linking at single-variant resolution, following the formulation used by pgBoost (Fig. 4a). We focused on the data used by two leading methods pgBoost^30^ and ENCODE-rE2G^31^, which both achieve strong performance using complementary genomics data. We supplied the pgBoost model and its predictors together with 36 raw auxiliary datasets used by ENCODE-rE2G; we chose this setup as ENCODE-rE2G’s raw data is diverse and allows for TusoAI to experiment with novel features. We used TusoAI because the modeling components and auxiliary data to explore were already defined, and allocated a $100 budget (to account for the larger search space over both data and code). Method development optimized the original pgBoost in conjunction with overall enrichment on eQTL and CRISPR benchmarks on even chromosomes using leave-one-chromosome-out prediction. The main evaluation used odd-chromosome eQTL and CRISPR data and an independent GWAS benchmark on all chromosomes, each stratified across genomic distances, with models fitted across the full leave-one-chromosome-out scheme. Each candidate framework was fitted again from scratch; method development did not carry fitted model parameters between iterations or into the final evaluation. Performance was measured by recall-weighted area under the enrichment-recall curve (AUERC; Methods). AUERC summarizes enrichment of benchmark-supported links relative to random selection across recall levels, weighting high-confidence predictions more strongly^30^.

**Fig. 4.**
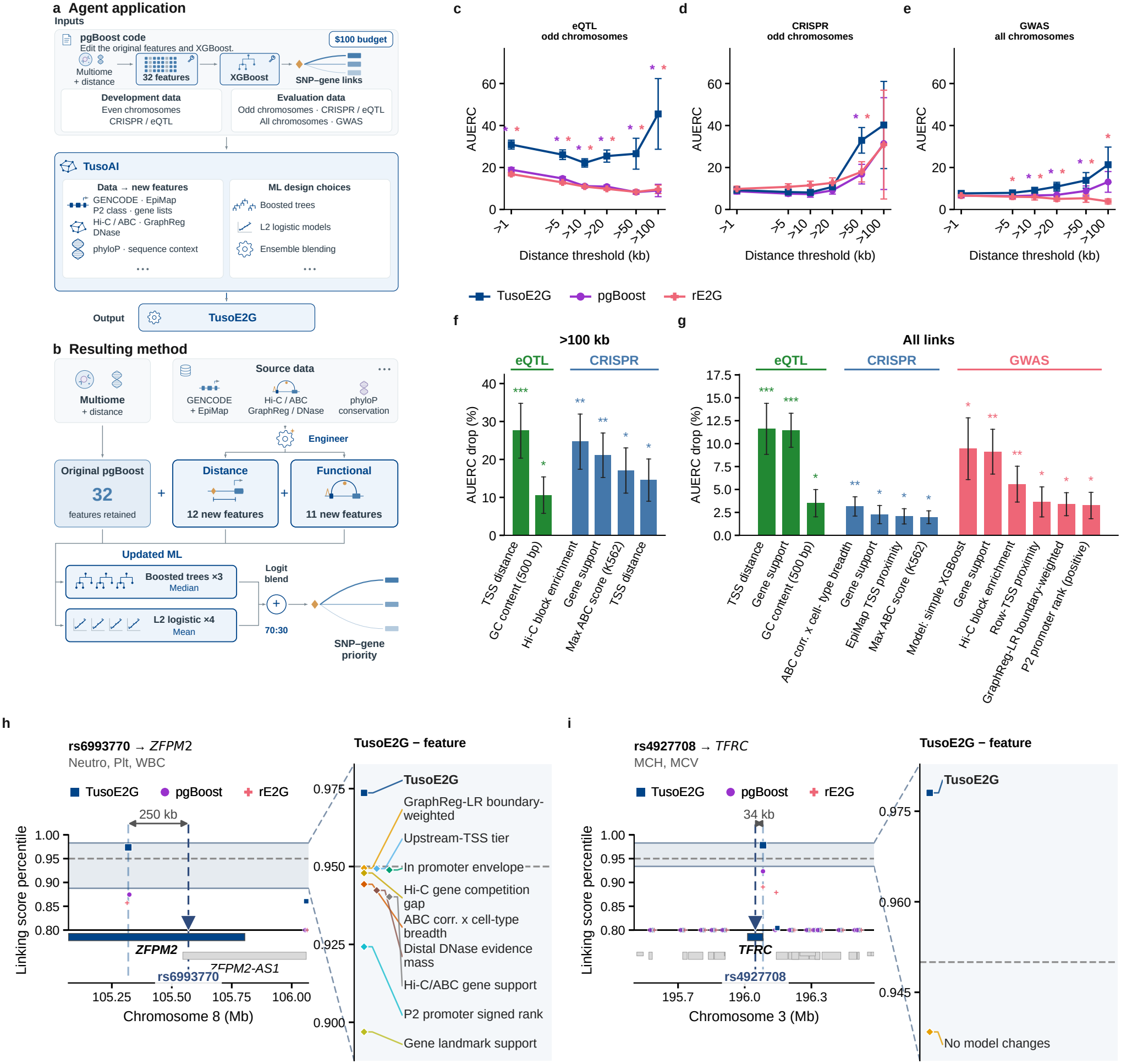
Enhancer-gene linking at single-variant resolution using TusoE2G. **(a)** Schematic of method development using TusoAI with pgBoost, complementary ENCODE-rE2G datasets, and a $100 budget. **(b)** Overview of TusoE2G. The final method combines 55 features with an ensemble of boosted-tree and logistic-regression models. Feature definitions are reported in Supp. Table 6, and the method is described in Supp. Note 13. **(c-e)** Recall-weighted area under the enrichment-recall curve (AUERC) for eQTL, CRISPR, and GWAS benchmarks, respectively, at the indicated minimum SNP-to-transcription-start-site distances. eQTL and CRISPR results use odd-numbered chromosomes, and GWAS results use all chromosomes. Predictions are generated by leave-one-chromosome-out fitting. Error bars denote one standard error estimated by gene-cluster bootstrap resampling. Comparator-colored stars indicate significant improvements over the corresponding method (paired one-sided normal-approximation tests; *P* < 0.05). **(f**,**g)** Percentage loss of AUERC after selected feature or model removals for links beyond 100 kb and all eligible links, respectively, evaluated across all chromosomes. Positive values indicate lower performance after ablation. Error bars denote jackknife standard errors. Only statistically significant ablations are shown. Stars indicate significant differences from the complete model (two-sided tests; *, *P* < 0.05; **, *P* < 0.01; ***, *P* < 0.001). **(h**,**i)** Locus examples for rs6993770-*ZFPM2* and rs4927708-*TFRC*, respectively. Method-specific score percentiles, gene annotations, and selected component ablations show the prioritization of candidate target genes. Dashed lines denote the top 5% threshold, defined separately for each method across all eligible SNP-gene pairs at distances greater than 1 kb. Numerical results are reported in Supp. Table 7. Additional loci and benchmark analyses are reported in Supp. Figs. 12–20, and development histories are reported in Supp. Fig. 21.

TusoAI autonomously developed a new enhancer-gene linking method, TusoE2G, by exploring 3,173 model variants and 7,722 feature variants (Fig. 4b; Supplementary Note 13; Supp. Fig. 21). The final method combines the 32 original pgBoost features with 23 new features engineered from the 36 raw data sources, comprising 12 distance-derived and 11 functional genomic features (Supp. Table 6). These include alternative transcription start sites (TSSs), promoter and gene context, chromatin contact, enhancer activity, conservation, and sequence composition. The inclusion of 11 further variants of genomic distance in addition to pgBoost’s 2 is in sharp contrast to pgBoost and ENCODE-rE2G which use comparatively fewer measures. TusoE2G improves upon pgBoost’s machine learning model by combining the median prediction of three boosted-tree models^59^ and the mean prediction of four L2-regularized logistic-regression models in a 70:30 logit-space blend. This allows flexible interactions between features while retaining a complementary regularized estimate of their joint contribution.

Results across the 3 benchmarks are reported in Fig. 4c-e, Supp. Fig. 17, and Supp. Table 7. We come to 2 main conclusions. First, TusoE2G improved general linking accuracy for links > 1 kb from the TSS: AUERC for TusoE2G versus pgBoost and ENCODE-rE2G, respectively, was 30.9 vs. 18.9, 16.9 for eQTL (both *P* < 0.05); 9.2 vs. 8.7, 9.8 for CRISPR (*P* = 0.146412, 0.810426); and 7.7 vs. 6.6, 6.6 for GWAS (*P* = 0.053915, 0.085573). We note that ENCODE-rE2G is trained on CRISPR data, whereas pgBoost and TusoE2G are trained on eQTL data. Second, improvements were particularly large for long-range links: at > 50 kb, AUERC for TusoE2G versus pgBoost and ENCODE-rE2G, respectively, was 26.6 vs. 8.3, 8.4 for eQTL (*P* = 0.00548, 0.00592); 32.9 vs. 16.8, 17.9 for CRISPR (*P* = 0.00154, 0.00456); and 13.9 vs. 8.9, 5.4 for GWAS (*P* = 0.0487, 0.0138). At > 100 kb, the corresponding AUERC values were 45.5 vs. 9.0, 9.6 for eQTL (*P* = 0.0146, 0.0140); 40.2 vs. 31.4, 30.9 for CRISPR (*P* = 0.345, 0.367); and 21.3 vs. 13.1, 3.8 for GWAS (*P* = 0.0939, 0.0208). These results suggest that TusoAI developed a new enhancer-gene linking model that broadly outperforms across benchmarks, particularly at identifying long distance links.

We performed comprehensive ablations to identify which features were key contributors to improved performance at both all links and long-distance links. Results are reported in Fig. 4f,g and Supp. Table 7. We draw three main conclusions. First, more detailed genomic-distance and sequence features improved distal eQTL linking: AUERC decreased upon removal of minimum transcript-TSS distance (27.6%) or local GC content (10.6%). Second, complementary regulatory annotations supported CRISPR-validated links: distal AUERC decreased upon removal of Hi-C block enrichment (24.7%), gene-landmark support (21.1%), or maximum K562 activity-by-contact score (17.1%). These features capture chromatin contacts, enhancer activity, and genomic context beyond distance to one reference TSS. Third, both the prediction architecture and the engineered features contributed to GWAS linking: across all links, AUERC decreased after restoring the original pgBoost model (9.4%) or removing gene-landmark support (9.1%). The complete predictor correlation matrix shows how the 55 features overlap while supplying distinct information (Supp. Fig. 13).

We performed analyses of fine-mapped SNPs to examine how TusoE2G can reveal new disease-relevant biology missed by previous methods. We considered fine-mapped variants from GWAS of 94 UK Biobank diseases and complex traits, retaining variants with posterior inclusion probability (PIP) > 0.5 for at least one trait^30,66^. SNPs are linked to genes following pgBoost’s convention of top 5% links, defined separately for each method across all eligible candidate SNP-gene pairs at distances > 1 kb. Results are reported in Fig. 4h,i, Supp. Fig. 12, and Supp. Table 7. TusoE2G linked 646 fine-mapped SNPs to genes, compared with 548 for pgBoost and 553 for ENCODE-rE2G (Methods; Supp. Table 7). We highlight two representative examples among the additional links, both of which were scored by pgBoost and ENCODE-rE2G but fell below each method’s top 5% linking threshold. First, TusoE2G prioritized a rs6993770-*ZFPM2* link (Fig. 4h). rs6993770, fine-mapped to neutrophil count (PIP = 0.68), platelet count (PIP = 1.00), and white blood cell count (PIP = 0.52), lies in an intronic enhancer 250,382 bp away from *ZFPM2*’s TSS. An independent study previously fine-mapped this variant for platelet granularity with posterior probability 0.95 and connected the enhancer to megakaryocyte development, with *ZFPM2* knockout markedly reducing megakaryocyte formation^67^. TusoE2G’s prioritization depended on several complementary annotations, including GraphReg-derived regulatory evidence^68^, Hi-C support, activity-by-contact context, and gene-landmark support. Second, TusoE2G prioritized the rs4927708-*TFRC* link (Fig. 4i). rs4927708, fine-mapped to mean corpuscular hemoglobin (PIP = 1.00) and mean corpuscular volume (PIP = 1.00), lies 34,387 bp away from *TFRC*’s TSS. TFRC is required for erythrocyte development and iron uptake^69^. TusoE2G’s prioritization depended on its new ensemble model, as replacing it with the original pgBoost model removed the link. Additional examples involving *BCL11A*-(height, mean corpuscular volume), *BCL2L11*-(mean corpuscular hemoglobin), *DAB2*-(albumin-to-globulin ratio), and *RUNX3*-(type 4 male-pattern baldness) are reported in Supp. Fig. 12.

We performed seven secondary analyses to support our conclusions. First, we tested whether adding ENCODE-rE2G’s prebuilt features directly to pgBoost could reproduce TusoE2G’s improvements. Results are reported in Supp. Fig. 14.

TusoE2G significantly outperformed this baseline in 15 of the 18 benchmark-distance comparisons; for example, eQTL AUERC beyond 100 kb was 42.47 versus 13.59 (*P* = 0.00202), and GWAS AUERC beyond 50 kb was 13.88 versus 8.43 (*P* = 0.0415). These results support the value of constructing targeted features from the underlying data. Second, we tested the contribution of the additional features by retaining TusoE2G’s final ensemble model but restricting its inputs to the 32 original pgBoost features. Results are reported in Supp. Fig. 16. Removing the additional features significantly reduced AUERC in 15 of the 18 comparisons; beyond 100 kb, full-model versus original-predictor-only AUERC was 42.47 vs. 9.81 for eQTL (*P* = 0.000619), 23.32 vs. 8.18 for CRISPR (*P* = 0.00775), and 21.32 vs. 12.46 for GWAS (*P* = 0.0712). Thus, the additional features contributed improvements beyond those obtained by changing the prediction model alone. Third, we compared TusoE2G with AutoResearch under the same $100 budget, adapting AutoResearch to consider auxiliary data by listing every available file in its agent skill. Evaluation results are reported in Supp. Fig. 15, and development trajectories are shown in Supp. Fig. 21. TusoE2G achieved significant gains in 11 of the 18 comparisons, consistent with a benefit from TusoAI’s targeted search over data and models. Beyond 100 kb, AUERC for TusoE2G versus AutoResearch was 42.47 vs. 34.54 for eQTL (*P* = 0.173), 23.32 vs. 14.01 for CRISPR (*P* = 0.0128), and 21.32 vs. 21.59 for GWAS (*P* = 0.533). TusoAI considered auxiliary datasets substantially more often than AutoResearch (70.9% vs. 31% of iterations testing new features, resp.), tested features from more datasets (33 versus 20 datasets, resp.), and achieved significantly more iterations for the same price (10,895 versus 223 iterations, resp.). Fourth, we compared TusoE2G with two additional methods: distance-based linking and scE2G, which is trained on CRISPR data^65^. Results are reported in Supp. Fig. 17. TusoE2G retained higher AUERC than distance-based linking in 18/18 comparisons and scE2G in 17/18; beyond 100 kb, all-chromosome AUERC for TusoE2G versus distance-based linking and scE2G, respectively, was 42.47 vs. 3.72, 11.56 for eQTL; 23.32 vs. 2.58, 15.85 for CRISPR; and 21.32 vs. 3.80, 5.29 for GWAS. Fifth, we evaluated performance using average enrichment over a recall range shared by all methods as an alternative to AUERC. Results are reported in Supp. Fig. 18. TusoE2G significantly outperformed pgBoost in 17/18 comparisons and ENCODE-rE2G in 12/18 comparisons (*P* < 0.05), indicating that improvements were also evident under this alternative evaluation metric. Sixth, we compared TusoE2G’s AUERC between even (development) and odd (evaluation) chromosomes to assess generalization. Results are reported in Supp. Fig. 19. We observed no significant difference in 17 of the 18 comparisons; the exception was CRISPR beyond 50 kb, where AUERC was higher on odd than even chromosomes (32.94 vs. 11.66; *P* = 0.00158). Seventh, we compared TusoE2G with pgBoost and ENCODE-rE2G separately within each chromosome partition. Results are reported in Supp. Fig. 20. TusoE2G significantly outperformed pgBoost in 13/18 and 7/18 comparisons on even and odd chromosomes, respectively, and ENCODE-rE2G in 8/18 and 9/18 comparisons (*P* < 0.05). eQTL gains were significant against both methods at all 6 distance cutoffs in both partitions, supporting the extension of the improvements beyond the chromosomes used during method development.

In summary, TusoAI was able to efficiently parse vast genomics data to develop a new enhancer-gene linking model that reveals disease-relevant biology missed by previous methods.

### Advancing *in silico* regulatory variant-effect prediction

We next sought to improve *in silico* regulatory variant-effect prediction (VEP), a promising approach for systematically deciphering the genetic regulatory code, although existing methods have yet to achieve satisfactory predictive accuracy^29,70–72^. We focused on AlphaGenome^29^ and applied Biomni-Tuso to integrate its published prediction scores with complementary genomic data through supervised learning (Fig. 5a), a promising direction highlighted in the original study^29^. We considered 19 VEP tasks spanning clinical variant classification, splicing, polyadenylation, gene expression, chromatin accessibility, and transcription-factor binding; we excluded enhancer-gene linking which was analyzed in the preceding subsection (Supp. Table 8). We ran Biomni-Tuso for 500 iterations, using odd-chromosome data for method development and even-numbered chromosomes for evaluation. We chose Biomni-Tuso because this extensively studied problem offers many potential data sources and requires open-ended reasoning across multiple tasks and metrics, including the possibility of different models and data for different tasks. We follow AlphaGenome’s chromosome-separated supervised evaluation setup (Methods).

**Fig. 5.**
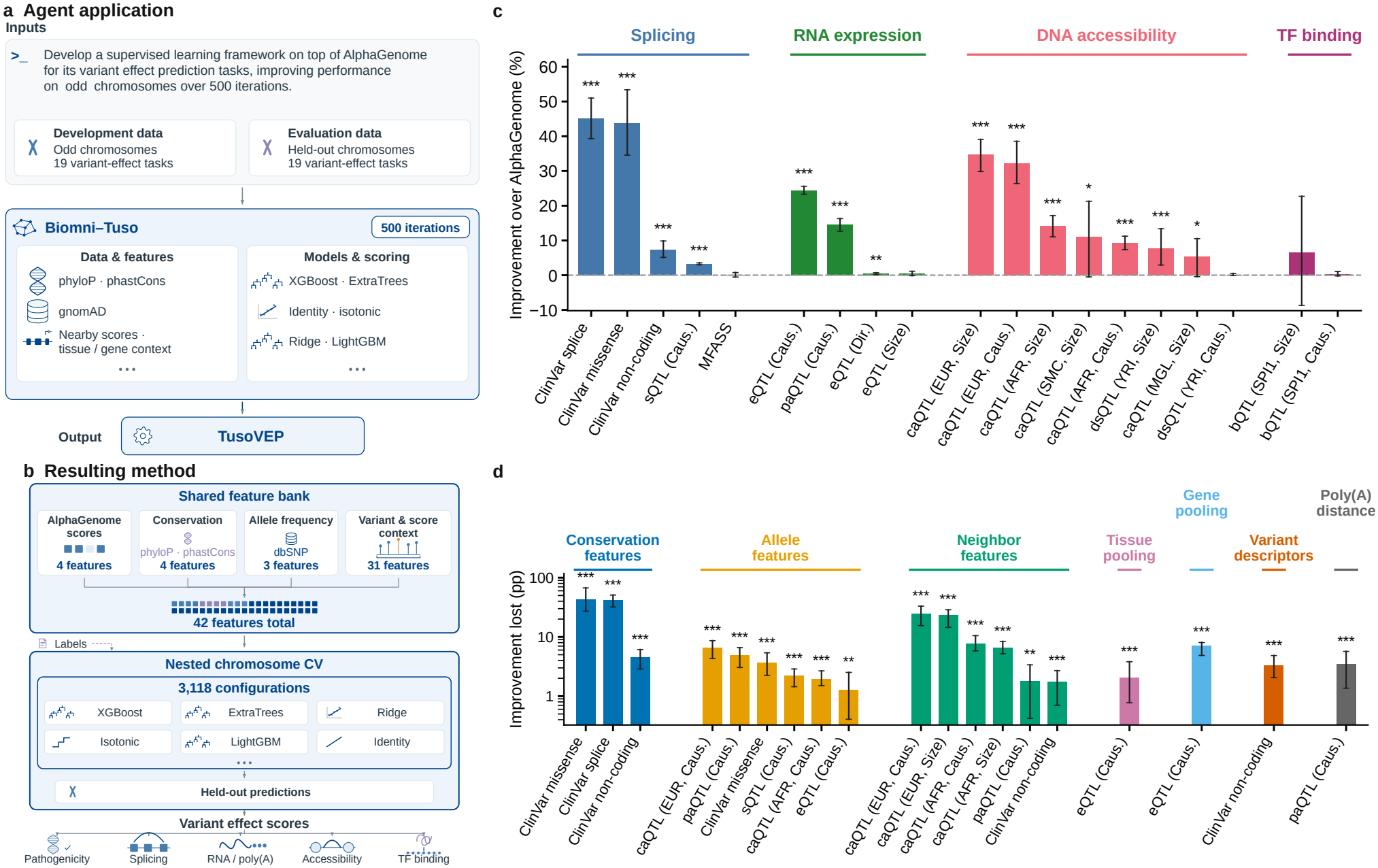
Regulatory variant effect prediction using TusoVEP. **(a)** Schematic of method development using Biomni-Tuso with published AlphaGenome variant scores and a 500-iteration budget. Odd-numbered chromosomes are used for method development, and even-numbered chromosomes are used for the main evaluation. **(b)** Overview of TusoVEP. Genomic annotations and prediction-score context are combined using task-specific models and feature configurations selected by nested chromosome-grouped cross-validation. Feature definitions and the model-selection procedure are described in Supp. Table 9 and Supp. Note 14. **(c)** Relative improvement over AlphaGenome across 19 benchmarks on even-numbered chromosomes. Values are percentage changes in the task-specific metric relative to AlphaGenome. Error bars denote 95% confidence intervals from 1,000 paired bootstrap samples of variants. Stars indicate significant improvements over AlphaGenome (one-sided paired bootstrap comparisons; *, *P* < 0.05; **, *P* < 0.01; ***, *P* < 0.001). **(d)** Loss of relative improvement after removing the indicated feature blocks, evaluated across all chromosomes. Losses are measured in percentage points, and the vertical axis is logarithmic. Only statistically significant ablations are shown. Stars indicate significant losses after Benjamini-Hochberg adjustment (*, *q* < 0.05; **, *q* < 0.01; ***, *q* < 0.001). Numerical results and task-specific metric definitions are reported in Supp. Table 8. Results across chromosome partitions, all-chromosome raw and relative scores, and comparisons with Biomni and models using only the AlphaGenome score are reported in Supp. Figs. 22–S26. Development histories and the data and model choices explored are reported in Supp. Fig. 27.

The resulting TusoVEP framework is summarized in Fig. 5b and Supplementary Note 14. It uses 42 input features, combining the original AlphaGenome prediction and its modality-specific components, phyloP and phastCons conservation scores^73,74^, population-frequency annotations, variant descriptors, and summaries of prediction scores across neighboring variants, genes, and tissues (Supp. Table 9). For tasks measured by ranking, residual tree models learn corrections to AlphaGenome’s scalar score using task-specific feature sets, including variant descriptors and gene- or tissue-level pooling, with their contribution selected by inner cross-validation. For tasks measured by Pearson correlation, a complementary feature route emphasizes score magnitude, conservation, allele frequency, and local neighborhoods at multiple distances; inner cross-validation selects among the original score, isotonic calibration, ridge regression, LightGBM^75^, and blends of these predictors. The Pearson route searches more than 3,000 parameter-and-mixing configurations, allowing tasks with different biological outputs and metrics to select different prediction rules. This selection is repeated independently within each outer chromosome fold, with five inner chromosome groups used to choose the model and its weights before refitting for the outer chromosomes. By separating model selection from outer-fold prediction, the framework provides a systematic way to choose among many candidate models across these diverse tasks without using the outer-fold outcomes to choose a recipe.

We evaluated TusoVEP against AlphaGenome across the variant-effect prediction benchmarks. Results are reported in Fig. 5c and Supp. Table 8, with corresponding all-chromosome improvements and raw metrics in Supp. Figs. 23 and 24. We draw four main conclusions. First, TusoVEP broadly improved upon AlphaGenome, with significant gains in 14 of 19 tasks (*P* < 0.05) and an average relative improvement of 18.10% in these 14, without significantly affecting performance on the other 5. These results show that supervised integration of complementary annotations can extend AlphaGenome’s predictive capabilities across diverse tasks. Second, TusoVEP improved splicing-related prediction: AUPRC gains were 45.06% for ClinVar splice-site-region classification and 3.29% for sQTL causality (both *P* < 0.001), supporting more accurate interpretation of splicing effects in both clinical and molecular benchmarks. Third, TusoVEP improved RNA-expression regulation: gains were 24.46% in eQTL-causality AUROC and 14.56% in polyadenylation-QTL AUPRC (both *P* < 0.001), supporting more accurate prioritization of variants affecting gene expression and RNA processing. Fourth, TusoVEP improved DNA-accessibility prediction across populations and cell types, including gains of 34.81% in European caQTL effect-size correlation and 32.23% in causality AUPRC (both *P* < 0.001).

We performed feature-block ablations to identify which inputs contributed to each task’s performance gains. Results are reported in Fig. 5d and Supp. Table 8. We draw five main conclusions. First, removing conservation information produced the largest losses on the ClinVar missense and splice-site benchmarks (43.19 and 41.14 percentage points, respectively; both adjusted *P* < 0.001), consistent with evolutionary constraint providing information beyond AlphaGenome, which is trained on human and mouse data only. Second, population-frequency annotations contributed across clinical, splicing, accessibility, and polyadenylation tasks: removing them significantly reduced performance on 8 tasks, including losses of 6.54 percentage points for European caQTL causality and 4.88 for paQTL causality (both adjusted *P* < 0.001), providing information absent from the original AlphaGenome inputs. Third, neighborhood features contributed strongly to accessibility prediction, with losses of 24.45 and 23.48 percentage points for European caQTL causality and effect size, respectively (both adjusted *P* < 0.001); they also contributed to African caQTL, polyadenylation, and noncoding clinical prediction, potentially by capturing local patterns not represented by a single variant score. Fourth, tissue-level and gene-level pooling improved eQTL causality: their removal reduced relative improvement by 2.04 and 7.00 percentage points, respectively (both adjusted *P* < 0.001), supporting the value of combining expression-regulatory signals across genes and tissues. Fifth, more specific features supplied complementary information: losses were 3.33 percentage points for noncoding clinical prediction without allele-length and variant-type descriptors and 3.43 for paQTL causality without distance to the polyadenylation site (both adjusted *P* < 0.001).

We performed three secondary analyses to support our conclusions. First, we compared TusoVEP’s improvements on odd-chromosome development data and even-chromosome evaluation data to assess generalization. Results are reported in Supp. Fig. 22. We observed highly concordant patterns of improvement across the two chromosome partitions (Pearson *r* = 0.975 across 19 tasks), supporting the extension of the improvements beyond the chromosomes used during method development. Second, we compared TusoVEP with Biomni run for 500 iterations in the same benchmark setting. Evaluation results are reported in Supp. Fig. 25, and development histories and summaries of the data and model choices are shown in Supp. Fig. 27. TusoVEP achieved higher point estimates on 11 of the 18 tasks and not significantly different performance in the other 7. Biomni returned a simple machine learning model without additional features, never testing auxiliary information beyond AlphaGenome itself, compared to TusoVEP which experimented with neighborhood, tissue/gene context, conservation, allele frequency, variant descriptors, splicing, and polyadenylation-based features. Third, we compared TusoVEP with five simpler supervised machine learning models (linear/logistic regression, isotonic regression, decision trees, kNN, and gradient boosting) that used only AlphaGenome’s predicted score. Results are reported in Supp. Fig. 26. TusoVEP achieved higher point estimates than the best single-feature baseline in 15 of 19 settings, supporting the value of incorporating additional genomic annotations and context features.

In summary, Biomni-Tuso created a powerful new supervised framework for variant effect prediction by leveraging new information not incorporated into existing genomic language models.

### Advancing missense variant-effect prediction

We next sought to improve missense variant-effect prediction, which is central to interpreting clinical variants and identifying amino-acid substitutions that alter protein function^34,50^. We applied Biomni-Tuso with the specific instruction to make a zero-shot method for missense variant effect prediction without simply ensembling existing methods, motivated by the risk of overfitting when benchmark variants or related proteins inform both model fitting and evaluation^34,76^. We considered two complementary tasks: pathogenicity classification of 20,727 clinical variants from ClinVar^33^, and fitness prediction measured with deep mutational scanning (DMS) in 2,465,767 observations across 217 ProteinGym assays^34^. We ran Biomni-Tuso for 500 iterations using ClinVar development data (2,575 variants from 312 genes) and 43 DMS assays, and report results using the remaining data for evaluation (Fig. 6a; Supp. Table 10; Methods). We used Biomni-Tuso instead of TusoAI because this extensively studied task involves resource-intensive protein models^50,51^ and multiple clinical and functional metrics to reason over. Published comparators were selected from ProteinGym’s zero-shot DMS and unsupervised clinical predictor collections^34^, supplemented by AlphaMissense’s released clinical predictions^50^; we restrict the method comparisons to zero-shot predictors. Over 500 iterations, Biomni-Tuso autonomously developed TusoMissense, a shared zero-shot scoring framework for clinical pathogenicity and protein fitness prediction (Fig. 6b; Supplementary Note 15). The final method combines 12 clinical features and 10 DMS features, with ESM2-15B^57^, ESM1v^77^, ProSST^78^ and protein-contact information shared between applications (Supp. Table 11). The clinical prediction track adds protein-model scores, nucleotide conservation and transcript context, and the fitness track adds structure-conditioned scores, alignment conservation, solvent accessibility and amino-acid propensities. For each gene or assay, TusoMissense scores a variant by summing its prepared feature values with weights determined by agreement with the leading feature-correlation component, shrinking these local weights toward a global consensus that discounts redundant features, and dividing by mutation count. For DMS, the feature relationships are estimated preferentially from single substitutions. This functionally informed method is in contrast to leading methods AlphaMissense and VenusREM, which develop sequence- and structure-based predictors^50,51^, TusoMissense integrates diverse protein-model outputs together with functional information to generate pathogenicity and fitness scores.

**Fig. 6.**
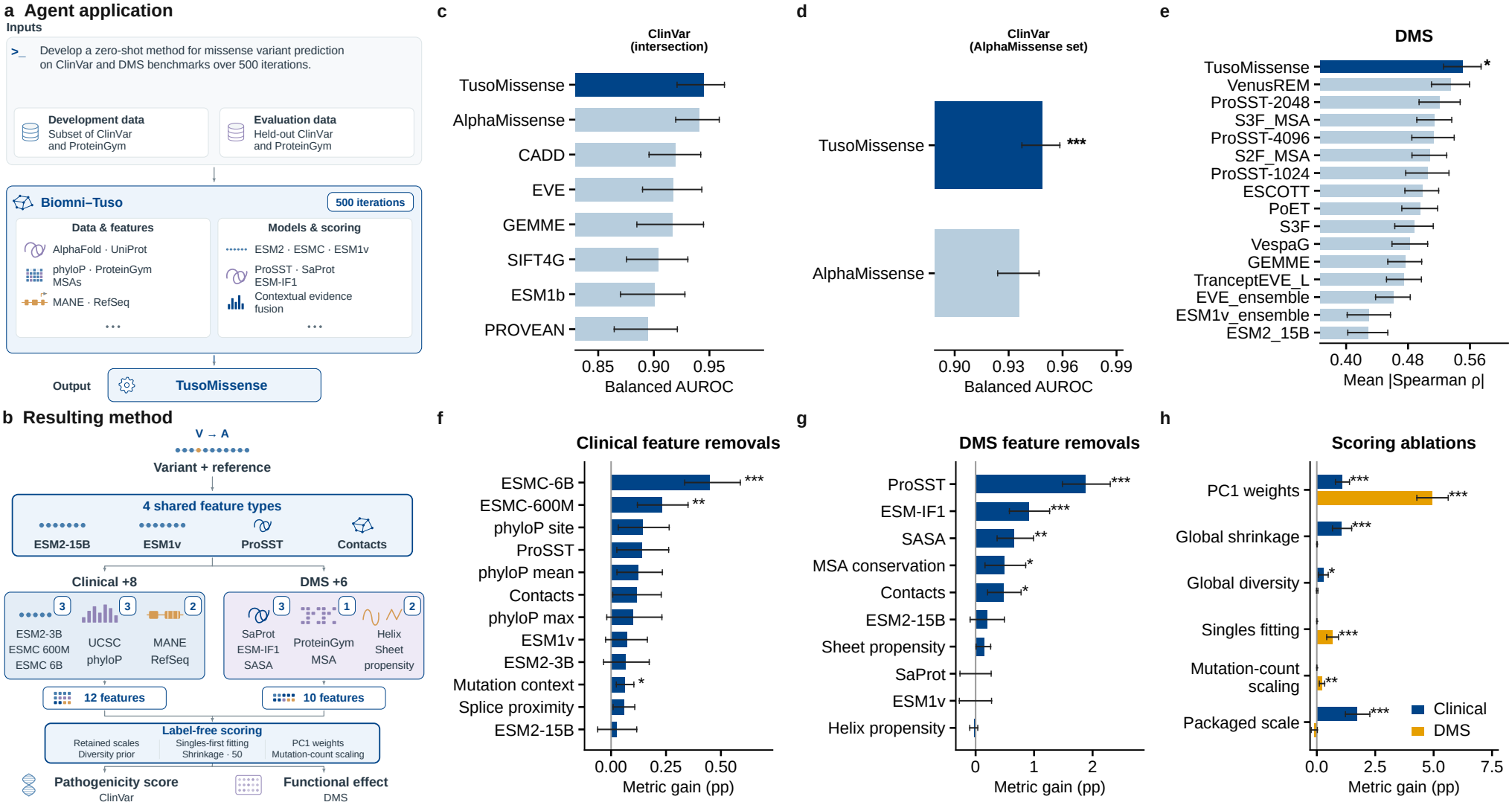
Clinical and functional missense variant prediction using TusoMissense. **(a)** Schematic of method development using Biomni-Tuso to construct a shared scoring procedure for clinical pathogenicity and protein-function prediction over 500 iterations. **(b)** Overview of TusoMissense. Protein-model scores and genomic, evolutionary, and structural annotations are combined using weights derived from feature correlations, with local weights shrunk toward a global consensus. Diversity weighting and mutation-count scaling further determine each variant’s score. The scoring procedure is described in Supp. Note 15. **(c**,**d)** Clinical pathogenicity discrimination in the common test cohort of 2,108 variants with predictions from 8 methods **(c)**, and the evaluation cohort of 9,862 variants compared with AlphaMissense **(d)**. Performance is measured by pooled AUROC after balancing pathogenic and benign variants within genes, averaged over five balancing samples. **(e)** Prediction of experimentally measured protein function across 174 deep mutational scanning (DMS) evaluation assays with predictions from 16 methods. Performance is measured by the equally weighted mean absolute within-assay Spearman correlation. Numerical benchmark results are reported in Supp. Table 10. **(f**,**g)** Loss of clinical AUROC **(f)** and mean absolute DMS correlation **(g)** after removing individual feature tracks. **(h)** Corresponding losses after changing the indicated scoring components. Ablations use the full clinical and DMS scoring collections. Effects are full-minus-ablated differences in metric percentage points; positive values indicate a benefit from retaining the component. Error bars denote 95% confidence intervals from 99,999 paired cluster-bootstrap samples, resampling genes for clinical prediction and assays for DMS. Stars indicate significant paired differences (two-sided centered-bootstrap tests; *, *P* < 0.05; **, *P* < 0.01; ***, *P* < 0.001). *P* values are Holm-adjusted within the comparison or ablation family in panels **c** and **e-h**; the single AlphaMissense comparison in panel **d** is unadjusted. Feature definitions are reported in Supp. Table 11. Development-versus-evaluation results and comparisons with Biomni are reported in Supp. Figs. 28 and 29. Development histories and the data and model choices explored are reported in Supp. Fig. 30.

We evaluated TusoMissense on clinical pathogenicity discrimination and prediction of experimentally measured protein function. The clinical comparison across 8 methods used the intersection of 2,108 variants scored by all methods that were absent from Biomni-Tuso’s development set; we include a separate comparison against 9,862 variants scored by AlphaMissense and absent from Biomni-Tuso’s development set. Results are reported in Fig. 6c, d,e, Supp. Figs. 28 and 29, and Supp. Table 10. We draw two main conclusions. First, TusoMissense significantly improved clinical pathogenicity discrimination over AlphaMissense^50^: within-gene-class-balanced AUROC was 0.9485 vs. 0.9358 (*P* = 0.00054). This shows that a scoring rule combining protein-model predictions with genomic and structural context can improve the discrimination of pathogenic and benign variants. Second, TusoMissense significantly improved prediction of experimentally measured protein function: mean absolute within-assay Spearman correlation was 0.5504 vs. 0.5351 for VenusREM^51^, the strongest comparator (Holm-adjusted *P* = 0.0161). We conclude TusoMissense is a powerful method for both missense variant pathogenicity classification and functional fitness prediction.

We performed comprehensive ablations of individual features and scoring components to identify which parts of TusoMissense contributed to its improvements. Results are reported in Fig. 6f-h and Supp. Table 11, with method details in Supp. Note 15. We draw three main conclusions. First, removing individual clinical feature tracks showed that ESMC-6B and ESMC-600M produced the largest losses (ΔAUROC = −0.00450 and −0.00231; *P*_Holm_ = 0.00012 and 0.00132, respectively), while mutation-context information also contributed significantly (ΔAUROC = −0.00064; *P*_Holm_ = 0.0186), indicating that protein-model and genomic-context signals both support clinical discrimination. Second, DMS feature removals identified ProSST 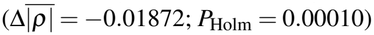 as the largest contributor, with additional significant contributions from ESM-IF1, solvent accessibility, alignment conservation and contacts 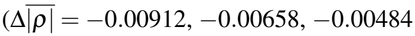 and −0.00471; *P*_Holm_ = 0.00010, 0.00128, 0.04734 and 0.01435, respectively); these results connect sequence preferences with structural constraints and evolutionary tolerance. Third, scoring-procedure ablations showed that replacing principal-component-based weights with equal averaging reduced performance on both endpoints 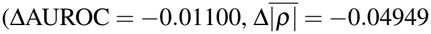 both *P*_Holm_ = 0.00006). Global shrinkage, diversity weighting and the prepared feature scales contributed to clinical discrimination (ΔAUROC = −0.01070, −0.00282 and −0.01721; *P*_Holm_ = 0.00006, 0.02376 and 0.00006, respectively), while estimating weights from single substitutions and accounting for mutation count contributed to functional prediction 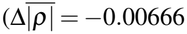 and −0.00216; *P*_Holm_ = 0.00010 and 0.00132, respectively). Together, these analyses show complementary information from diverse functional tracks can accurately predict missense variant pathogenicity and fitness in a zero-shot manner with the proper integration.

We performed two secondary analyses to support our conclusions. First, we evaluated TusoMissense against AlphaMissense and VenusREM in the clinical and DMS development cohorts, respectively, to assess generalization. Results are reported in Supp. Fig. 28 and Supp. Table 10. Clinical AUROC was 0.9533 vs. 0.9471 for AlphaMissense (*P* = 0.10215), while mean absolute within-assay Spearman correlation was 0.5680 vs. 0.5384 for VenusREM across 43 development DMS assays (Holm-adjusted *P* = 0.02562). The direction of these improvements was consistent with the results observed in the evaluation cohorts, supporting generalization from development to evaluation. Second, we ran Biomni for 500 iterations on the same development data. Evaluation results are reported in Supp. Fig. 29 and Supp. Table 10, and development histories and summaries of the data and model choices are shown in Supp. Fig. 30. Biomni used a single ESM annotation with limited tuning of its scoring procedure. TusoMissense substantially outperformed Biomni: clinical AUROC, 0.9499 vs. 0.8829 on 2,684 variants with matched predictions (Holm-adjusted *P* = 0.00002); DMS correlation, 0.5551 vs. 0.4369 across 174 assays (Holm-adjusted *P* = 0.00016). Biomni-Tuso experimented with 9 categories of functional information compared to Biomni’s 3, indicating the necessity of Biomni-Tuso’s principled data-space search over Biomni alone.

Together, these results show that Biomni-Tuso can develop an improved zero-shot missense prediction method by combining complementary protein and genomic information through a context-dependent scoring procedure.

### Advancing *in silico* prediction of cellular transcriptional responses to genetic perturbations

*In silico* prediction of cellular transcriptional responses to genetic perturbations offers a scalable approach to understanding cell biology^36^, but remains challenging due to complex gene-gene regulatory relationships, heterogeneity across cellular contexts, and high levels of technical noise^28,52,79–83^. Moreover, leading methods can be computationally expensive, and their evaluation depends strongly on whether metrics capture perturbation-specific biological signals^28,36,80^. Here, we tasked Biomni-Tuso with developing an efficient method for predicting the effects of unseen CRISPRi-perturbed genes within a cell line, given measured responses to other gene perturbations in that line. We used Biomni-Tuso because this task requires open-ended integration of diverse biological data while reasoning across several expression and discovery metrics. We did not benchmark STATE, whose intended cross-cell-line transfer setting differs from this application^83^. We considered four complementary benchmark families (Fig. 7a; Supp. Table 12): Systema^28^, CellSimBench^35,80^, PerturbHD expression prediction, and PerturbHD hit discovery^36^. We considered the primary PerturbHD expression and discovery metrics and the recommended Systema and CellSimBench metrics, resulting in 27 total metrics. Systema evaluates perturbation-specific responses through reference-centered correlations and retrieval of the corresponding perturbation; CellSimBench’s weighted errors, weighted *R*^2^ and normalized inverse rank distinguish informative predictions from uninformative controls; and PerturbHD additionally evaluates recovery of pathway hits at specified screening budgets and false-discovery operating thresholds. Development used one dataset and split seed per benchmark from the HepG2 and RPE1 datasets, followed by evaluation on K562 and Jurkat datasets. We ran Biomni-Tuso for 500 iterations to improve performance on all metrics simultaneously on these benchmarks (Fig. 7a). We compared with the precomputed benchmark methods, including GEARS, scGPT, and PRESAGE; PRESAGE was additionally run on Systema because of its strong performance elsewhere (Supp. Fig. 32).

**Fig. 7.**
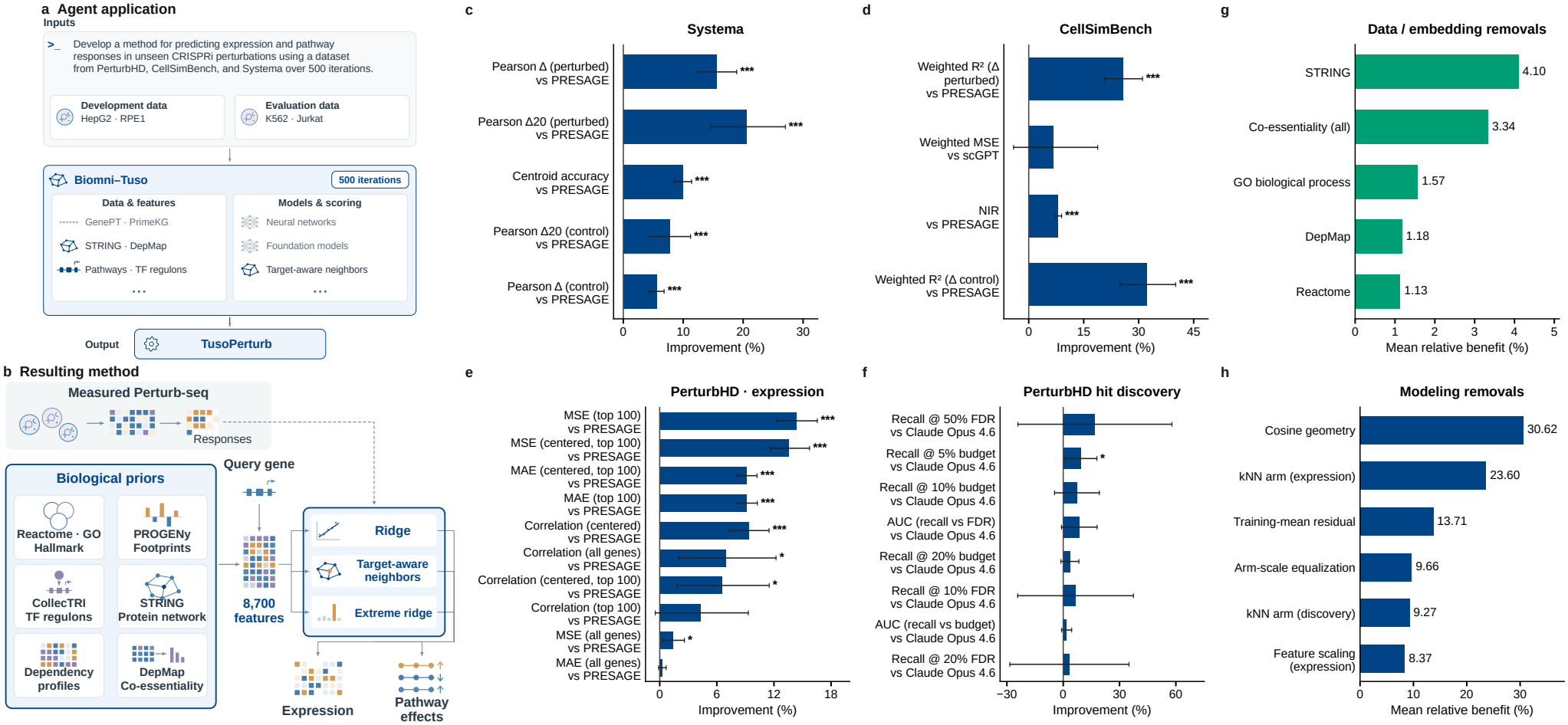
Prediction of unseen genetic perturbations using TusoPerturb. **(a)** Schematic of method development using Biomni-Tuso to predict responses to unseen CRISPRi-perturbed genes within a cell line, with a 500-iteration budget. Development and evaluation datasets are specified in Supp. Table 12. **(b)** Overview of TusoPerturb. Pathway, regulatory, network, and gene-dependency features are combined with ridge regression, transfer from similar measured perturbations, and prediction of extreme responses. Prediction amplitudes are calibrated by cross-fitting. Data representations and the prediction procedure are described in Supp. Table 13 and Supp. Note 16. **(c**,**d**,**e**,**f)** Relative improvement over the indicated comparator for Systema **(c)**, CellSimBench **(d)**, PerturbHD expression prediction **(e)**, and PerturbHD discovery **(f)**, comprising 5, 4, 10, and 8 metrics, respectively. Gains are calculated as 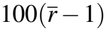, where *r* is the TusoPerturb-to-comparator score ratio for higher-is-better metrics and the reciprocal ratio for error metrics. Eligible datasets are weighted equally. Positive values indicate better performance by TusoPerturb. Stars indicate significant improvements over the indicated comparator. Numerical results are reported in Supp. Table 14. **(g**,**h)** Mean relative benefit of retaining the indicated data representations **(g)** and modeling components **(h)**. Effects are direction-adjusted full-minus-ablated differences normalized by the absolute full-model dataset mean, with datasets weighted equally within each metric. Data removals average all 27 metrics, whereas modeling removals average the applicable expression or discovery metrics. Positive values indicate a benefit from retaining the component. Numerical ablation results are reported in Supp. Table 15. Dataset-specific scores, complete ablations, comparisons with Biomni, and runtime measurements are reported in Supp. Figs. 31–S42. Development histories and the data and model choices explored are reported in Supp. Fig. 43.

Over 500 iterations, Biomni-Tuso developed TusoPerturb, a machine-learning framework for predicting unseen gene perturbations, by exploring transformations of 14 candidate data sources and 251 model variants, including representations from deep learning methods scGPT^82^, Geneformer^84^ and GenePT^85^ (Fig. 7b; Supplementary Note 16; Supp. Fig. 43). Remarkably, despite trying a myriad of deep learning and foundation model techniques, TusoPerturb does not leverage any deep learning whatsoever, in stark contrast to related methods in the field. The final method represents each perturbed gene using pathway and biological-process memberships, regulatory footprints, transcription-factor target sets, protein-association networks and gene-dependency information, assembled into nine feature blocks with 8,700 columns (Supp. Table 13). These features encode the processes in which a gene participates and its regulatory, functional and fitness relationships with other genes, which can identify perturbations with similar downstream effects. TusoPerturb’s model combines continuous ridge regression, response-informed nearest-neighbor transfer and prediction of extreme responses. Ridge regression captures graded associations between gene features and response outputs, nearest-neighbor transfer borrows observed effects from functionally related perturbed genes, and the extreme-response predictor emphasizes the relatively rare perturbations with large effects on an output. Cross-fitted calibration adjusts output amplitudes using only measured fitting responses. The resulting design combines biological representations with modeling choices tailored to generalizing perturbation responses.

We evaluated TusoPerturb across the four perturbation-prediction benchmarks. Results are reported in Fig. 7c,d,e,f, Supp. Figs. 32–S40, and Supp. Table 14. We draw five main conclusions. First, TusoPerturb achieved an average relative improvement of 9.80% over the indicated comparator for each metric, with higher point estimates on all 27 metrics and significant improvements in 17 of 27 metrics (nominal *P* < 0.05), indicating a broad improvement over state-of-the-art, regardless metric used. Second, TusoPerturb improved Systema response metrics relative to PRESAGE: relative gains were 15.55% and 20.57% for perturbation-centered correlations across all genes and the top 20 genes, 5.58% and 7.73% for the corresponding control-centered correlations, and 9.90% for centroid accuracy (all *P* <= 0.00005), supporting more accurate prediction of perturbation-specific responses. Third, TusoPerturb improved performance on CellSimBench across its four recommended metrics: relative gains were 25.81%, 32.17%, and 8.03% for perturbation-centered weighted *R*^2^, control-centered weighted *R*^2^, and NIR, respectively (all *P* = 0.00005), and 6.72% for weighted MSE (*P* = 0.234369; 95% CI, − 4.130033% to 18.805968%, from independent marginal-SEM propagation), supporting improvements under calibrated measures of expression accuracy and perturbation retrieval. Fourth, TusoPerturb improved PerturbHD expression prediction over PRESAGE across ten metrics, including relative gains of 14.35%, 13.61%, 9.18%, and 9.15% for top-100 differentially expressed-gene MSE, centered MSE, MAE, and centered MAE, respectively, and 9.38% for all-gene centered Pearson correlation (all *P* = 0.00005), as well as 1.44% for all-gene MSE (*P* = 0.0122), supporting more accurate prediction of perturbation-induced expression changes. Fifth, TusoPerturb improved PerturbHD discovery across eight metrics relative to Claude Opus 4.6: relative gains were 9.46%, 7.32%, and 3.56% for recall at 5%, 10%, and 20% budgets (nominal *P* = 0.038631, 0.128811, 0.105391, respectively); 6.57%, 3.30%, and 16.86% for recall at 10%, 20%, and 50% FDR (nominal *P* = 0.582368, 0.752644, 0.270928, respectively);and 1.81% and 8.57% for budget-recall and FDR-recall AUC, respectively (nominal *P* = 0.128273, 0.065319, respectively), supporting the use of predicted responses to prioritize perturbations for follow-up experiments. Notably, these results were achieved while using substantially fewer computational resources than PRESAGE; TusoPerturb required 1.55 minutes per fit using an eight-thread CPU and no GPU, compared with 8.68 minutes for PRESAGE using an NVIDIA A10G GPU (Supp. Fig. 31).

We performed ablations of TusoPerturb’s data representations and modeling components to identify which choices contributed to its improvements. Results are reported in Fig. 7g,h, Supp. Fig. 41, and Supp. Table 15. We draw three main conclusions. First, removing biological representations showed the largest mean effects for STRING and the combined co-essentiality features, corresponding to relative benefits of 4.10% and 3.34%, respectively, indicating functional relationships between genes contribute to transferring perturbation responses. Second, modeling ablations identified using cosine similarity for response transfer and transferring responses from similar fitting perturbations as particularly important, with mean relative benefits of 30.62% and 23.60%. Third, discovery ablations showed that balancing prediction scales and transferring responses from neighboring perturbations contributed benefits of 9.66% and 9.27%, respectively, indicating that accounting for both response magnitude and functional similarity between perturbations is critical for accurately recovering pathway effects.

We performed three secondary analyses to support our conclusions. First, we examined performance separately across all benchmarking datasets to assess generalization. Results are reported in Supp. Figs. 32–S40 and Supp. Table 12. TusoPerturb outperformed PRESAGE on all ten PerturbHD expression metrics in both RPE1 and HepG2, supporting generalization from development to evaluation data. Second, we ablated additional preprocessing and modeling steps beyond the main components examined above. Results are reported in Supp. Fig. 41 and Supp. Table 15. Predicting deviations from the mean response across fitting perturbations and scaling expression features contributed mean relative benefits of 13.71% and 8.37%, respectively. Third, we compared TusoPerturb with Biomni run for 500 iterations on the same prediction task. Evaluation results are reported in Supp. Fig. 42, and development histories and summaries of the data and model choices are shown in Supp. Fig. 43. TusoPerturb achieved higher point estimates in 27/27 comparisons, with significant improvements in 19/27 (*P* < 0.05). Biomni produced a simpler pipeline leveraging one embedding source, developing a GenePT^85^-based ridge regression. Biomni spent 92.5% of its iterations experimenting with the modeling component, compared to Biomni-Tuso’s 50.5%.

In summary, Biomni-Tuso is able to develop a powerful and efficient model for unseen gene perturbation prediction that achieves strong performance at expression prediction and pathway recovery.

## Discussion

We introduced TusoAI, an agentic AI tool to automate method development in computational biology through a joint search over both data and code. We applied TusoAI to 14 biological problems spanning single-cell and spatial genomics, genetics, and protein biology. We established that TusoAI can autonomously develop powerful and efficient methods across diverse tasks that consistently outperform the leading best methods. These new methods were often developed for a very low amount of LLM API cost. Comprehensive ablation studies in peptide-MHC interactions, enhancer-gene linking, variant effect prediction, missense variant prediction, and genetic perturbation revealed what modeling components and data integration strategies were key to advancing the state-of-the-art in each of these respective fields. These results provide a powerful and accessible new foundation of automated research and method development for computational biology.

A key advantage of TusoAI is its ability to jointly model the search between data and code in a similar manner to how a real computational biologist would. Rather than relying solely on an LLM to infer the proper next direction for method development, TusoAI incorporates extensive priors and information gathering to inform developing the next generation of methods. In addition, TusoAI explicitly favors simpler and more efficient methods, resulting in a number methods that are orders of magnitude faster while running on a single CPU. We have demonstrated the value of TusoAI across a number of diverse applications. As the scale and diversity of biological data continues to grow, TusoAI will become increasingly important to augment biological method developers such that the tools needed to analyze data are not outpaced by the data generation itself.

We note several limitations and directions for future work. First, TusoAI largely focuses on repeated experimentation of algorithm designs and data integration strategies, however, not every type of biological method falls into these categories. TusoAI could extend to statistical models, which require extensive derivation and assumption validation, by incorporating math agents in the loop. To extend to generative models, that do not have clear benchmarks and instead rely on extensive analyses to computationally validate, TusoAI could leverage a biomedical agent as the performance annotator to conduct open-ended analyses and reasoning, in place of a simple set of benchmark metrics. Second, TusoAI relies on LLM APIs and will not work in private data settings such as UK Biobank. This could be accounted for by integration with a secure LLM environment, or by leveraging open-weight models. Third, TusoAI performs many iterations on a fixed subset of the benchmark and may overfit its modeling design to that specific subset, although through generalization analyses we assessed this was unlikely to be a significant problem. Designating proper benchmark subsets and generalization design is critical for properly developing robust, generalizable methods with any agentic system. Fourth, TusoAI relies on a fixed benchmark with headroom for improvement, which is not present for many yet-explored fields of biology. Future work may use biomedical agents to autonomously design comprehensive benchmarks, then use TusoAI to automatically develop a powerful method on the new benchmark.

## Acknowledgements

We are grateful to Richard Border, Buu Truong, Ana Prieto, Boshen Yan, Eric Chen, and other members of the Zhang lab for helpful discussions and feedback. We are grateful to all members of Phylo for engineering improvements to Biomni to make it maximally compatible with TusoAI and Biomni-Tuso.

## Author Contributions Statement

A.T. and M.Z. designed the study and developed the methodologies. A.T. analyzed the data. A.P., K.H., and M.Z. supervised the research. E.D., J.K., K.H., J.S., J.D., M.C., L.P. L.L. provided expert guidance and feedback on analysis, results and biological interpretations. A.T. and M.Z. wrote the manuscript with feedback from all authors.

## Methods

### TusoAI method

TusoAI takes as input a computational method *M*_0_, optional auxiliary datasets, and a benchmark returning an evaluation metric *J*(·); it outputs an improved method through automatic code-and-data-space optimization.

The method codebase may span a large repository, with individual code sections specified by the user for local optimization to ensure scalability; the auxiliary datasets provide complementary biological information or prior knowledge and are typically from different modalities than the primary benchmark measurements used for method development and evaluation; and the evaluation metric *J*(·) is defined over benchmark datasets and returns a scalar score for a given method.

TusoAI consists of 2 main steps. First, TusoAI generates a search space for code and data optimization based on existing literature and domain knowledge, organized into a 3-level knowledge tree comprising optimization targets (individual code sections or auxiliary datasets), high-level directions within each target, and concrete strategies within each direction. Second, TusoAI iteratively improves the method by adaptively sampling optimization targets and the corresponding directions, performing local mutations by implementing and evaluating the corresponding strategies, and using empirical feedback to maintain a diverse set of promising solutions for subsequent iterations.

TusoAI provides efficient and robust code optimization by grounding the search space in scientific literature and adaptively prioritizing promising search directions based on empirical feedback, analogous to its preliminary version^23^. In addition, TusoAI scales to repository-scale codebases rather than individual scripts, supports joint code-and-data-space optimization rather than code-only optimization. We further provide an extended version, Biomni-Tuso, integrated with Biomni^15^, which enables more flexible, open-ended planning and method development beyond prespecified optimization targets and parameters. We provide a high-level description of the key procedures below, followed by details of individual components in subsequent subsections.

### Inputs

Codebase *M*_0_ with prespecified code sections, optional auxiliary datasets, benchmark returning evaluation metric *J*(·), monetary and/or time budgets.

### Step 1. Synthesize domain knowledge

Construct a 3-level knowledge tree, where level-1 nodes represent optimization targets corresponding to individual code sections or auxiliary datasets, level-2 nodes represent high-level directions within each optimization target, and level-3 nodes represent concrete strategies within each direction.

Generate, for each code optimization target, 10 directions and 20 strategies per direction using the agent’s domain knowledge, then augment this knowledge using information from 10 scientific papers retrieved for the task as a whole; additionally, append prespecified directions, such as general method development. For each data optimization target, use agent-guided dataset summarization and exploration to generate 15 task-specific data-integration strategies, and append five simple, prespecified strategies, such as “use this data to improve the model”.

Initialize sampling probabilities uniformly over optimization targets, 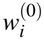 For code targets, ask an LLM which directions are likely to be most useful at the beginning of development and normalize its scores to initialize the direction weights 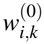 data targets retain their integration strategies in a single data-specific branch.

### Step 2. Iterative evolution

Initialize the method pool, *P*^(0)^ = {*M*_0_}, and iterate until the development budget is exhausted.

### Step 2.1. Select the method to evolve

Cluster the current method pool *P*^(*t*)^ using code embeddings, select a champion from each cluster as the lowest-complexity method among those achieving at least 99% of the best performance in that cluster, and uniformly sample one champion for evolution. Reduce the number of clusters by one every 60 minutes of elapsed development time to progressively concentrate the search on more promising candidates.

### Step 2.2. Evolve the selected method

Sample an optimization target *i* according to 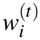 and a direction *k* for that target according to 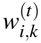. Evolve the selected method *M* ∈ *P*^(*t*)^ to generate *M*′ based on the sampled direction *k* and its associated strategies. Add *M*′ to the method pool, *P*^(*t*+1)^ ← *P*^(*t*)^ ∪{*M*′}; append a summary of the result to direction *k*; and update both the target-level probability 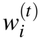 and direction-level probability 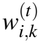 by multiplying by 100 if *J*(*M*′) > *J*(*M*) and dividing by 2 otherwise, followed by renormalization to ensure valid probability distributions.

#### Outputs

Return a final method satisfying the same performance-eligibility and efficiency criteria used for champion selection: among methods within 1% of the best final score, select the one minimizing the code-length and runtime criterion *C*(*M*) defined below.

### Synthesize domain knowledge

TusoAI aggregates a wide body of domain knowledge relevant to solving the specified problem. First, for each code-section optimization target, TusoAI uses the agent’s existing knowledge to construct a list of 10 high-level research directions relevant to the task, such as “cell state representation” or “spatial context”, and 20 low-level strategies within each direction with room for interpretation given the current state of the code, such as “consider kNN-based smoothing” or “incorporate spatial regularization”. For each code target, it additionally includes 4 prespecified directions: *general method development, simplification and efficiency, ablation*, and *diagnosis and debugging*. This knowledge can be aggregated with a more powerful LLM and then used later in the loop by a cheaper LLM, effectively distilling the more powerful LLM’s knowledge. Second, to augment this agent-generated knowledge, TusoAI retrieves and parses 10 relevant papers in total for the task from Semantic Scholar^86^, summarizes technical details missing from the current knowledge trees, and appends new directions or strategies to the relevant code targets as needed.

All directions are initialized with an LLM, initially prioritizing those that may be more useful in the beginning of the development process, which are subsequently updated and used for selective sampling of stronger directions in the loop.

For auxiliary datasets, TusoAI starts from a supplied read command or infers one from the file path. The agent writes and executes a lightweight inspection script that reports the data structure, dimensions, identifiers, variable types, missingness, ranges, and representative records as appropriate. It then refines this script using the observed output, retaining the latest successful profile as the dataset summary. The summary, task description, and intended use of the data guide the generation of integration strategies^23^. Five additional strategies encourage capturing the main signal, constructing a useful representation, aggregating over natural groupings, handling noise and missingness, and comparing alternative formulations. These summaries and strategies are cached for use in subsequent data-space iterations.

### Selecting the method to evolve

After each successful iteration, where the candidate runs and returns an evaluation metric, the candidate is added to the method pool. The method pool at iteration *t*, namely *P*^(*t*)^, is clustered into a prespecified number of clusters using embeddings of each method’s Python code; this encourages small variations of the same method family to be assigned to the same island rather than treated as diverse branches. A champion of each cluster is defined as the least-complex method among those with performance within 1% of the top-performing solution in that cluster. For a method *M*, complexity is defined as 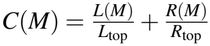, where *L*(*M*) and *R*(*M*) denote the code length and runtime of *M*, respectively, and *L*_top_ and *R*_top_ denote the corresponding values for the top-performing method in the same cluster. The cluster champion is the eligible method with the smallest value of *C*(*M*), thereby favoring both faster and shorter code and dropping variants with unnecessarily inefficient or lengthy algorithms.

The number of clusters is initially set as 3, and, after 60 min of elapsed development time, is reduced by 1 to focus the remaining budget on more promising candidates. This method-pool approach is readily parallelizable; additional threads and machines can concurrently sample champions and evolve them independently.

### Code-space evolution

For a given sampled code-section optimization target *i* and the corresponding sampled direction *k*, the agent is prompted with (i) the current method code *M*, (ii) 3 randomly sampled strategies within the direction, and (iii) the 10 most recent feedback items associated with this direction. The agent then generates a candidate method *M*′, which is integrated into the full code base and evaluated, with up to 3 attempts at debugging.

The predefined “diagnostic” and “ablation” directions are special cases that consists of two sequential edits: diagnostic first prints key method and data information then uses that information to generate a new method variant, ablation first ablates a key component of the current method then uses that performance effect to generate a new method variant. Feedback is generated by the agent summarizing the change that was made and how it affected performance, and is then assigned to the corresponding direction.

This design serves 3 main purposes. First, diverse algorithmic changes are encouraged rather than simple tuning, as the agent must abide by the hypotheses sampled from the knowledge tree, which are almost entirely algorithmic. Second, sampling feedback separately for each direction includes only relevant information while avoiding saturation of the LLM context. Third, strong research directions are explicitly prioritized, rather than relying on an agent to accurately reason about the best direction from a long memory.

### Data-space evolution

For a sampled data optimization target *i*, data-space evolution uses the file path, read command, dataset summary, and integration strategies associated with an auxiliary data source. At each iteration involving this data source, TusoAI uses its integration strategies, summary, and recent attempts to propose a new way of incorporating the data, edits the corresponding code target, and evaluates the resulting method with the same benchmark.

A run may include multiple data and code optimization targets, but each iteration selects exactly one target: either one dataset-integration target or one code section. The targets share the adaptive selection mechanism, while each retains its own knowledge and history; a data-space edit and a code-space edit are not performed together in the same iteration.

### Scalability

TusoAI does not use a general free-roaming agent harness such as Claude Code or Codex. Instead, it uses a custom harness that views and edits only specified regions of the code at a time, following the code-evolution strategy. This enables highly efficient development, as each agent prompt can be engineered to make effective use of prompt caching and contain only the needed information, and codebases of arbitrary size can be developed efficiently because most of the code does not need to enter the agent’s context. The harness also safeguards the evaluation script from the agent, preventing the agent from inadvertently editing the evaluation and thereby changing the objective being optimized. It further allows researchers to improve specified components of their method while keeping the remainder fixed.

### Integration with Biomni

Biomni-Tuso is a direct implementation of the TusoAI protocol using Biomni for open-ended computational biology method development and enables substantially more flexible optimization, including optimization of the full codebase instead of prespecified code sections, and the addition of new auxiliary data on the fly instead of relying on users to provide such data as input. All Biomni-Tuso applications reported here used Kimi-K3^87^ through the hosted Biomni Lab platform^88^, rather than the open-source Biomni distribution.

First, Biomni-Tuso orchestrates a comprehensive optimization plan across method families, auxiliary data, directions, and strategies, referred to as a “scientific portfolio”, by jointly inspecting the code and data and searching the relevant literature, biomedical databases, pretrained representations, and software ecosystem. Method families include alternative representations, objectives, or complete pipeline formulations rather than only local modifications of the current best method. Directions may span representation and feature engineering, model form, objective design, biological prior and auxiliary-data integration, robustness and calibration, diagnosis, ablation, and simplification. Strategies based on external evidence are converted into actionable method components, such as a feature, embedding, graph, prior, loss, or inference rule, rather than retained only as background knowledge; for each proposed component, Biomni-Tuso states the hypothesized mechanism, its biological rationale, the expected benefit, and the principal failure mode.

Second, Biomni-Tuso adaptively searches for and evaluates external auxiliary data to support method optimization. When auxiliary information may address a missing signal, Biomni-Tuso searches for relevant public datasets or biological knowledge, verifies their coverage and relationship to the prediction target, and integrates them through a defined feature or prior interface. Each data source is evaluated against an otherwise identical version of the method that excludes that source, ensuring that improvements arise from complementary biological information rather than additional complexity alone. During development, Biomni-Tuso checks data provenance, label access, split boundaries, and suspicious performance changes for possible leakage or overfitting, and uses independent development subsets or diagnostic comparisons to investigate them. Please see the “Biomni-Tuso procedure” subsection below and Supplementary Note 1 for more details.

### Biomni-Tuso procedure

#### Inputs

A natural-language description of a biological prediction task and the desired evaluation, together with a development budget specified as a maximum number of iterations (default *N* = 50). An initial method codebase, benchmark files, and auxiliary datasets may be supplied but are optional; otherwise, Biomni-Tuso identifies the data, constructs a runnable starting method *M*_0_, and defines the benchmark returning *J*(·) and any secondary guardrail metrics before development.

#### Step 1. Initialization

First, freeze the evaluation by defining the prediction interface, development data, primary evaluation metric *J*(·), metric direction, guardrails, permitted auxiliary information, and leakage constraints, and evaluate the starting method *M*_0_ and at least one simple or trivial control; these definitions remain fixed across iterations. Second, initialize the set of direction classes with initial sampling weights 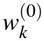: *K* = {representation:0.16, model form:0.14, objective:0.13, data integration:0.12, diagnosis:0.11, ablation:0.10, robustness:0.09, efficiency:0.08, derivation:0.05, packaging:0.02}.

#### Step 2. Synthesize scientific portfolio

Inspect the task, data, codebase, relevant literature, biomedical resources, and available computational methods. From this evidence, construct:

1. A method blueprint describing the current pipeline, biological assumptions, likely bottlenecks, and protected interfaces;
2. A portfolio *ℱ* ^(0)^ of competing method families that differ in representation, model form, objective, biological prior, data source, or inference strategy;

An initial strategy backlog *ℬ* ^(0)^ containing approximately 5-15 active ideas generated from the code, data, benchmark, literature, and available external resources, where each strategy *s* ∈ *ℬ* ^(0)^ specifies a proposed method component, its biological or statistical mechanism, its principal risk, a falsifiable prediction, and the smallest experiment that can test it. Strategies are tagged with one or more applicable direction classes in *K*; the backlog is generated and revised during development.

#### Step 3. Iterative evolution

Initialize the candidate pool *P*^(0)^ = {*M*_0_}, and record the baseline score, method family, runtime, guardrails, and initial diagnostic observations. For iterations *t* = 1, …, *N*:

1. Sample a direction class *k*^(*t*)^ based on the current weights 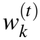
2. Use the current portfolio *ℱ* ^(*t*)^, experimental feedback, error analyses, and backlog *ℬ*^*(t*)^ to select or formulate a concrete strategy *s*^(*t*)^ compatible with class *k*^(*t*)^; if no suitable strategy is present, generate one from the current scientific evidence and add it to the backlog;
3. Select a candidate method *M* from either a leading method family or a scientifically plausible underexplored family in *ℱ* ^(*t*)^;
4. Implement the strategy to obtain *M*′, allowing either a targeted component change or a complete reformulation of the representation, model, objective, or inference procedure;
5. Evaluate *M*′ under the frozen procedure to obtain *J*(*M*′), guardrail metrics, and any relevant subgroup, robustness, or calibration results;
6. When the result is mechanistically unclear, perform targeted diagnosis or one-component-at-a-time ablation and use the result to generate a revised hypothesis;
7. Classify the candidate decision as: *d*^(*t*)^ ∈ {accept, archive, reject, infrastructure}, where accepted candidates provide a robust improvement without material guardrail degradation, archived candidates provide useful scientific or subgroup evidence without becoming the overall leader, rejected candidates lack reproducible benefit or add unsupported complexity, and infrastructure failures are not interpreted as evidence against the scientific hypothesis;
8. Multiply the sampled direction weight 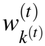 by 1.25, 1.05, 0.85, 1 for *d*^(*t*)^ = accept, archive, reject, infrastructure, respectively; then cap each probability from below at 0.01 and renormalize the weights to obtain a valid probability distribution;
9. Add *M*′ and its experimental record to the candidate pool,

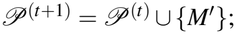

update *ℱ* ^(*t*)^ by assigning *M*′ to a method family; and update the backlog *ℬ* ^(*t*)^ to record changes in *M*′ and insights from the empirical results. Mark the tested strategy as completed and record its outcome; retain unresolved ideas and add follow-up strategies supported by the result. Successful mechanisms generate nearby variants, combinations, and simplifications, whereas failed or ambiguous experiments generate diagnostic, ablation, data-quality, or alternative-formulation hypotheses, keeping a focused backlog of active experiments.

#### Step 4. Refine finalists

At the end of the budget, construct a finalist set containing leading candidates from distinct method families and simplification levels. Re-evaluate the finalists and the starting baseline under the frozen procedure, using repeated seeds or folds when stochastic variation is material. Perform final ablations to remove components whose contribution is not reproducible.

#### Outputs

Return the simplest finalist that retains a robust improvement in *J*(·), satisfies the prespecified guardrails, and has experimentally supported components and understood principal failure modes. Also return the complete development history, including the scientific hypotheses, auxiliary information tested, candidate lineages, evaluation results, diagnoses, ablations, and conclusions.

We discuss 3 additional details. First, throughout development, Biomni-Tuso preserves multiple method families and repeatedly tests orthogonal biological information and complete method refactors, preventing the search from collapsing into local modifications of the current leader. Second, for larger tasks, Biomni-Tuso allows multiple rounds of method development, each consisting of *N* = 50 iterations by default. Between rounds, the user may initiate another set of iterations, update the evaluation metric based on observed issues, provide specific instructions, or otherwise redirect development. This allows user input or Biomni-Tuso to reconsider the development strategy between rounds, while the procedure remains fixed within each round. Third, for computationally intensive tasks, Biomni-Tuso can define a reduced development benchmark for initial candidate screening before evaluation on the complete benchmark. For example, when the full dataset contains all 22 chromosomes, development may initially use data from a single chromosome. In these cases, candidates may first be screened using a computationally reduced development evaluation. Before promotion, promising candidates are re-evaluated using the complete permitted development data and the full set of guardrails. Candidates whose improvement does not persist are rejected as development-set overfitting.

### Single-cell and spatial biology benchmarks

We analyzed nine tasks from five benchmarking studies^37,40,42,44,46^, using the task-specific metrics and development/evaluation partitions in Supp. Tables 2 and 16. Agents received the same starting Python function, development benchmark, and $10 budget, without auxiliary-data search. Accuracy ratios used mean split ratios for RNA-to-protein prediction; dataset averages of four clipped metric ratios for spatial transcript prediction; geometric-mean clipped ratios for spatial clustering; combined Pearson-correlation and transformed-RMSE ratios for bulk deconvolution; a ratio of mean scores for spatially variable genes; and mean ratios for the remaining tasks. We used 10,000 paired bootstrap draws, resampling samples within datasets for bulk deconvolution. One-sided normal-approximation tests assessed improvement over the reference at *P* < 0.05, with standard errors estimated from the lower bootstrap confidence bound. Runtime summaries are geometric means of reference-to-method elapsed-time ratios. Secondary analyses compared agents, LLM backbones, and development versus evaluation performance; the latter used two-sided label-permutation tests with the same task-specific estimators.

### MLS-Bench

We evaluated six MLS-Bench tasks^56^: protein-ligand binding, mutation fitness prediction, molecular property prediction, protein structure representation, virtual screening, and inverse protein folding, with 3 datasets per task. Biomni-Tuso performed 20 iterations per task under the published benchmark protocol. Comparisons included the published task reference, five precomputed agent baselines, and Biomni. We retained each task’s original metric and summarized its ratio to the published reference. Confidence intervals from the task summaries were used for one-sided normal-approximation tests at *P* < 0.05. Task scores, comparator coverage, and metric definitions are reported in Supp. Table 3.

### SWING

We retained SWING’s interaction vocabulary and Doc2Vec embeddings^32^ and used a $10 development budget with a fixed 10% partition of DRB1*01:02 interactions. Evaluation excluded this allele and comprised four unseen-target tasks, one cross-class task, and two human-to-mouse tasks (Supp. Tables 4 and 16). The encoder used unlabeled query sequences, while supervised fitting used source-population labels. We calculated AUROC within tasks and equally weighted task means within each setting. Confidence intervals used 10,000 paired peptide-cluster bootstrap draws; SWING-TusoSWING contrasts used two-sided normal tests with bootstrap standard errors and Holm^89^ adjustments. We ablated the boosted classifiers, residual reweighting, and latent projection, and recorded fitting times. Additional analyses evaluated individual transfer tasks, AUROC by peptide length, class-resolved score distributions, and recovered peptides (Supp. Table 5). AutoResearch used Claude 5 Sonnet and a $10 budget; its fixed-split predictions were scored on the same seven tasks with paired peptide-cluster confidence intervals.

### Enhancer-gene linking

We used pgBoost’s eQTL, CRISPR, and GWAS benchmarks^30^. GWAS positives link noncoding variants with PIP > 0.1 to the unique gene within 1 Mb containing a coding variant with PIP > 0.5 for the same trait. Models were refitted by leave-one-chromosome-out evaluation across 22 chromosomes; development used even-chromosome eQTL/CRISPR results, and main evaluation used odd-chromosome eQTL/CRISPR and all-chromosome GWAS results. Distance filters preceded AUERC calculation, which weights enrichment over recall 0.01-1 by 1− *r*. Paired one-sided normal tests used gene-cluster bootstrap standard errors; ablations used jackknife standard errors and two-sided tests. Fine-mapped-SNP analyses separately used variants from 94 UK Biobank traits with PIP > 0.5 for any trait^66^. Links followed pgBoost’s global top-5% convention: among eligible SNP-gene pairs beyond 1 kb, the score percentile 1 −rank*/N* must exceed 0.95, assigning tied scores their smallest rank. Each SNP with at least one qualifying gene was counted once. Additional analyses compared model and feature variants, a $100 AutoResearch run, other published methods, chromosome subsets, average enrichment, feature correlations, and individual loci (Supp. Tables 6, 7, and 16).

### Regulatory variant effect prediction

We analyzed the 19 AlphaGenome benchmarks with released scores and labels^29^, using odd chromosomes for development and even chromosomes for the main display. Predictions used five outer chromosome-grouped folds, five inner chromosome-grouped folds for model selection, and averaging over three seeds (Supp. Note 14). Chromosome-specific results subset these out-of-fold predictions. Relative improvement was 100(*s*_TusoVEP_ −*s*_AlphaGenome_) / |*s*_AlphaGenome_|, retaining published metrics and count-weighted tissue aggregation where applicable. Main and partition-specific confidence intervals used 1,000 paired variant-bootstrap draws; all-chromosome intervals used 1,000 paired chromosome-cluster draws. Main comparisons used one-sided bootstrap probabilities, and feature-block ablations used Benjamini-Hochberg-adjusted^90^ values. Secondary analyses compared chromosome subsets, models using only the AlphaGenome score, and Biomni after 500 iterations. The Biomni comparison covered 18 compatible endpoints and used interval separation. Metrics, sample counts, feature definitions, and partitions are listed in Supp. Tables 8, 9, and 16.

### Missense variant effect prediction

Biomni-Tuso ran for 500 iterations on ClinVar pathogenicity and ProteinGym DMS benchmarks^33,34^. The scoring procedure used prepared features without outcome labels and was applied to the full reference collections before cohort and coverage filtering (Supp. Note 15). Comparators came from ProteinGym’s predictor collections and released AlphaMissense scores^50^. Clinical evaluation averaged five pooled AUROCs after balancing classes within each gene, excluding genes with only one class. DMS evaluation averaged absolute within-assay Spearman correlations equally across assays. We used 99,999 paired cluster-bootstrap draws over genes or assays, percentile confidence intervals, two-sided centered-bootstrap tests, and comparison-specific Holm adjustments. Feature ablations removed one track and re-estimated the fusion weights; scoring ablations changed weighting, shrinkage, diversity, fitting population, mutation-count scaling, or feature scaling. Biomni ran for 500 iterations and was assessed on matched available predictions. Cohort membership, comparator coverage, and features are specified in Supp. Tables 10, 11, and 16.

### Genetic perturbation prediction

Biomni-Tuso ran for 500 iterations to predict unseen-gene CRISPRi responses within cell lines using Systema, CellSimBench, and PerturbHD^28,36,80^. Predictors were refitted on measured fitting perturbations using five folds for CellSimBench and three split seeds otherwise. Gains were 100(mean ratio− 1), equally weighting eligible contexts; ratios were method/comparator for higher-is-better metrics and comparator/method for errors. The strongest eligible comparator was selected per context and metric. Available Systema, CellSimBench, and expression contrasts used 20,000 paired perturbation-cluster bootstrap draws and 20,000 paired output-swap tests. Ablations normalized direction-adjusted paired removal effects by the absolute full-model context mean; significance used two-sided one-sample *t*-tests across matched folds or seeds. Biomni ran for 500 iterations. Runtime averaged 24 fits per method across four datasets, two processing conditions, and three seeds. Contexts, metrics, data, and ablations are listed in Supp. Tables 12-16; the predictor is described in Supp. Note 16.

## Data availability

All benchmark datasets were previously published. The four multimodal single-cell tasks use MultiomeBenchmarking^46^, whose data access instructions are available at https://github.com/QuKunLab/MultiomeBenchmarking. Spatial transcript prediction and spatial cell-type deconvolution use the paired and simulated datasets from SpatialBenchmarking^37^ at https://github.com/QuKunLab/SpatialBenchmarking. Spatial clustering uses SDMBench^40^ at https://github.com/zhaofangyuan98/SDMBench; spatially variable gene detection uses the benchmark of Li et al.^42^ at https://github.com/pinellolab/SVG_Benchmarking. Bulk RNA deconvolution uses omnideconv/deconvData^44^, available at https://figshare.com/projects/deconvData/197794. The six MLS-Bench applications use the task definitions and data-access instructions at https://github.com/Imbernoulli/MLS-Bench and https://huggingface.co/datasets/Bohan22/MLS-Bench-Tasks^56^.

Peptide-MHC interaction data and transfer-task definitions are provided with SWING^32^ at https://github.com/jishnu-lab/SWING. Enhancer-gene benchmarks, reference predictions, and fine-mapped-variant inputs are provided with pgBoost^30^ at https://zenodo.org/records/14957607; the underlying UK Biobank fine-mapping is described by Kanai et al.^66^. Additional regulatory inputs follow ENCODE-rE2G^31^, available at https://github.com/EngreitzLab/ENCODE_rE2G. Individual feature names and source datasets are listed in Supp. Table 6.

Regulatory variant scores and labels are provided by the AlphaGenome research release^29^ at https://github.com/google-deepmind/alphagenome_research. The evaluated tasks, metrics, and sample counts are listed in Supp. Table 8, and auxiliary annotation sources are listed in Supp. Table 9. Clinical missense labels originate from ClinVar^33^; the processed clinical and DMS benchmarks and comparator scores are available through ProteinGym^34^ at https://github.com/OATML-Markslab/ProteinGym. AlphaMissense scores are available at https://github.com/google-deepmind/alphamissense^50^. Missense cohort definitions and feature resources are listed in Supp. Tables 10 and 11.

Perturbation inputs, reference predictions, and processing instructions follow Systema^28^ at https://github.com/mlbio-epfl/systema, CellSimBench^80^ at https://github.com/shiftbioscience/Perturbation-Models-Outperform-Baselines, and PerturbHD^36^ at https://github.com/snap-stanford/perturb-hd. Processed screen identities and evaluation metrics are listed in Supp. Table 12; auxiliary gene-representation resources are listed in Supp. Table 13.

The Supplementary Excel file contains the numerical source data for Supp. Tables 2, 3, 4, 5, 7, 8, 10, 12, 14, and 15. Development and evaluation assignments are catalogued in Supp. Table 16. The same application-specific data underpin the agent comparisons, ablations, and secondary analyses.

## Code availability

TusoAI is available at https://github.com/Alistair-Turcan/TusoAI, and Biomni-Tuso is available at https://github.com/Alistair-Turcan/Biomni-Tuso and through Biomni Lab (https://biomni.phylo.bio). Code for the 14 developed methods is available at https://github.com/Alistair-Turcan/TusoAI-paper.

## Supplementary Information

## Supplementary Notes

### 1. Choosing between TusoAI and Biomni-Tuso

TusoAI is ideal when the user is experienced in the task and knows what parts of the code and what additional data may offer room for improvement. Additionally, being knowledgeable about the benchmark, runtime, and machines needed are ideal. Biomni-Tuso can perform such tasks on the fly while doing the optimization and can be done purely in natural language through the Biomni Lab platform. TusoAI will perform more iterations for lower LLM API cost, while Biomni-Tuso is easier to use and more powerful especially if the user is less familiar with the task, albeit more expensive per iteration.

### 2. Justification of the agent taxonomy

In Supp. Table 1, code-space support denotes repeated implementation and quantitative evaluation; data-space support denotes explicit search over auxiliary information and its integration; low-budget support denotes sustained development with a small language-model budget; and code-free support denotes initialization from a natural-language objective without a researcher-written method and benchmark. Checks indicate explicit support, tildes partial or task-limited support, and crosses capabilities not established in the cited workflow.

AutoResearch, AutoScientists, AIDE, ERA, and AlphaEvolve explicitly optimize programs against supplied benchmarks, supporting code-space checks but data-space crosses^20,21,24–26^. AutoResearch, AIDE, ERA, and AlphaEvolve receive partial low-budget marks because their cost evidence or resource controls are task-dependent; AutoScientists’ reported multi-agent runs motivate a cross. They require benchmark and code setups, so we don’t classify them as code-free.

Biomni, Kosmos, and Robin combine code, data, and scientific reasoning without the same persistent candidate-method optimization protocol, motivating partial code-space and data-space marks^15,18,19^. Their natural-language interfaces support code-free checks, while comparable small-budget method development is not established. TusoAI and Biomni-Tuso explicitly search both code and data spaces. TusoAI’s budget-matched experiments support its low-budget check, but it requires an initial method and benchmark. Biomni-Tuso can construct these from a natural-language objective, supporting its code-free check; its broader workflow was not designed for the same low-budget setting.

### 3. RNA-to-protein prediction

Let 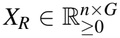 and 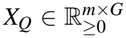 contain reference and query RNA counts for shared genes, and 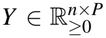 contain reference protein measurements. We predict query proteins from two RNA views, *L* = log(1 + 10^4^*X/s*) and 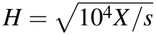, where *s* is the non-mitochondrial library size, falling back to total counts. Truncated SVD on pooled reference/query RNA supplies up to 160 and 96 coordinates, respectively. Genes are assigned to their largest absolute loading among the first 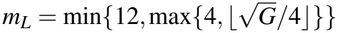 or 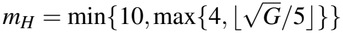 components. Component counts are bounded by the available dimensions. Module means, latent coordinates, log library size, log detected-gene count, and mitochondrial fraction form reference-standardized features *F*.

Standardizing log(1 + *Y*) gives *T*. Its rank-*r* SVD, with *r* = min {32, *P* −1, *n* – 1}, gives directions *V*, scores *U* = *TV*, and residuals *E* = *T* − *UV* ^⊤^. Ridge regressions with unpenalized intercepts predict *T, U*, and *E* from *F*, using penalties 3, 1.6, and 10. With *D* = *ÛV* ^⊤^ + 0.35*Ê*, predictions are

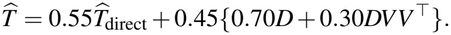

The direct predictor alone is used when fewer than two factors are available. Reference cells are shuffled with seed zero into four folds for *n* ≥160, three for 60 ≤ *n* < 160, and two otherwise. Regressions provide out-of-fold reference predictions and fold-averaged query predictions; transformations and protein directions are estimated before these regression folds.

In log-protein units, each protein is calibrated with slope 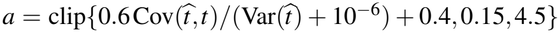 and intercept 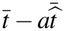, using out-of-fold predictions. Query predictions are centered by the calibrated reference-prediction mean, multiplied by 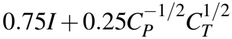, and recentered at the observed log-protein mean, where *C*_*P*_ and *C*_*T*_ are prediction and target covariances regularized by 10^−4^*I*. Log predictions are clipped to [−6, 12] and converted to nonnegative counts by max{0, exp(*t*) − 1}.

### 4. Spatial transcript prediction

#### Problem and reference aggregation

Let 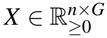 and 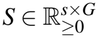 contain reference-cell and spatial-spot expression for the shared genes, and let 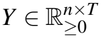 contain reference expression for target genes absent from the spatial panel. The method estimates 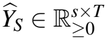 without using spatial target measurements. Inputs recognized as log-transformed are returned to the linear scale before normalization. Shared-gene libraries *l*_*i*_ = ∑_*g*_ *X*_*ig*_ and 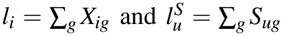 define *L*_*ig*_ = log(1 + 10^4^ *X*_*ig*_*/l*_*i*_) and 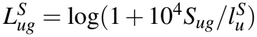. Reference dispersion is *d*_*g*_ = Var_*i*_(*L*_*ig*_)/(Mean_*i*_(*L*_*ig*_) + 0.25). Values are clipped to their 20th and 90th percentiles, square-root transformed, and normalized to mean one to obtain gene weights *w*_*g*_.

The weighted reference matrix *L* diag(*w*) is projected to 24 dimensions using a Gaussian matrix with entries of variance 1/24; when fewer shared genes are available, the weighted expression itself is retained. Mini-batch K-means, with random seed zero, one initialization, batches of 1,024 cells, and 12 iterations, partitions the reference into *K* = min(96, *n*) metacells. For metacell *k*, shared-gene and target counts are summed over its cells. If *l*_*k*_ = ∑_*i*∈*k,g*_ *X*_*ig*_, its shared profile is *M*_*kg*_ = log(1 + 10^4^ ∑_*i*∈*k*_ *X*_*ig*_*/l*_*k*_) and its target profile is *A*_*kt*_ = 10^4^ ∑_*i*∈*k*_ *Y*_*it*_*/l*_*k*_. Thus, the same shared-gene library defines both metacell scales.

#### Similarity mapping and expression transfer

Weighted spatial and metacell expression vectors are centered across genes:

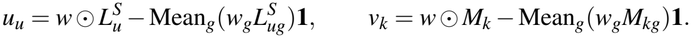

Their cosine similarity is 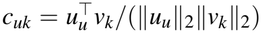, with zero-norm vectors assigned zero similarity. The mapping and raw-scale target prediction are

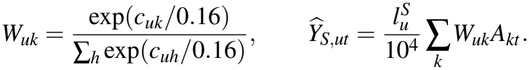

The mapping is nonnegative and sums to one for each spot, allowing each target profile to borrow expression from transcriptionally similar reference metacells. Spatial coordinates and external priors are not used in this formulation.

### 5. Spatial clustering

#### Expression and spatial representations

Inputs are a count matrix 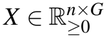, spatial coordinates *r*_*i*_, and the benchmark-specified number of clusters *K*. Counts are normalized to 10,000 per observation and log-transformed. For gene *g*, the selection score is 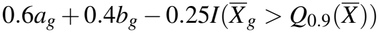, where *a*_*g*_ is the median/MAD-standardized value of 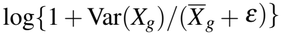 and *b*_*g*_ is the similarly standardized variance of log expression. Up to 3,000 highest-scoring genes are standardized and clipped at 10 before PCA. The initial dimension is clip(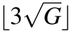, 8, 50); for fewer than 500 selected genes it is clip(max {8, ⌊*G/*5 ⌋}, 6, min {30, *G* −1}). This dimension is increased to at least min(4*K*, 30) and bounded by the number of observations. PCA coordinates are normalized to unit row norm to obtain *F*.

A coordinate-nearest-neighbor graph uses *k* = min {max(6,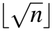), max(6, *n* −1)} neighbors per observation. Directed edges have weight exp {−∥*r*_*i*_ −*r* _*j*_∥^2^/(2*σ*^2^)}, where *σ* is the median across observations of the distance to neighbor rank min {*k*, max(2, ⌊*k/*2 ⌋+ 1)}, excluding self-neighbors. Averaging the directed graph and its transpose gives the symmetric adjacency *W*, with zero diagonal. Let *D* contain its row sums and *P* = *D*^−1^*W*. The final expression representation is

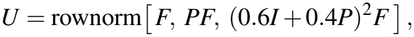

where rownorm divides each row by its Euclidean norm. The three blocks represent local expression, immediate-neighbor expression, and a broader spatial neighborhood.

#### Spatially regularized partitioning

Four K-means solutions, each using ten initializations, seed spatial refinement. Given labels *z*_*i*_ and centroids *µ*_*c*_ in *U*, each iteration updates

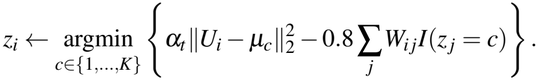

Centroids are recomputed after label assignment, *α*_*t*_ starts at one and decreases by a factor of 0.95 to a minimum of 0.7, and refinement stops after 12 iterations or unchanged assignments. Empty clusters are restored using observations farthest from their nearest centroid. Connected components smaller than max {3, ⌊0.005*n*⌋} are reassigned to the most frequent neighboring label. Among candidates retaining *K* clusters, selection maximizes the negative sum of within-cluster mean squared deviations plus 0.5 times the sum, over clusters, of internal edge weight divided by incident edge weight. If necessary, a Leiden resolution^91^ search between 0.05 and 3 uses a graph combining expression and spatial connectivities with weights 0.55 and 0.45; K-means supplies the final fixed-*K* fallback. No annotated evaluation labels enter representation construction or clustering.

### 6. Bulk RNA cell-type deconvolution

#### Reference signatures

Inputs comprise bulk counts 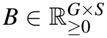, annotated reference-cell counts 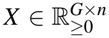, and, when supplied, cell-type mRNA-content factors *a* _*c*_. At least 100 shared genes are required. Reference cells are normalized to one million counts and log-transformed; *µ*_*gc*_ and *v*_*gc*_ denote the mean and variance for gene *g* in cell type *c*, and *n*_*c*_ is the number of reference cells of that type. Let *v*_*g*_ = median_*c*_ *v*_*gc*_ + 10^−8^, *b*_*g*_ = Var_*c*_ *µ*_*gc*_ + 10^−8^, and *d*_*g*_ be the fraction of cell types for which *µ*_*gc*_ exceeds that type’s 60th percentile across genes. The global selection score is

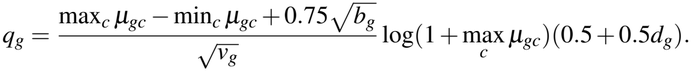

For each of *C* cell types, up to max {30, min(*G*, ⌈2000*/C*⌉ + 10)} genes are selected using positive type-versus-other-type mean contrast divided by 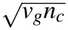. Their union is supplemented from the global ranking and, if necessary, truncated by *q*_*g*_ to at most 2,000 genes.

Content factors are normalized to geometric mean one, or set to one when absent. Define 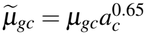 and

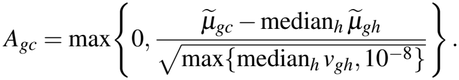

All-zero signature rows receive a small positive offset. Gene weights start from Var_*c*_ {log(1 + *A*_*gc*_ + 10^−8^)} / max(*v*_*g*_, 10^−8^), are clipped to their 10th and 90th percentiles, square-root transformed relative to their median, and clipped to [0.25, 4].

#### Composition candidates and model averaging

For each bulk sample *b*, let *b*^CPM^ = 10^6^*b/* ∑_*g*_ *b*_*g*_. Nonnegative least squares minimizes 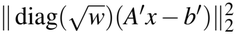 subject to *x* ≥ 0; the solution is then normalized to sum to one. Five choices of (*A*′, *b*′) are used: (*A, b*); (*A*, log(1 + *b*)); (log(1 + *A*), log(1 + *b*^CPM^)); within-column ranks of *A* and ranks of *b* scaled to [0, 1], using uniform gene weights; and (*A, z* −min_*g*_ *z*_*g*_), where *z* is the median/MAD-standardized vector log(1 + *b*). Five further candidates replace each proportion vector *p*_*k*_ by 0.9*p*_*k*_ + 0.1**1***/C*. Every candidate is scored against the original selected bulk counts using

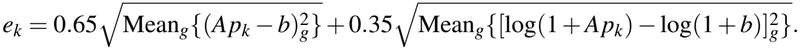

Weights *ω*_*k*_ ∝ exp {−(*e*_*k*_ −min_*h*_ *e*_*h*_)/(2 median_*h*_ *e*_*h*_ + 10^−8^)} are normalized across candidates. The final estimate is the normalized nonnegative vector ∑_*k*_ *ω*_*k*_ *p*_*k*_. The output is one cell-type composition per bulk sample; no bulk cell-type labels are used for fitting.

### 7. RNA-to-ATAC prediction

#### Inputs and latent representations

Let 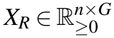 and 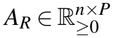 be paired reference RNA and ATAC measurements, and let 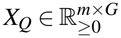 be query RNA. The objective is to predict query accessibility at the *P* reference peaks. RNA libraries are normalized to 10,000 counts and log-transformed. A global truncated SVD is fitted to the pooled reference and query RNA and retains at most 48 coordinates. A second SVD retains at most 24 coordinates from the *h* = min {*G*, max {512, min(2500, ⌊*G/*2 ⌋)}} genes with highest raw reference-count variance. The RNA representation concatenates the global coordinates and 0.75 times the variable-gene coordinates. SVD dimensions are bounded by the number of reference cells and available features, and random seed zero is used. Reference accessibility is transformed as *T* = log(1 + *A*_*R*_) and centered by peak; a target SVD provides directions *V* and at most 48 factor coordinates 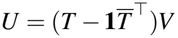.

#### Prediction and reconstruction

For query representation *f*, three nearest-neighbor regressors estimate *U* from the reference RNA representations using *k* ∈ {15, 25, 40}, capped at *n*. Each prediction is the inverse-Euclidean-distance weighted mean of the corresponding factor vectors; exact matches receive all weight when present. These three predictions are averaged to give *u*_NN_(*f*). A ridge predictor with an unpenalized intercept minimizes 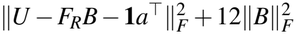 and gives *u*_ridge_(*f*) = *f B* + *a*. The final factor vector and predicted accessibility are

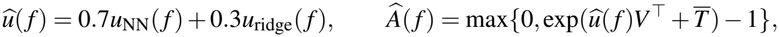

where the exponential and nonnegativity constraint act elementwise. The nearest-neighbor branch transfers local cell-state relationships, while ridge regression supplies a regularized global mapping. Query ATAC values are excluded from all fitting and representation steps.

### 8. Spatially variable gene detection

### Spatial operator and expression

Inputs are gene expression *X* ∈ R^*n*×*G*^ and observation coordinates *r*_*i*_. The method returns a ranking of genes with spatially structured expression. A directed eight-nearest-neighbor graph is constructed in Euclidean coordinate space. An undirected binary adjacency matrix *W* includes an edge when either directed neighbor relation is present and has zero diagonal. With *D*_*ii*_ = ∑ _*j*_ *W*_*i j*_, the symmetric normalized spatial operator is *S* = *D*^−1/2^*WD*^−1/2^. Expression is taken from the supplied count layer when available, otherwise the raw-count layer, and log-transformed as log(1 + *X*); already normalized expression supplied without either count layer is retained on its existing scale.

### Gene score

Let 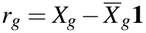 be the centered expression vector for gene *g*. The method computes one-step and two-step graph statistics

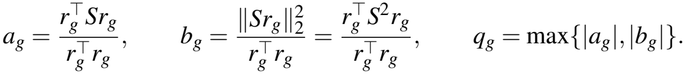

The first statistic measures agreement between neighboring expression deviations; the second measures the persistence of variation after propagation through the spatial graph. Genes with 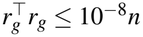 receive zero. Genes are ranked by decreasing *q*_*g*_. These scores are ranking statistics rather than calibrated *P* values.

## 9. RNA-ATAC integration

### Inputs and modality representations

The inputs are paired RNA counts 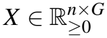, ATAC counts 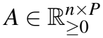, and batch labels *b*_*i*_. The objective is a common cell representation for joint analysis across batches. RNA counts are normalized to 10,000 per cell, log-transformed, and reduced by truncated SVD. For an input with *p* columns, the requested dimension is min {30, max {8, min(25, *p* −1)}}, bounded by the available cells and features. Coordinates are standardized globally and within batch, adjusted by Harmony^92^ when available, and standardized again to give *R*. ATAC peak columns are deterministically assigned to 256 bins by the SplitMix64 finalizer applied to their column indices with the supplied random seed, and counts are summed within bins. For pooled counts *C*, the transformed matrix is *T*_*ih*_ = log {1 + (*C*_*ih*_/ ∑ _*j*_ *C*_*i j*_) log(1 + *n/*df_*h*_)}, where df_*h*_ is the number of cells with nonzero counts in bin *h*. Truncated SVD with the same dimension rule gives ATAC coordinates, which are standardized globally. Let 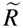 and *Ã* denote row-normalized RNA and ATAC coordinates.

### Cross-modality alignment

Both row-normalized representations are centered within batch, giving *R*_*c*_ and *A*_*c*_. The ridge alignment is

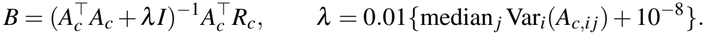

Batch-specific RNA means are added to *A*_*c*_*B*, and the difference from 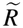 is standardized by coordinate to give a residual representation *E*. The method concatenates [*R*, 0.5*E*], retains its first *d* = min {30, ⌊ (*d*_*R*_ + *d*_*E*_)/2 ⌋}coordinates, and applies Harmony and within-batch standardization again.

### Batch-balanced neighborhood diffusion

For each cell, candidate neighbors are the highest-cosine-similarity cells in a set of up to 60, calculated from row-normalized coordinates. Twenty neighbors are selected with a per-batch quota of ⌈20*/B*⌉, where *B* is the number of batches; any unfilled positions are taken from the remaining candidates in similarity order. Nonnegative similarities are normalized to weights *w*_*i j*_ on the selected neighbors. If *Z* is the representation before diffusion and 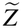 its row-normalized counterpart, the update is

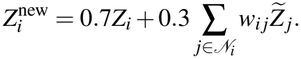

The result is standardized globally and within batch and returned as the integrated cell representation. Cell-type annotations are not used in the representation or neighborhood selection.

## 10. RNA-protein integration

### Observations and latent variables

Inputs are paired RNA counts 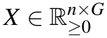, protein counts 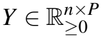 and batch labels *b*_*i*_. Up to 3,000 variable RNA genes are selected with a batch-aware Seurat-v3 criterion. RNA encoder inputs are library-normalized to 10,000, log-transformed, and standardized by gene. Protein encoder inputs are log(1 + *Y*), centered across proteins within each cell and then standardized by protein. Raw counts for the selected RNA genes and their library sizes *l*_*i*_ are retained for the likelihood. Separate RNA and protein encoders each have two 448-unit hidden layers with layer normalization, GELU activations, and dropout 0.12. A two-layer network maps the one-hot batch label to 32 coordinates. Concatenated modality and batch features pass through hidden layers of sizes 896 and 448 to parameterize

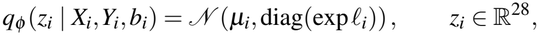

where ℓ_*i*_ is clipped to [−6, 4]. The prior is *N* (0, *I*).

### Likelihood and optimization

RNA and protein decoders each receive the sampled latent vector and the one-hot batch label and use two 448-unit hidden layers with layer normalization and GELU; the first hidden layer has dropout 0.10. If 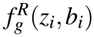 is an RNA decoder output, the negative-binomial mean is 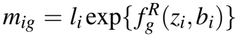, with gene-specific inverse dispersion *θ*_*g*_ = softplus(*η*_*g*_) + 10^−4^. Protein decoder outputs reconstruct the transformed protein matrix 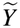. At epoch *t*, the objective is

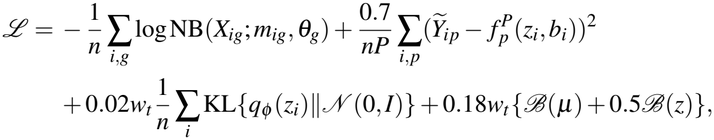

where *w*_*t*_ = min {(*t* + 1)/40, 1}. For latent values *U, B*(*U*) is the mean squared distance between batch-specific mean vectors and their unweighted mean across batches represented by at least two cells in the minibatch. Thus, the objective combines RNA count reconstruction, protein reconstruction, a gradually introduced latent prior, and batch-mean alignment.

Each epoch oversamples smaller batches to the size of the largest batch before forming minibatches of 384 cells. AdamW^94^ uses learning rate 7 × 10^−4^, weight decay 10^−4^, and gradient norm clipping at five. Optimization runs for at most 160 epochs and stops after 24 epochs without a training-objective improvement of at least 10^−6^; the parameters with the lowest training objective are retained. The integrated representation is the posterior mean *µ*_*i*_ for every cell. This is the only developed method in the nine-task benchmark that uses a GPU.

## 11. Spatial cell-type deconvolution

### Reference profiles and weights

Let 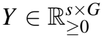 be spatial counts and 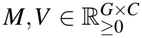 be cell-type expression means and variances from the single-cell reference, restricted to shared genes. The objective is a composition matrix *W* ≥ 0 with ∑_*c*_ *W*_*uc*_ = 1, using *ε* = 10^−9^ for numerical stabilization. Reference profiles are *X*_*gc*_ = *M*_*gc*_/ ∑_*h*_ *M*_*hc*_, spot depths are *l*_*u*_ = ∑_*g*_ *Y*_*ug*_, and 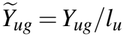. Relative reference support is *t*_*c*_ = ∑_*g*_ *M*_*gc*_/ Mean_*h*_ ∑_*g*_ *M*_*gh*_; rarity factors *r*_*c*_ = *t*_*c*_^−1/2^ are clipped to their 10th and 90th percentiles and normalized to mean one. For each gene, a variance factor 1/(Mean_*c*_ *V*_*gc*_ + 10^−6^) is clipped to [10^−6^, 10^6^], a marker factor is 1 + clip{log(1 + *X*_*g*,(1)_/(*X*_*g*,(2)_ + *ε*)), 0, 10}, and an entropy factor is 1 + 8(1 − *H*_*g*_/ log*C*). Here *X*_*g*,(1)_ and *X*_*g*,(2)_ are its largest two reference values, and *H*_*g*_ is the entropy of *X*_*gc*_/ ∑_*h*_ *X*_*gh*_ across types. Their product with 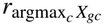 is clipped to [10^−8^, 10^8^] and normalized to mean one to give *w*_*g*_.

Spot-specific support is 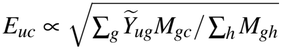, normalized across cell types. The multiplicative factor *B*_*uc*_ = 1 + 0.75*E*_*uc*_*r*_*c*_ is normalized to mean one across types. Depth-dependent smoothing is *α*_*u*_ = *C*^−1^(*l*_*u*_/ median_*v*_ *l*_*v*_)^0.6^, clipped to [0.05*/C*, 20*/C*].

### Initialization and iterative fitting

Three initial compositions are constructed: a nonnegative factorization using 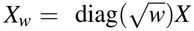 and 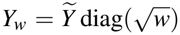 a softmax of 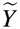 diag(*w*) log *X* with temperature 0.55; and the nonnegative projection (*Y* diag(*w*))*X*. For the factorization, columns of *X*_*w*_ are normalized, the initial composition is proportional to *Y*_*w*_*X*_*w*_, and each multiplicative update is 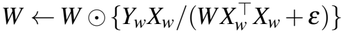 followed by row normalization. Up to 30 updates are used, stopping when the largest composition change is below 10^−6^. Each initial composition is row-normalized, raised to power 1.3, multiplied by *B*, and renormalized; for the factorization this transformation precedes its multiplicative updates. All three initializations then receive ten composition updates with gene factors fixed at one.

Starting with *d*_*g*_ = 1, the main fitting stage alternates

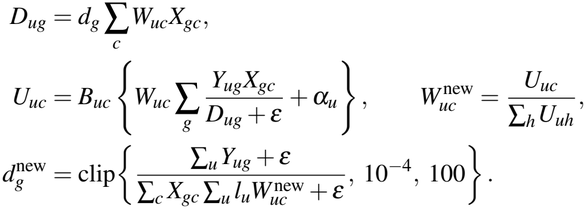

Iterations stop after 120 updates, a maximum composition change below 10^−4^, or that change divided by the mean composition below 10^−5^. The three fitted solutions are scored by ∑_*u,g*_ *Y*_*ug*_ log *p*_*ug*_/ ∑_*u,g*_ *Y*_*ug*_, where *p*_*ug*_ ∝ *d*_*g*_ ∑_*c*_ *W*_*uc*_*X*_*gc*_ is normalized across genes; the highest-scoring solution is retained.

### Final composition adjustment

Reference-support factors 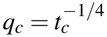 are normalized to mean one. Let *h*_*u*_ be the entropy of the composition *W*_*u*_ divided by log*C*, and let the relative depth *v*_*u*_ = *l*_*u*_/ median_*v*_ *l*_*v*_ be clipped to [0.25, 4]. Define

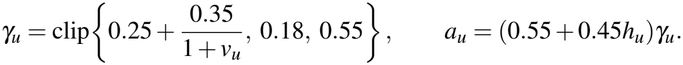

An adjusted composition is 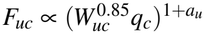, normalized across cell types. The output is the row-normalized mixture 0.7*W* + 0.3*F*.

## 12. TusoSWING prediction algorithm

### Interaction representation and supervised problem

Let (*p*_*i*_, *m*_*i*_, *y*_*i*_) denote a source peptide, its MHC sequence, and a binary binding label, with *y*_*i*_ = 1 indicating a positive interaction. TusoSWING retains SWING’s biochemical interaction language and Doc2Vec representation^32,58^. Sliding a peptide across the MHC representation produces rounded amino-acid polarity differences, which are encoded as overlapping seven-symbol interaction words. Distributed-bag-of-words Doc2Vec embeds these documents into *x*_*i*_ ∈ R^*d*^, using dimensions *d* = 583, 146, and 74 for Class I, Class II, and Mixed contexts, respectively. The corresponding window sizes are 11, 12, and 12; initial learning rates are 0.0234914, 0.0388703, and 0.0388703; and fitting uses 13, 13, and 10 epochs, with minimum word count one. Representation learning includes labeled source sequences and unlabeled query sequences. The supervised problem is to estimate Pr(*y* = 1 | *x*) using source labels only and apply it to query embeddings. The following three components replace SWING’s supervised predictor while retaining its interaction representation.

### Class-relevant latent projection

Within each fitted branch, an uncentered truncated SVD of the branch’s *N* × *d* interaction matrix estimates directions *V* ∈R ^*d*×*q*^, where *q* = min {60, *d* − 1, *N* −1}. The branch uses randomized SVD with five power iterations and the prescribed random seed. Let *Z* = *XV*, let *n*_*c*_ be the number of fitting observations with label *c*, and let *µ*_*c j*_ and 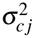 be their mean and variance in coordinate *j*. With *µ*_*j*_ the overall mean, define

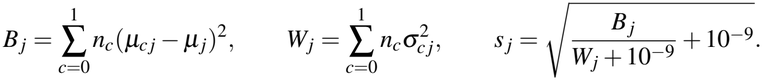

The scale *s* _*j*_ is divided by its median plus 10^−9^ and clipped to [0.1, 10]. The classifier receives *Z* diag(*s*). The SVD directions therefore summarize interaction-vector variation, while supervised scaling emphasizes coordinates with greater class separation relative to within-class variation. Both are re-estimated within every auxiliary and final classifier branch.

### Robust weighting of source interactions

Auxiliary stratified cross-fitting produces an out-of-fold probability 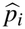 for the observed label of each source interaction. Three folds are used when the smaller class contains at least 50 observations and two folds when it contains 5-49; reweighting is omitted when fewer than 50 total observations or fewer than five observations in the smaller class are available. Each auxiliary classifier uses the same latent pipeline with one-quarter of the final tree count, bounded below by 30 trees, and tree depth capped at five. Define 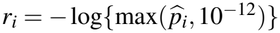 and let *δ* be the 90th percentile of the residuals. The source weight is

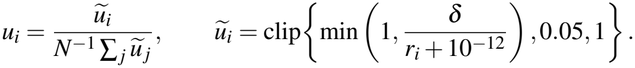

Thus, interactions in the highest-loss tail have reduced influence without being removed. These auxiliary models are discarded after calculating the weights, which are reused for fitting the final branches.

### Regularized boosted classifiers

Each branch fits an XGBoost classifier^59^ to its transformed source embeddings. If *f* (*x*) is the additive tree score and *p*(*x*) = {1 + exp[− *f* (*x*)]}^−1^, the weighted classification objective is

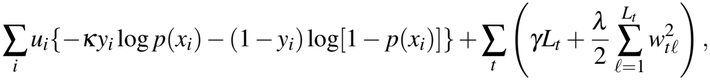

where *L*_*t*_ and *w*_*tl*_ are the number of leaves and leaf scores in tree *t*. The positive-label multiplier is *κ* = min(*n*_0_, *n*_1_)/ max(*n*_0_, *n*_1_), following the fixed classifier specification. Learning rate is 0.20; effective tree counts are 1,090, 1,114, and 818 for the Class I, Class II, and Mixed contexts, with maximum depths six, seven, and seven. Histogram-based tree fitting uses row and feature subsampling of 0.9, minimum child weight two, *λ* = 1.5, and *γ* = 0.1. These settings result from reducing the original context-specific learning rate and increasing its tree count proportionally, together with the stated capacity and regularization bounds.

### Calibration and final score

Source interactions are partitioned into three stratified folds. For each fold, the latent projection and weighted boosted classifier are fitted on the other two folds. A sigmoid *g*_*k*_(*p*) = {1 + exp[− (*a*_*k*_ *p* + *b*_*k*_)]}^−1^ is fitted to the classifier probabilities and labels in the held-out fold. The reported binding score is the ensemble average

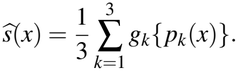

For smaller source cohorts, the same class-count rule used above reduces calibration to two folds; with fewer than five observations in the smaller class, the classifier is fitted directly without fold calibration. Projection, supervised weighting, tree fitting, and calibration use only source-population labels. The development-selected algorithm is refitted from scratch on the prescribed source data for each transfer context.

## 13. TusoE2G method

### Prediction problem and inputs

TusoE2G assigns a regulatory-linking score to a candidate pair consisting of a single-nucleotide variant *v* and a gene *g*. A larger score indicates a higher priority for experimentally supported regulation of *g* by the element containing *v*. The inputs are the candidate pairs, their genomic coordinates and gene annotations, the 32 published pgBoost predictors, and 36 auxiliary data files underlying ENCODE-rE2G (Fig. 4a,b). The original pgBoost framework combines single-cell multiome linking scores with genomic distance and fits its classifier using fine-mapped eQTL labels^30^; TusoE2G retains that eQTL-supervised linking problem while expanding the representation and prediction architecture. CRISPR and GWAS benchmarks provide complementary evaluation sets. Development used even-chromosome eQTL and CRISPR results, while the main evaluation reports odd-chromosome eQTL and CRISPR results and all-chromosome GWAS results. The prediction unit is a variant-gene pair, rather than an entire regulatory interval.

### Feature representation

For a pair (*v, g*), let *x*^PG^(*v, g*) ∈ R^32^ denote the original pgBoost predictors. The final representation is

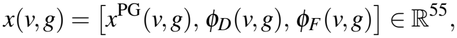

where *ϕ*_*D*_ ∈ R^12^ contains engineered distance-related predictors and *ϕ*_*F*_ ∈ R^11^ contains engineered functional predictors. The added features summarize proximity to alternative transcript start sites and other gene landmarks, promoter context, chromatin-contact support, activity-by-contact annotations, conservation, and sequence composition.

### Ensemble prediction

The documented final ensemble contains three boosted-tree probability predictors *p*_1_, *p*_2_, *p*_3_ and four L2-regularized logistic-regression probability predictors *q*_1_, …, *q*_4_. Its two summaries are

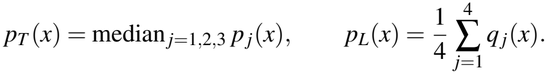

The reported 70:30 logit-space combination corresponds to

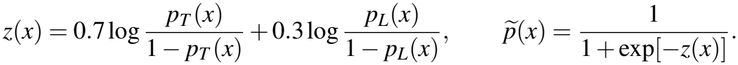

The tree component models nonlinear feature interactions, while the logistic component supplies a regularized additive contribution. In each logistic member, a coefficient vector and intercept are fitted by minimizing binary cross-entropy with an L2 coefficient penalty; its feature subset and regularization strength are member-specific implementation details.

### Chromosome-separated fitting

Let *c*(*v*) be the chromosome containing *v*, and let *D* denote the labeled eQTL fitting set. For each chromosome *c*, construct *D*_−*c*_ = {(*v, g, y*) ∈ *D* : *c*(*v*) ≠ *c*}, fit all ensemble members from scratch on *D*_−*c*_, and score the candidate pairs on chromosome *c*. Concatenating these predictions gives one leave-one-chromosome-out score per candidate pair, following the pgBoost evaluation design^30^. Odd- and even-chromosome displays are subsets of this prediction collection, rather than separate fits restricted to one parity. The method-development process modifies the feature construction and modeling procedure; fitted coefficients and trees are not carried from one candidate method to the next.

#### Enrichment evaluation and summary improvements

For a benchmark and minimum-distance cutoff *d*, let *C*_*d*_ be its eligible candidate pairs and *T*_*d*_ ⊆ *C*_*d*_ its positive reference pairs. At score threshold *t*, let *P*_*d*_(*t*) = {*i* ∈ *C*_*d*_ : *s*_*i*_ ≥ *t*}. Recall and enrichment are

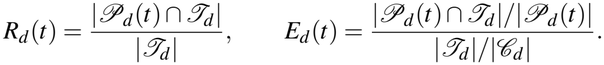

Thus, enrichment compares the fraction of supported links above a score threshold with their frequency among eligible candidate pairs^30^. Distance filtering precedes metric calculation. AUERC emphasizes lower recall through weight 1 − *R* over the recall interval 0.01-1. The alternate endpoint in Supp. Fig. 18 averages enrichment over a common recall interval ending at the maximum recall attained by ENCODE-rE2G. For comparator *m*, the mean percentage improvement in Table 1 is

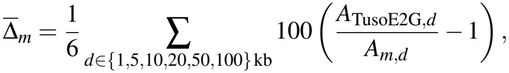

where *A*_*m,d*_ denotes AUERC in the indicated chromosome population.

### 14. TusoVEP method

#### Problem, inputs, and notation

TusoVEP learns a task-specific refinement of the variant-effect scores released with AlphaGenome^29^. For benchmark *b*, write the input table as 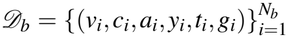, where *v*_*i*_ contains the GRCh38 position and reference/alternate alleles, *c*_*i*_ is its chromosome, *a*_*i*_ is the published scalar AlphaGenome score, and *y*_*i*_ is the measured outcome when available. Tissue *t*_*i*_ and gene *g*_*i*_ are included for the applicable benchmarks. Rows may represent variants, variant-gene-tissue records, or variant-polyadenylation-site records. Let *L*_*b*_ be the indices with observed outcomes and *M*_*b*_(*y, s*) the benchmark metric in Supp. Table 8. The objective is to construct predictions *s*_*i*_ that improve *M*_*b*_ while excluding chromosome *c*_*i*_ from fitting the prediction rule used for row *i*. AlphaGenome scores and modality components are used as released; the sequence model is not retrained or rerun. The archived package contains 19 benchmark tables with 3,995,043 input-score records and 448,004 labeled records.

#### External annotations and variant descriptors

The reference-allele footprint is *I*_*i*_ = [*p*_*i*_, *p*_*i*_ + *ℓ*_*i*_), where *p*_*i*_ is the stored one-based position minus one and *ℓ*_*i*_ is the reference-allele length. For each conservation track *z* ∈ {phyloP, phastCons}, the method computes

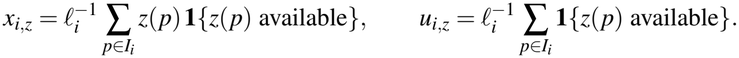

The tracks are the UCSC GRCh38 100-way vertebrate annotations^73,74^. Uncovered positions contribute zero to the interval mean, and the coverage fraction distinguishes partial support. Other descriptors encode reference-allele length, alternate-allele length, an indicator that both lengths equal one, and its complement. The supplied population-frequency extractor queries UCSC dbSNP155 Common^95^ at the variant position and retains the maximum returned frequency, *f*_*i*_, together with log_10_(max {*f*_*i*_, 10^−6^}) and an indicator for absence from that source. Unmatched frequency values remain missing until model-specific imputation; the logarithmic absence sentinel is −6. Feature names, availability, and model use are enumerated in Supp. Table 9.

#### Context features

For the four tissue-aggregated endpoints, define *V*_*i*_ = {*j* : *v* _*j*_ = *v*_*i*_} using chromosome, position, and both alleles. TusoVEP computes the maximum, minimum, mean, sample standard deviation, and count of {*a*_*j*_ : *j* ∈ *V*_*i*_}, the within-set rank (rank(*a*_*i*_) − 1)/(|*V*_*i*_| − 1), and the centered score 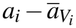. A singleton has standard deviation zero and rank 0.5. Gene-level inputs analogously contain the maximum, mean, sample standard deviation, count, and normalized rank over rows with the same gene identifier. The tissue count records rows, not necessarily distinct tissue names. For neighborhood features, unique variants are grouped by chromosome and

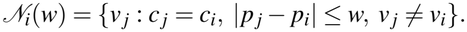

The neighborhood vector contains the mean, maximum, minimum, and count of neighboring scores, together with *a*_*i*_ minus the neighborhood mean. For tissue-aggregated tasks, the score assigned to a neighboring unique variant is its maximum across tissue records. An empty neighborhood has count zero and missing score summaries. The default radius is 400 bp, replaced by 200 bp for ClinVar missense, 800 bp for MFASS^96^, and 100 bp for dsQTL causality. The Pearson route also constructs 500- and 1,000-bp neighborhoods, using their means, maxima, and counts, and includes |*a*_*i*_|, sign(*a*_*i*_), and 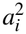. MFASS additionally supplies its three published splicing-score components; paQTL supplies distance to the polyadenylation site. In total, 42 features are used by at least one learner.

#### Outer and inner chromosome groups

The outer split keeps all records from each chromosome together. Chromosomes are sorted by decreasing total record count and assigned sequentially to the least-populated of five folds; seed 0 resolves the initial ordering. Let *C*_*k*_ be the chromosomes in outer fold *k* and *T*_*k*_ = {*i* ∈ *L*_*b*_ : *c*_*i*_ ∉ *C*_*k*_} the labeled fitting indices. Within those outer-fitting chromosomes, a seeded permutation is assigned round-robin to five inner groups, omitting empty groups. Inner predictions for a row are always generated without fitting on its chromosome. For a candidate recipe *h*, its selection score is

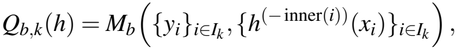

where *I*_*k*_ ⊆ *T*_*k*_ contains the rows with usable inner predictions. The selected recipe is refitted on all *T*_*k*_ before predicting *C*_*k*_. Three runs, with learner/inner-fold seeds 0, 1, and 2, use the same outer partition, and their predictions are averaged. This adopts the chromosome-separation principle of AlphaGenome’s supervised evaluation^29^; TusoVEP uses the grouped outer/inner procedure just specified, rather than AlphaGenome’s fixed fitting, development, and evaluation chromosome sets. Odd- and even-chromosome plots select subsets of the resulting out-of-fold predictions.

#### Residual route for ranking metrics

For AUPRC, AUROC, matched paQTL AUPRC, and Spearman correlation, the model learns the residual *r*_*i*_ = *y*_*i*_ − *a*_*i*_. A tree regressor *f* is fitted to squared residual error, and the prediction is

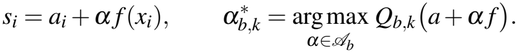

The residual-weight grid is

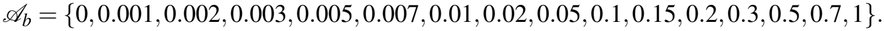

It is restricted by task-specific caps. The effective maximum is 0.15 for sQTL and paQTL causality, 0.01 for eQTL direction and size, 0.3 for eQTL causality, 0.5 for MFASS, and 1 for the remaining tasks. Ties retain the first grid value. Missing residual-route features are replaced by −10^9^. XGBoost^59^ uses 200 trees, a squared-error objective, at most 63 leaves, loss-guided growth, learning rate 0.02, minimum child weight 100, L2 penalty 1, row and column subsampling 0.8, and histogram-based tree construction. ExtraTrees^97^ replaces XGBoost for eQTL size, MFASS, bQTL causality, and dsQTL causality, using 300 trees, minimum leaf size 20, square-root feature sampling, and no bootstrap; bQTL causality instead uses 500 trees and minimum leaf size 50. Inner or outer fitting requires at least 500 labeled rows. An outer fold with insufficient rows retains *a*_*i*_; if no inner fold is usable, the residual weight defaults to 0.005.

#### Model selection for Pearson metrics

Pearson and absolute-Pearson endpoints use a 20-column vector comprising the AlphaGenome score, two conservation scores, three frequency features, five task-radius neighborhood summaries, three summaries at each larger radius, and the three score transformations. Missing entries are replaced by zero without feature standardization. Four candidate predictor families are compared: the identity *a*_*i*_; nondecreasing isotonic regression fitted to (*a*_*i*_, *y*_*i*_) with clipped extrapolation; ridge regression; and LightGBM^75^. Ridge solves

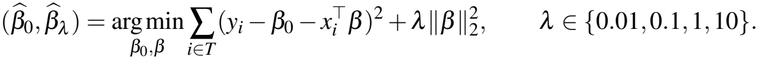

For ridge and LightGBM, predictions are combined with AlphaGenome as *a* + *w*(*h* − *a*), with

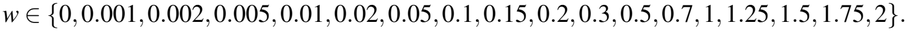

LightGBM uses a Huber objective; leaf counts in {5, 7, 15, 31, 63, 127}; minimum child sizes in {5, 10, 25, 50, 100, 200, 500}; and tree-count/learning-rate pairs (100, 0.05), (150, 0.035), (200, 0.025), and (75, 0.075). L1 and L2 penalties are 0.1, row and feature subsampling are 0.8, and bagging is performed every iteration. Inner cross-validation first selects the ridge configuration and the LightGBM configuration. It then compares those two predictions with the identity and isotonic predictions, and with all six pairwise combinations at weights 0.3, 0.5, and 0.7. Thus both the prediction family and its mixing weight can differ by task and outer fold. Only the selected member or pair is refitted on *T*_*k*_. This route requires 30 labeled fitting rows and at least three usable inner-scoring rows; an unfit outer fold retains the AlphaGenome prediction.

#### Output and benchmark metrics

For a record in outer fold *k*, the returned score is 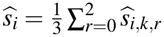. AUPRC is implemented as average precision; other metrics are AUROC, Spearman correlation, Pearson correlation, and absolute Pearson correlation as specified in Supp. Table 8. Tissue-aggregated endpoints use 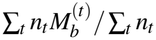 over tissues with at least two usable records and a finite metric. For paQTL, positive and negative records are paired within the same polyadenylation index; one pair per index is sampled with seed 0, and average precision is evaluated on the resulting balanced collection. The polyadenylation index is an evaluation-matching key and is not a model input. The feature blocks, routing rule, neighborhood radii, and residual-weight caps were selected during method development; nested cross-validation describes subsequent chromosome-separated fitting and model selection for this fixed framework. The full prediction-row counts, labeled-record counts, dataset identities, and final main-evaluation counts are provided in Supp. Table 8.

### 15. TusoMissense contextual fusion of protein and genomic evidence

#### Prediction problem and notation

TusoMissense assigns a continuous score to an amino-acid substitution or a combination of substitutions by integrating complementary protein and genomic measurements. The clinical application ranks missense variants for pathogenicity, whereas the deep mutational scanning (DMS) application ranks variants within an experimental assay for agreement with measured functional effects. Let *X* ∈ ℝ^*N*×*p*^ be a prepared variant-by-feature matrix, *g*(*i*) the gene or assay containing variant *i*, and *k*_*i*_ ≥ 1 its number of amino-acid substitutions. The clinical application has *p* = 12, groups variants by gene and sets *k*_*i*_ = 1; DMS has *p* = 10, groups variants by assay and uses the observed substitution count. The inputs to the fusion procedure are *X, g* and *k*. Clinical labels, experimental DMS outcomes and comparator predictions are used only in evaluation. The rule estimates its weights from the feature relationships in the supplied reference collection, without fitting a regression to variant-effect outcomes.

#### Protein, evolutionary, structural and transcript inputs

The clinical tracks comprise ESM2-15B^57^, ESM2-3B^57^, ESMC-600M^98^, ESMC-6B^98^, the mean of five ESM1v^77^ models, ProSST^78^, a structural-contact feature, three phyloP conservation summaries, exon-edge proximity and a codon-context mutability feature. The conservation summaries are the value at the variant nucleotide, the mean across the mapped codon and the maximum available codon-base value. Exon proximity is − log_10_(*d* + 1), where *d* is the distance from the mapped codon’s middle coding base to the nearest annotated exon edge. For the mutability feature, the coding sequence is used to enumerate single-nucleotide changes compatible with the amino-acid substitution. The feature is the largest assigned weight among these changes: 1.0 for a CpG transition, 0.4 for another transition and 0.1 for a transversion. This feature represents mutational context rather than a direct measurement of protein damage. The DMS tracks comprise weighted alignment conservation, ESM2-15B, SaProt^99^, ProSST, ESM-IF1^100^, the five-model ESM1v mean, relative solvent accessibility, structural contacts and changes in fixed helix and sheet propensities. The complete track identities and their preparation are given in Supp. Table 11. Protein-model parameters, alignments, structures and transcript mappings are upstream feature generators; the fusion procedure does not fine-tune those models.

#### Feature preparation and the reference collection

Let *A*_*i j*_ denote a raw feature before application-specific preparation. Clinical features are normalized separately within gene:

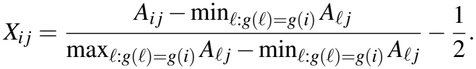

A zero-range feature or an unavailable value is assigned zero. For ordinary DMS substitution-preference tracks, the raw value of a multi-substitution variant is the sum of its constituent single-substitution values when all required values are available. These composed scores are standardized within the assay using the mean and sample standard deviation of the historical preparation collection. Relative solvent accessibility and contact counts are site-level tracks: their unavailable multi-substitution entries become zero. Helix and sheet features retain the unstandardized sums of mutant-minus-wild-type propensity differences. The final scorer retains these prepared scales and replaces nonfinite entries by zero; it does not apply an additional common standardization.

#### Selecting the observations that determine the geometry

Write *I*_*g*_ = {*i* : *g*(*i*) = *g*} and *n*_*g*_ = |*I*_*g*_|. For each group, choose

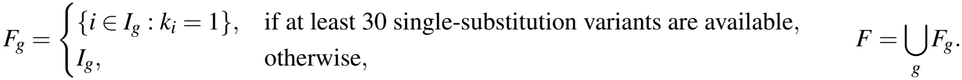

Local feature relationships are estimated on *F*_*g*_, and global relationships on *F*. This makes the dominant feature relationships in DMS reflect single substitutions when these are sufficiently represented, while still producing scores for every multi-substitution variant. All clinical variants have one substitution, so this selection leaves the clinical fitting collection unchanged. The number *n*_*g*_ used for shrinkage below is the size of the complete group, not the number of selected single substitutions.

#### Consensus direction and feature weights

For any selected collection *S* with at least two rows, form the Pearson feature-correlation matrix *C*^(*S*)^. Correlations involving a constant feature are set to zero off the diagonal, and all diagonal entries are one. Let *v*^(*S*)^ be a unit eigenvector associated with its largest eigenvalue and define

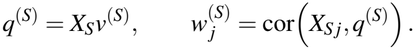

Thus, the eigendirection is obtained from correlations, but its projection uses the prepared feature values and their retained scales. A feature receives a large positive weight when it agrees with the dominant consensus and a negative weight when it varies in the opposite direction. Its weight is zero when the feature or the projection has standard deviation at most 10^−12^. The eigenvector sign is chosen to make the sum of its loadings nonnegative. When that sum is within 10^−12^ of zero, the global consensus direction determines the local orientation; an unresolved orientation gives zero consensus weights. If several leading eigenvalues differ by at most 10^−12^ max(1,| *λ*_max_|), the direction is the normalized projection of an anchor into their joint eigenspace. The anchor is the all-ones vector globally and the global consensus-weight vector locally. A vanishing anchor projection also gives zero weights. These rules make the consensus well defined without using outcome labels to orient a component.

#### Global diversity weighting and local shrinkage

Apply the preceding operation to *F* to obtain *w*^global^ and *C*^global^. For each feature, define a diversity multiplier and a global prior,

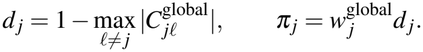

The multiplier discounts a feature that is strongly redundant with another feature in the collection. It equals one for the single-feature case. For a group containing at least two variants, compute 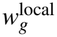 from *F*_*g*_ using the global consensus as the orientation reference, then set

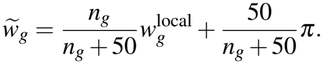

For a group with fewer than two variants, set 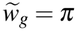. The local contribution consequently increases with the number of variants available in a gene or assay, while smaller groups borrow more information from the collection-wide feature relationships. The weights are not constrained to be nonnegative or to sum to one.

#### Scoring procedure and output

For every input variant, the final score is

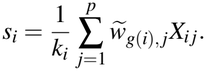

The mutation-count divisor applies the same scoring rule to single and multiple substitutions; for clinical variants it is one. Operationally, scoring first fixes the prepared reference collection and selects *F*_*g*_ for every group, next computes the global consensus and diversity prior, then computes each group’s local consensus and shrinkage weights, and finally applies the weighted sum and mutation-count division to all group members. The returned quantity is a ranking score, with no probability calibration.

### 1.6 TusoPerturb representation, response prediction and calibration

#### Prediction problem, observations and notation

TusoPerturb predicts the response to an unmeasured single-gene perturbation from its biological annotations and the measured responses to other perturbations in the same cell line. Let *T* be the *n* fitting perturbations, *Q* the query perturbations, *E* ∈ ℝ^*N*×*d*^ the prior-feature matrix for the full supplied perturbation panel, and *Y* ∈ ℝ^*n*×*q*^ the measured response matrix. Here *d* = 8,700, and *q* is the number of expression-gene or pathway outputs for that benchmark context. Rows represent perturbations rather than individual cells. Query responses do not enter feature construction, response fitting, neighbor selection or calibration. The same prior-feature definition and two fixed configurations are used across the application; all response-dependent quantities are refitted for each supplied context and split.

#### Response construction

For transformed single-cell expression *z*_*cg*_, let *C*_*i*_ denote cells carrying perturbation *i* and *C*_0_ the non-targeting control cells. Define

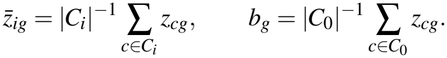

Expression responses are either 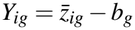, as in the CellSimBench and PerturbHD expression interfaces, or 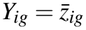 for the Systema post-expression interface. The benchmark’s filtering, normalization and output-gene panel are retained^28,35,36,80^; these processed views are not replaced by a common preprocessing recipe. For discovery, let *a*_*ch*_ be the supplied AUCell activity^101^ of Hallmark pathway *h* in cell *c*. The target is the mean activity change 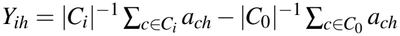. These continuous pathway targets are modeled directly. Hallmark membership of the perturbed gene is an input annotation, whereas a change in Hallmark activity is a measured cellular response; the two uses are distinct. Benchmark contexts and the method-development partitions are recorded in Supp. Table 12.

#### Biological representation

Each perturbed gene indexes nine ordered feature blocks: Reactome pathway membership, Gene Ontology biological-process membership, MSigDB Hallmark membership, PROGENy footprints, CollecTRI target-set membership, STRING network coordinates, cell-line dependency statistics, and two co-essentiality representations (Supp. Table 13). The membership blocks are binary; CollecTRI edge signs are not retained. PROGENy contributes signed pathway-footprint coefficients. STRING contributes 128 frozen node2vec^102^ coordinates from the human v12 functional-association graph, retaining edges with combined confidence at least 700^103^. The recorded graph construction uses walks of length 30, ten walks, window size five, return and in/out parameters equal to one, and five skip-gram epochs. For a gene *u* and selected line *ℓ*, the five dependency features are *D*_*uℓ*_, |*D*_*uℓ*_|, the reference-line mean 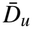, its standard deviation, and 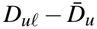. The co-essentiality blocks are separate rank-64 and rank-32 truncated-SVD coordinates of an external gene-by-cell-line Chronos^104^ dependency matrix after duplicate-gene aggregation, within-gene mean imputation and centering across reference lines. They summarize variation in dependency profiles, while the five dependency statistics retain their level and line-specific context. All reference coordinates are frozen during response fitting. Gene symbols are harmonized to the stored row indexes, and a missing gene/block lookup gives zeros for that block.

#### Feature conditioning and response centering

For feature *f*, fit the median *m*_*f*_ and interquartile range *r* _*f*_ on 𝒯 and transform both fitting and query rows as

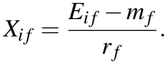

Degenerate scales are replaced by one. After this transformation, the 96 co-essentiality coordinates are multiplied by 1.15 for expression prediction and by 1.0 for discovery. This amplitude adjustment precedes all three response predictors. For expression, set *µ*_*g*_ = *n*^−1^ ∑_*i* ∈𝒯_ *Y*_*ig*_ and *T*_*ig*_ = *Y*_*ig*_− *µ*_*g*_, so the predictors learn deviations from the mean measured perturbation response. The fitting-perturbation mean *µ* is distinct from the non-targeting control mean *b*. For discovery, set *T* = *Y* and do not subtract a fitting-perturbation mean.

#### Continuous response regression

The first predictor fits a multi-output ridge regression to the conditioned features. Standardize each output of *T* using fitting-row means and standard deviations to obtain *T* ^std^, and solve

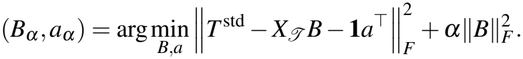

The intercept is unpenalized. Predictions are transformed back to the scale of *T*; denote them by *R*_*i*_. Expression uses *α* = 10. Discovery selects one penalty from {3, 10, 30, 100} by the efficient leave-one-out procedure in RidgeCV, minimizing squared prediction error on the fitting perturbations. This target standardization is specific to continuous ridge regression; the neighborhood and extreme-response predictors below use *T* itself.

#### Response-informed feature geometry

The second predictor transfers response profiles from biologically related fitting perturbations. To learn which prior coordinates are relevant to the current response, compute a truncated SVD of *T* and project onto its right singular directions, *Z* = *TV*_*r*_, with

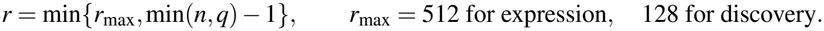

The target decomposition uses only fitting responses and is separate from the frozen external co-essentiality decompositions. Compute centered feature-response correlations *C*_*f h*_ = cor(*X*_𝒯, *f*_, *Z*_·*h*_) and set

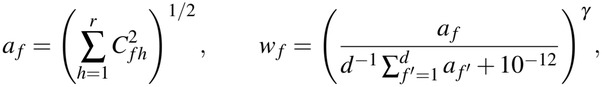

where *γ* = 4 for expression and *γ* = 2 for discovery. Correlation denominators include a 10^−12^ safeguard. The cosine geometry uses the row-normalized vectors *v*_*i*_ = (*X*_*i*_ ⊙*w*)/ ∥ *X*_*i*_⊙ *w*∥ _2_ and distances 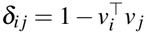; zero vectors remain zero. Thus, gene features associated with the measured response subspace receive greater influence in neighbor selection. This reweighting affects only the neighbor predictor, leaving the regression inputs unchanged.

#### Neighbor selection and response transfer

Let *K* = min(*K*_0_, *n*), with *K*_0_ = 80 for expression and *K*_0_ = 13 for discovery. Neighbors are drawn only from 𝒯. Discovery retains the nearest *K* rows. Expression retrieves up to min(*n, K* + 32) candidates and retains candidates whose distance is at most the *K*th distance plus 10^−6^ max(1, *δ*_*i*(*K*)_), allowing ties at the boundary to be included. Let *N*_*i*_ denote this set. Expression also adapts the kernel bandwidth to the local mean neighbor distance: define 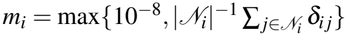 and 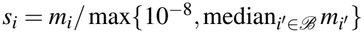, where *ℬ* is the requested prediction batch. Discovery uses *s*_*i*_ = 1. The transferred response is

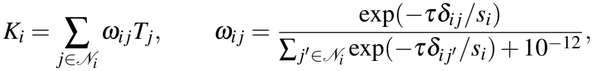

with *τ* = 7 for expression and *τ* = 11 for discovery. The resulting prediction is an average of observed fitting responses in a task-adapted biological neighborhood.

#### Prediction of response extremes

The third predictor emphasizes rare, large responses by transforming each output across fitting perturbations. For expression output *g*, define *t*_*g*_ = *Q*_0.98_(|*T*_·*g*_|) and *A*_*ig*_ = **1**(|*T*_*ig*_| ≥ *t*_*g*_) sign(*T*_*ig*_). For discovery output *h*, define *t*_*h*_ = *Q*_0.98_(*T*_·*h*_) and *A*_*ih*_ = **1**(*T*_*ih*_ ≥ *t*_*h*_). Expression therefore retains the direction of both positive and negative extremes, whereas discovery emphasizes the upper activity-response tail. A ridge regression with intercept maps *X*_*𝒯*_ to *A*, choosing one penalty from {20, 60, 180} by the same fitting-only leave-one-out criterion. Denote its query prediction by *B*_*i*_.

#### Combination of the three predictors

For expression, combine the predictors without additional standardization and restore the fitting-perturbation mean,

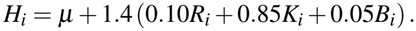

For discovery, standardize each predictor separately within the requested prediction batch and output, 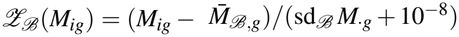, then form

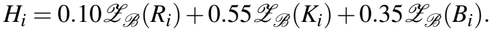

This equalizes the response scales of the three discovery predictors before combination. The expression configuration is shared by Systema, CellSimBench and PerturbHD expression, while discovery uses the second fixed configuration of the same procedure.

#### Cross-fitted amplitude calibration

Partition the ordered fitting rows deterministically into up to five interleaved folds, assigning row *i* to *i* mod *F*, where *F* = max {2, min(5, ⌊*n/*8⌋)}. For each fold, refit feature scaling, response geometry, regression, neighbor transfer and response combination on the remaining rows, then predict the omitted rows. This yields out-of-fold predictions *P*. Let *c*_*g*_ = *µ*_*g*_ for expression and *c*_*g*_ = 0 for discovery, and define

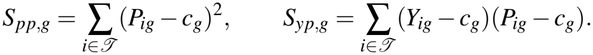

The unshrunk amplitude is *a*_*g*_ = *S*_*yp,g*_*/S*_*pp,g*_; when the prediction energy is at most 10^−12^ max(1, max_*h*_ *S*_*pp,h*_), use *a*_*g*_ = 1. Shrink toward one and clip before normalizing the relative amplitude profile:

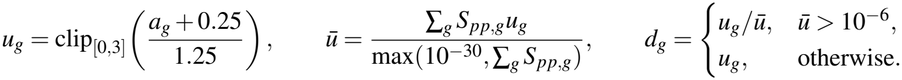

After refitting the response predictor on all fitting perturbations, return

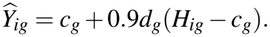

The energy normalization separates relative output amplitudes from the fixed global multiplier.

**Supplementary Table 1.** Agentic systems for computational biology method development. For each system, we report support for code-space optimization, data-space optimization, development with a limited language-model budget, and development without an initial method codebase or benchmark. Systems are grouped into code improvement agents, data analysis agents, and code and data improvement agents. A check mark denotes explicit support; a tilde denotes partial or indirect support, or support demonstrated in a limited setting; and a cross denotes functionality that the system was not designed for or that has not been demonstrated. The rationale for each classification is provided in Supp. Note 2.

| **System** | **Code-space** | **Data-space** | **Low-budget** | **Code-free** |
|---|---|---|---|---|
| *Code improvement agents* |  |  |  |  |
| AutoResearch<sup>21</sup> | ✓ | ✗ | ∼ | ✗ |
| AutoScientists<sup>24</sup> | ✓ | ✗ | ✗ | ✗ |
| AIDE<sup>20</sup> | ✓ | ✗ | ∼ | ✗ |
| ERA<sup>25</sup> | ✓ | ✗ | ∼ | ✗ |
| AlphaEvolve<sup>26</sup> | ✓ | ✗ | ∼ | ✗ |
| *Data analysis agents* |  |  |  |  |
| Biomni<sup>15</sup> | ∼ | ∼ | ✗ | ✓ |
| Kosmos<sup>19</sup> | ∼ | ∼ | ✗ | ✓ |
| Robin<sup>18</sup> | ∼ | ∼ | ✗ | ✓ |
| *Code + data improvement agents* |  |  |  |  |
| **TusoAI** | ✓ | ✓ | ✓ | ✗ |
| **Biomni-Tuso** | ✓ | ✓ | ✗ | ✓ |

**Supplementary Table 2. Single-cell and spatial benchmark datasets, accuracy, and runtime**. For each of the nine tasks, we report the total number of benchmark units, number of units in the main accuracy evaluation, published reference method, relative accuracy improvement, and runtime speedup. Benchmark units are task-specific datasets or evaluation splits; total counts include development and evaluation data. Accuracy improvements are relative to the listed reference method, and runtime speedup is the reference runtime divided by the TusoAI-developed method’s runtime. These results correspond to Fig. 2a,c.

See Supplementary Excel file

**Supplementary Table 3. Performance of method-development agents on MLS-Bench**. For each of the six tasks, we report the ratio of Biomni-Tuso performance to the published task reference and whether performance was classified as improved or matched. We also report the numbers of improved and matched tasks for each agent. Improvement is assessed using the benchmark’s one-sided normal-approximation test at *P* < 0.05; the remaining classifications follow its evaluation criteria. Parentheses give the 95% confidence interval for inverse protein folding. These results correspond to Supp. Fig. 3.

See Supplementary Excel file

**Supplementary Table 4. Peptide-MHC binding prediction across SWING transfer settings**. We report areas under the receiver operating characteristic curve (AUROCs) for SWING and TusoSWING across seven transfer tasks and their equally weighted summaries for the unseen-target, cross-class, and cross-species settings. The significant-gain column indicates a positive comparison at *P* < 0.05 using a two-sided normal test with standard errors from 10,000 paired peptide-cluster bootstrap samples. The development allele, DRB1*01:02, is excluded from these primary evaluations. Separate rows report the original SWING evaluation contexts, which include that allele, and Pearson correlations between peptide length and cross-class AUROC. These results correspond to Fig. 3c,e and Supp. Figs. 6 and 7.

See Supplementary Excel file

**Supplementary Table 5. Peptides recovered by TusoSWING in cross-class prediction**. For each selected peptide, we report its amino-acid sequence, length, parent protein, and paired SWING and TusoSWING prediction scores in the DRB1*04:04 evaluation. The two CD74-derived peptides contain the CLIP2 core, whose binding has structural support in HLA-DQ2.5^60^; both exact peptides have also been naturally eluted from HLA-DQ7.5^61^. These experimental observations concern different HLA alleles from the cross-class evaluation. Parent-protein annotations provide biological context for the ERAP1-, CTSS-, and TNIP1-derived peptides. These examples accompany the cross-class analyses in Fig. 3e,f.

See Supplementary Excel file

**Supplementary Table 6.** Inventory of TusoE2G predictors. The inventory describes the 32 original pgBoost predictors and 23 engineered predictors used by TusoE2G, with one row per predictor and columns for its data source and definition. The feature groups correspond to Fig. 4b and the method described in Supp. Note 13.

| Feature | Dataset | Description |
|---|---|---|
| signac_score_B_pbmc | 10x PBMC multiome; B cells | Signac<sup>105</sup> accessibility-expression linking score in B cells, supplied with pgBoost. |
| signac_score_T_pbmc | 10x PBMC multiome; T cells | Signac<sup>105</sup> accessibility-expression linking score in T cells, supplied with pgBoost. |
| signac_score_mono_pbmc | 10x PBMC multiome; monocytes | Signac<sup>105</sup> accessibility-expression linking score in monocytes, supplied with pgBoost. |
| scent_beta_B_pbmc | 10x PBMC multiome; B cells | SCENT<sup>106</sup> enhancer-gene regression coefficient in B cells, supplied with pgBoost. |
| scent_beta_T_pbmc | 10x PBMC multiome; T cells | SCENT<sup>106</sup> enhancer-gene regression coefficient in T cells, supplied with pgBoost. |
| scent_beta_mono_pbmc | 10x PBMC multiome; monocytes | SCENT<sup>106</sup> enhancer-gene regression coefficient in monocytes, supplied with pgBoost. |
| cicero_coaccess_B_pbmc | 10x PBMC multiome; B cells | Cicero<sup>107</sup> co-accessibility between the SNP-overlapping region and the gene promoter in B cells, supplied with pgBoost. |
| cicero_coaccess_T_pbmc | 10x PBMC multiome; T cells | Cicero<sup>107</sup> co-accessibility between the SNP-overlapping region and the gene promoter in T cells, supplied with pgBoost. |
| cicero_coaccess_mono_pbmc | 10x PBMC multiome; monocytes | Cicero<sup>107</sup> co-accessibility between the SNP-overlapping region and the gene promoter in monocytes, supplied with pgBoost. |
| signac_score_LCL_shareseq | SHARE-seq<sup>108</sup>; lymphoblastoid cells | Signac<sup>105</sup> accessibility-expression linking score in lymphoblastoid cells, supplied with pgBoost. |
| scent_beta_LCL_shareseq | SHARE-seq<sup>108</sup>; lymphoblastoid cells | SCENT<sup>106</sup> enhancer-gene regression coefficient in lymphoblastoid cells, supplied with pgBoost. |
| cicero_coaccess_LCL_shareseq | SHARE-seq<sup>108</sup>; lymphoblastoid cells | Cicero<sup>107</sup> co-accessibility between the SNP-overlapping region and the gene promoter in lymphoblastoid cells, supplied with pgBoost. |
| signac_score_B_neurips | NeurIPS BMMC multiome; B cells | Signac<sup>105</sup> accessibility-expression linking score in B cells, supplied with pgBoost. |
| signac_score_T_neurips | NeurIPS BMMC multiome; T cells | Signac<sup>105</sup> accessibility-expression linking score in T cells, supplied with pgBoost. |
| signac_score_mono_neurips | NeurIPS BMMC multiome; monocytes | Signac<sup>105</sup> accessibility-expression linking score in monocytes, supplied with pgBoost. |
| signac_score_eryth_neurips | NeurIPS BMMC multiome; erythroblasts | Signac<sup>105</sup> accessibility-expression linking score in erythroblasts, supplied with pgBoost. |
| signac_score_DC_neurips | NeurIPS BMMC multiome; dendritic cells | Signac<sup>105</sup> accessibility-expression linking score in dendritic cells, supplied with pgBoost. |
| scent_beta_B_neurips | NeurIPS BMMC multiome; B cells | SCENT<sup>106</sup> enhancer-gene regression coefficient in B cells, supplied with pgBoost. |
| scent_beta_T_neurips | NeurIPS BMMC multiome; T cells | SCENT<sup>106</sup> enhancer-gene regression coefficient in T cells, supplied with pgBoost. |
| scent_beta_mono_neurips | NeurIPS BMMC multiome; monocytes | SCENT<sup>106</sup> enhancer-gene regression coefficient in monocytes, supplied with pgBoost. |
| scent_beta_eryth_neurips | NeurIPS BMMC multiome; erythroblasts | SCENT<sup>106</sup> enhancer-gene regression coefficient in erythroblasts, supplied with pgBoost. |
| scent_beta_DC_neurips | NeurIPS BMMC multiome; dendritic cells | SCENT<sup>106</sup> enhancer-gene regression coefficient in dendritic cells, supplied with pgBoost. |
| cicero_coaccess_B_neurips | NeurIPS BMMC multiome; B cells | Cicero<sup>107</sup> co-accessibility between the SNP-overlapping region and the gene promoter in B cells, supplied with pgBoost. |
| cicero_coaccess_T_neurips | NeurIPS BMMC multiome; T cells | Cicero<sup>107</sup> co-accessibility between the SNP-overlapping region and the gene promoter in T cells, supplied with pgBoost. |
| cicero_coaccess_mono_neurips | NeurIPS BMMC multiome; monocytes | Cicero<sup>107</sup> co-accessibility between the SNP-overlapping region and the gene promoter in monocytes, supplied with pgBoost. |
| cicero_coaccess_eryth_neurips | NeurIPS BMMC multiome; erythroblasts | Cicero<sup>107</sup> co-accessibility between the SNP-overlapping region and the gene promoter in erythroblasts, supplied with pgBoost. |
| cicero_coaccess_DC_neurips | NeurIPS BMMC multiome; dendritic cells | Cicero<sup>107</sup> co-accessibility between the SNP-overlapping region and the gene promoter in dendritic cells, supplied with pgBoost. |
| signac_score_K562_Xu | Xu et al. K562 multiome | Signac<sup>105</sup> accessibility-expression linking score in K562 cells, supplied with pgBoost. |
| scent_beta_K562_Xu | Xu et al. K562 multiome | SCENT<sup>106</sup> enhancer-gene regression coefficient in K562 cells, supplied with pgBoost. |
| cicero_coaccess_K562_Xu | Xu et al. K562 multiome | Cicero<sup>107</sup> co-accessibility between the SNP-overlapping region and the gene promoter in K562 cells, supplied with pgBoost. |
| snp_gene_distance | pgBoost SNP and gene coordinates | Distance between the SNP and the candidate gene's reference TSS. |
| closest_tss | pgBoost SNP and gene coordinates | Indicator that the candidate gene has the closest reference TSS to the SNP. |
| gencode_promoter_envelope_contains | GENCODE<sup>109</sup> gene/transcript annotations | Indicator that the SNP falls within the gene's promoter envelope. |
| is_intronic | GENCODE<sup>109</sup> transcription-start-site annotations | Four-level upstream-TSS proximity tier; the identifier does not denote intron membership. |
| re2g_5000_blocks_30_hic_enrichment | ENCODE-rE2G Hi-C annotations | Hi-C block enrichment supporting contact between the variant region and the candidate gene. |
| re2g_distal_dnase_dnase_eg_softmass_pos_agree_classmax | ENCODE-rE2G distal DNase annotations | Aggregated distal DNase enhancer-gene evidence mass. |
| snp_gene_hic_competition_gap | ENCODE-rE2G Hi-C annotations | Difference between the candidate gene's Hi-C support and the strongest competing gene for the SNP. |
| re2g_epimap_tss_proximity | ENCODE-rE2G EpiMap<sup>110</sup> annotations | Proximity to the gene TSS represented in the EpiMap annotation. |
| re2g_epimap_tss_signed_proximity | ENCODE-rE2G EpiMap<sup>110</sup> annotations | EpiMap TSS proximity signed by genomic direction. |
| graphreglr_max_score | ENCODE-rE2G GraphReg-LR<sup>68</sup> predictions | Maximum GraphReg-LR regulatory-link prediction for the candidate pair. |
| re2g_graphreglr_boundary_weighted_score | ENCODE-rE2G GraphReg-LR<sup>68</sup> predictions and TAD boundaries | GraphReg-LR support weighted by topologically associating domain boundaries. |
| re2g_p2_promoter_rank_prox | ENCODE-rE2G promoter-class annotations | Signed proximity rank for the P2 promoter class. |
| ubiq_promoter_window_prox_score | ENCODE-rE2G promoter/expression annotations | Proximity score for the promoter window of ubiquitously expressed genes. |
| gencode_landmark_support | GENCODE<sup>109</sup> gene/transcript annotations | Support from annotated gene landmarks for the SNP-gene pair. |
| snp_gc_content_500bp | Reference genomic sequence | GC fraction in a 500-bp window around the SNP. |
| min_transcript_tss_dist | GENCODE<sup>109</sup> transcript annotations | Minimum distance from the SNP to an annotated transcript TSS of the candidate gene. |
| hic_gene_support_score | ENCODE-rE2G Hi-C and activity-by-contact<sup>111</sup> annotations | Combined Hi-C and activity-by-contact support for the candidate gene. |
| re2g_hic_k562_abc_score_snp_overlap_max | ENCODE-rE2G K562 activity-by-contact<sup>111</sup> annotations | Maximum activity-by-contact score among K562 regulatory intervals overlapping the SNP. |
| re2g_epimap_score_k562_tss_proximity | ENCODE-rE2G K562/EpiMap<sup>110</sup> annotations | Row-level proximity to the annotated K562 TSS. |
| p2_promoter_positive_proximity_score | ENCODE-rE2G promoter-class annotations | Positive component of the P2 promoter proximity rank. |
| abc_corrWeighted_x_log1p_ncelltypes | ENCODE-rE2G activity-by-contact<sup>111</sup> annotations across cell types | Correlation-weighted activity-by-contact score multiplied by the logarithm of one plus the number of supporting cell types. |
| re2g_phylop_k562_abc_windows_concordant_score | phyloP conservation and ENCODE-rE2G K562 activity-by-contact<sup>111</sup> windows | Concordance of phyloP conservation across the associated activity-by-contact windows. |
| re2g_phylop_k562_abc_windows_spike_score | phyloP conservation and ENCODE-rE2G K562 activity-by-contact<sup>111</sup> windows | Local phyloP conservation spike within the associated regulatory windows. |
| re2g_phylop_k562_abc_windows_mean_regional_conservation | phyloP conservation and ENCODE-rE2G K562 activity-by-contact<sup>111</sup> windows | Mean regional phyloP conservation across the associated regulatory windows. |
| chip_snp_rpm | ENCODE-rE2G K562/EpiMap<sup>110</sup> annotations | Bit-identical duplicate of re2g_epimap_score_k562_tss_proximity; not an independent ChIP-seq signal. |

**Supplementary Table 7. Enhancer-gene linking performance, ablations, and fine-mapped SNP links. (A)** We report recall-weighted areas under the enrichment-recall curve (AUERCs) for TusoE2G, pgBoost, and ENCODE-rE2G at six minimum SNP-to-transcription-start-site distances. eQTL and CRISPR evaluations use odd-numbered chromosomes; GWAS evaluations use all chromosomes. The significance column identifies positive paired one-sided normal-approximation tests at *P* < 0.05, with standard errors estimated by gene-cluster bootstrap. **(B)** For selected all-chromosome ablations, we report the removed component, relative AUERC loss, and two-sided jackknife *P*-value bound. Loss is 100(*A*_full_ − *A*_ablated_)*/A*_full_, where *A* denotes AUERC; distal links are separated by more than 100 kb. **(C)** We report the number of distinct fine-mapped SNPs assigned at least one target gene by each method. Variants have posterior inclusion probability > 0.5 for at least one of 94 UK Biobank traits, and selected links exceed the method-specific 95th score percentile among eligible candidate pairs separated by more than 1 kb^30,66^. **(D)** We report relative AUERC improvements averaged equally across the six distance filters and at the > 100 kb filter alone. These summaries correspond to Fig. 4c-i.

See Supplementary Excel file

**Supplementary Table 8. Variant-effect prediction benchmarks, sample counts, and TusoVEP results. (A)** For each of the 19 endpoints from the AlphaGenome evaluation release^29^, we report the dataset, evaluation metric, number of input-score records, number of labeled records, and the final even-chromosome main-evaluation count. Records can repeat a variant across genes, tissues, or polyadenylation sites. Tissue-aggregated metrics are weighted by the number of records in each tissue, and matched AUPRC uses positive and negative records matched by polyadenylation index. **(B)** We report all-chromosome AlphaGenome scores, relative improvements of TusoVEP on even-numbered chromosomes, and one-sided paired-bootstrap *P*-value bounds. Relative improvement is 100(*s*_TusoVEP_ −*s*_AlphaGenome_)/ |*s*_AlphaGenome_|, with both scores evaluated on the same records; the all-chromosome reference column has a different evaluation population. These results correspond to Fig. 5c and Supp. Figs. 23 and 24.

See Supplementary Excel file

**Supplementary Table 9.** Features used by TusoVEP. For each of the 42 features used by at least one learner, we report its feature block, code identifier, prediction route, and definition. The inventory includes the original AlphaGenome scalar score, genomic annotations, variant descriptors, pooled and neighboring scores, modality-specific score components, and score transformations. “Residual” and “Pearson” indicate the two prediction routes in Fig. 5b and Supp. Note 14; “Both” indicates use in both routes. Feature availability depends on the task. Pooling and neighborhood summaries use input scores rather than outcome labels.

| Block | Code identifier | Route | Definition |
|---|---|---|---|
| AlphaGenome | prediction | Both | Published benchmark-specific scalar AlphaGenome score. |
| Variant | ref_len | Residual | Reference-allele length in characters. |
| Variant | alt_len | Residual | Alternate-allele length in characters. |
| Variant | is_snv | Residual | Indicator that both alleles have length one. |
| Variant | is_indel | Residual | 1 − is_snv, following the implemented definition. |
| Conservation | phyloP_100w | Both | Mean UCSC GRCh38 100-way phyloP across the reference-allele footprint; uncovered bases contribute zero. |
| Conservation | phastCons_100w | Both | Mean UCSC GRCh38 100-way phastCons across the same footprint; uncovered bases contribute zero. |
| Conservation | phyloP_100w_covered_frac | Residual | Fraction of reference-footprint bases covered by the phyloP track. |
| Conservation | phastCons_100w_covered_frac | Residual | Fraction of reference-footprint bases covered by the phastCons track. |
| Frequency | dbsnp_max_MAF | Both | Maximum frequency across returned dbSNP155 Common<sup>95</sup> records/projects at the position in the supplied extraction code; unmatched positions remain missing before route-specific im-putation. |
| Frequency | dbsnp_log10_MAF | Both | log<sub>10</sub>(max(dbsnp_max_MAF, 10<sup>−6</sup>)); the absence sentinel is −6. |
| Frequency | dbsnp_is_rare | Both | Indicator of absence from dbSNP155 Common<sup>95</sup> in the supplied extraction code. |
| Tissue pooling | max_pred_var | Residual | Maximum prediction across records sharing the focal variant key. |
| Tissue pooling | min_pred_var | Residual | Minimum prediction across records sharing the focal variant key. |
| Tissue pooling | mean_pred_var | Residual | Mean prediction across records sharing the focal variant key. |
| Tissue pooling | std_pred_var | Residual | Standard deviation across records sharing the focal variant key; zero for a singleton. |
| Tissue pooling | n_tissues_var | Residual | Number of records sharing the focal variant key; this is a row count, not a count of distinct tissue names. |
| Tissue pooling | rank_pred_within_var | Residual | Within-variant rank scaled as (*r* − 1)/(*n* − 1), with tied ranks averaged and singleton value 0.5. |
| Tissue pooling | pred_minus_mean_var | Residual | Focal prediction minus the mean across records sharing the variant key. |
| Gene pooling | max_pred_gene | Residual | Maximum prediction across records sharing the gene identifier. |
| Gene pooling | mean_pred_gene | Residual | Mean prediction across records sharing the gene identifier. |
| Gene pooling | std_pred_gene | Residual | Standard deviation across records sharing the gene identifier; zero for a singleton. |
| Gene pooling | n_var_gene | Residual | Number of records sharing the gene identifier. |
| Gene pooling | rank_var_within_gene | Residual | Within-gene prediction rank scaled as (*r* − 1)/(*n* − 1), with singleton value 0.5. |
| Neighborhood | mean_pred_neigh100 | Both | Mean score of other unique variants within the task-specific neighborhood radius. |
| Neighborhood | max_pred_neigh100 | Both | Maximum score of other unique variants within the task-specific radius. |
| Neighborhood | min_pred_neigh100 | Both | Minimum score of other unique variants within the task-specific radius. |
| Neighborhood | n_neigh100 | Both | Number of other unique variants within the task-specific radius. |
| Neighborhood | pred_minus_neigh100 | Both | Focal raw prediction minus the mean neighboring score. |
| Neighborhood | mean_pred_neigh500 | Pearson | Mean score of other unique variants within 500 bp. |
| Neighborhood | max_pred_neigh500 | Pearson | Maximum score of other unique variants within 500 bp. |
| Neighborhood | n_neigh500 | Pearson | Number of other unique variants within 500 bp. |
| Neighborhood | mean_pred_neigh1000 | Pearson | Mean score of other unique variants within 1,000 bp. |
| Neighborhood | max_pred_neigh1000 | Pearson | Maximum score of other unique variants within 1,000 bp. |
| Neighborhood | n_neigh1000 | Pearson | Number of other unique variants within 1,000 bp. |
| MFASS<sup>96</sup> | ss | Residual | Published splice-site score component, available on MFASS. |
| MFASS<sup>96</sup> | ssu | Residual | Published splice-site-usage score component, available on MFASS. |
| MFASS<sup>96</sup> | sj | Residual | Published splice-junction score component, available on MFASS. |
| paQTL | PD | Residual | Variant distance to the polyadenylation site, supplied with the paQTL benchmark. |
| Score transform | abs_pred | Pearson | Absolute value of the focal AlphaGenome score. |
| Score transform | sign_pred | Pearson | Sign of the focal AlphaGenome score. |
| Score transform | pred_sq | Pearson | Square of the focal AlphaGenome score. |

**Supplementary Table 10. Clinical and functional evaluations of TusoMissense**. For each cohort and comparator, we report prediction coverage, TusoMissense and comparator scores, and the corresponding *P* value. Clinical performance is measured by pooled within-gene-class-balanced AUROC, averaged over five balancing samples using genes containing both pathogenic and benign variants. Coverage columns give the available cohort before this balancing. Functional performance is the equally weighted mean absolute within-assay Spearman correlation across deep mutational scanning (DMS) assays. The table distinguishes common coverage across 16 methods from the smaller single-substitution and clinical intersections used for Biomni comparisons. Significance is assessed by two-sided centered-bootstrap tests using 99,999 paired samples of genes for clinical prediction or assays for DMS; an asterisk denotes a Holm-adjusted *P* value. These results correspond to Fig. 6d,e and Supp. Figs. 28 and 29.

See Supplementary Excel file

**Supplementary Table 11.** Protein and genomic feature tracks used by TusoMissense. For each of the 12 clinical and 10 DMS feature tracks, we report the application, track name, and biological information represented. Clinical tracks combine protein-model predictions, evolutionary conservation, mutation and splice context, and structural contacts; DMS tracks combine protein-model predictions, alignment conservation, solvent accessibility, contacts, and secondary structure. The two applications use the contextual scoring procedure described in Supp. Note 15. These features correspond to the method overview in Fig. 6b and the feature ablations in Fig. 6f,g.

| Application | Track | Definition |
|---|---|---|
| Clinical | ESM2-15B<sup>57</sup> | Cached wild-type-marginal substitution preference. |
|  | ESM2-3B<sup>57</sup> | Masked substitution preference. |
|  | ESMC-600M<sup>98</sup> | Cached substitution preference. |
|  | Mean phyloP | Mean hg38 phyloP100way conservation across the mapped codon. |
|  | Splice proximity | −log<sub>10</sub>(*d* + 1), where *d* is the distance from the mapped codon’s middle coding base to the nearest annotated exon edge. |
|  | Mutation context | Fixed single-nucleotide mutability proxy using the maximum compatible codon-change weight. |
|  | ESM1v<sup>77</sup> | Mean wild-type-marginal preference across the five ESM1v models. |
|  | ProSST<sup>78</sup> | Structure-conditioned substitution preference. |
|  | Contacts | Position-level contact feature from the mapped protein structure. |
|  | Site phyloP | Conservation at the variant’s genomic nucleotide. |
|  | Maximum phyloP | Maximum available conservation across the codon’s three bases. |
|  | ESMC-6B<sup>98</sup> | Masked-marginal substitution preference. |
| DMS | MSA conservation | Weighted wild-type-versus-mutant site-frequency log odds from the ProteinGym alignment. |
|  | ESM2-15B<sup>57</sup> | Masked substitution preference. |
|  | SaProt<sup>99</sup> | Sequence/3Di-structure-conditioned preference. |
|  | ProSST<sup>78</sup> | Structure-conditioned substitution preference. |
|  | ESM-IF1<sup>100</sup> | Inverse-folding preference from mapped backbone coordinates. |
|  | ESM1v<sup>77</sup> | Mean wild-type-marginal preference across five models. |
|  | Solvent accessibility | Relative solvent-accessible surface area from the prepared structural features. |
|  | Contacts | Number of C-alpha contacts at distances strictly between 0.1 and 10 angstrom. |
|  | Helix propensity | Sum of mutant-minus-wild-type fixed helix propensities. |
|  | Sheet propensity | Sum of mutant-minus-wild-type fixed sheet propensities. |

**Supplementary Table 12. Benchmarks for predicting unseen genetic perturbations within cell lines**. For each benchmark, we report all evaluated dataset contexts, the contexts contributing to the main aggregate results, and the numbers of metrics and repeated evaluations. The analysis comprises 12 processed benchmark-dataset contexts derived from five CRISPRi screens. Different processing views of the same screen are listed separately, and the K562 essential and K562 genome-wide screens are distinct datasets. Development and evaluation refer to the data used to develop and assess the method; each predictor is separately fitted to measured perturbations in its benchmark split before predicting unseen genes. These contexts correspond to Fig. 7a,c,d,e,f and Supp. Figs. 32–S40.

See Supplementary Excel file

**Supplementary Table 13.** Biological reference features used by TusoPerturb. For each resource or feature block, we report its number of columns, source, and representation of gene function. The 9 blocks contribute 8,700 columns covering pathways, biological processes, transcriptional regulation, functional associations, cell-line dependencies, and co-essentiality. The expression and discovery predictors use the same reference representation. Reference features are constructed independently of the perturbation-response labels, and missing values are represented by zero. These data correspond to Fig. 7b and the representation described in Supp. Note 16.

| Resource / block | Columns | Frozen source | Representation and information |
|---|---|---|---|
| Reactome | 1,816 | Reactome_2022 | Binary pathway membership of the perturbed gene<sup>112</sup>. |
| GO biological process | 5,406 | GO_Biological_Process_2023 | Binary process membership<sup>113, 114</sup>. |
| MSigDB Hallmark | 50 | Hallmark 2020 collection | Binary membership in broad biological-state gene sets<sup>115</sup>. |
| PROGENy | 14 | Frozen footprint matrix | Signed pathway-response footprint weights<sup>116</sup>. |
| CollecTRI | 1,185 | Frozen target-by-regulon ma-trix | Binary transcription-factor target membership; edge signs are not retained<sup>117</sup>. |
| STRING | 128 | Human v12, confidence ≥ 700 | Frozen node2vec<sup>102</sup> coordinates of the functional-association graph<sup>103</sup>. |
| Cell-line dependency | 5 | K562, HepG2, Jurkat and sup-plied RPE1 tables | Selected-line gene effect, absolute gene effect, population mean, population standard deviation and selected-line devia-tion<sup>118</sup>. |
| Co-essentiality, rank 64 | 64 | External Chronos<sup>104</sup> gene-effect matrix | Truncated-SVD coordinates of gene-centered dependency profiles. |
| Co-essentiality, rank 32 | 32 | Same dependency matrix | A second SVD rank of the same external profiles. |
| Total | 8,700 |  |  |

**Supplementary Table 14. Metrics and comparator methods for the aggregate TusoPerturb evaluation**. For each of the 27 metrics, we report the benchmark and comparator and provide a field for the relative improvement. Comparators are selected separately for each dataset and metric; the listed method is the most frequent strongest eligible comparator across contributing datasets. Improvement is 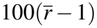, where *r* is the TusoPerturb/comparator score ratio for higher-is-better metrics and its reciprocal for lower-is-better metrics, averaged equally across eligible datasets with positive, ratio-interpretable scores. Thus, error-metric improvements are based on reciprocal error ratios. FDR in discovery-metric names denotes the benchmark’s operating threshold. The comparisons correspond to Fig. 7c,d,e,f; dataset-specific scores are shown in Supp. Figs. 32–S40.

See Supplementary Excel file

**Supplementary Table 15. Ablations of TusoPerturb data representations and prediction components**. For each of 35 component removals, we report the component class, mean relative benefit of retaining it, and number of significantly improved metrics among applicable metrics. Relative benefits are percentage effects calculated from direction-adjusted paired differences between the full and ablated methods, normalized by the absolute full-model dataset mean and averaged equally across datasets within each metric and then across metrics. A positive value favors the full method. Improvement counts require a positive mean effect and an unadjusted two-sided one-sample *t*-test at *P* < 0.05 across matched folds or split seeds. Applicable totals are 19 expression metrics, 8 discovery metrics, or all 27 metrics. Five removals with no effect on predictions are excluded. Each effect is conditional on the other retained components. Co-essentiality features are removed jointly and separately for their two ranks. These results correspond to Fig. 7g,h and Supp. Fig. 41.

See Supplementary Excel file

**Supplementary Table 16. Benchmark split and metric inventory**. We report development and main-evaluation counts or partition rules supported by the benchmark exports. Counts describe task-specific benchmark units, interactions, assays, or variant records. Table 16 of the Supplementary Excel file provides detailed identifiers and counts, including all 217 DMS assays, the 7 SWING transfer contexts, and all 19 TusoVEP endpoints.

See Supplementary Excel file

## Supplementary Figures

**Supplementary Figure 1.**
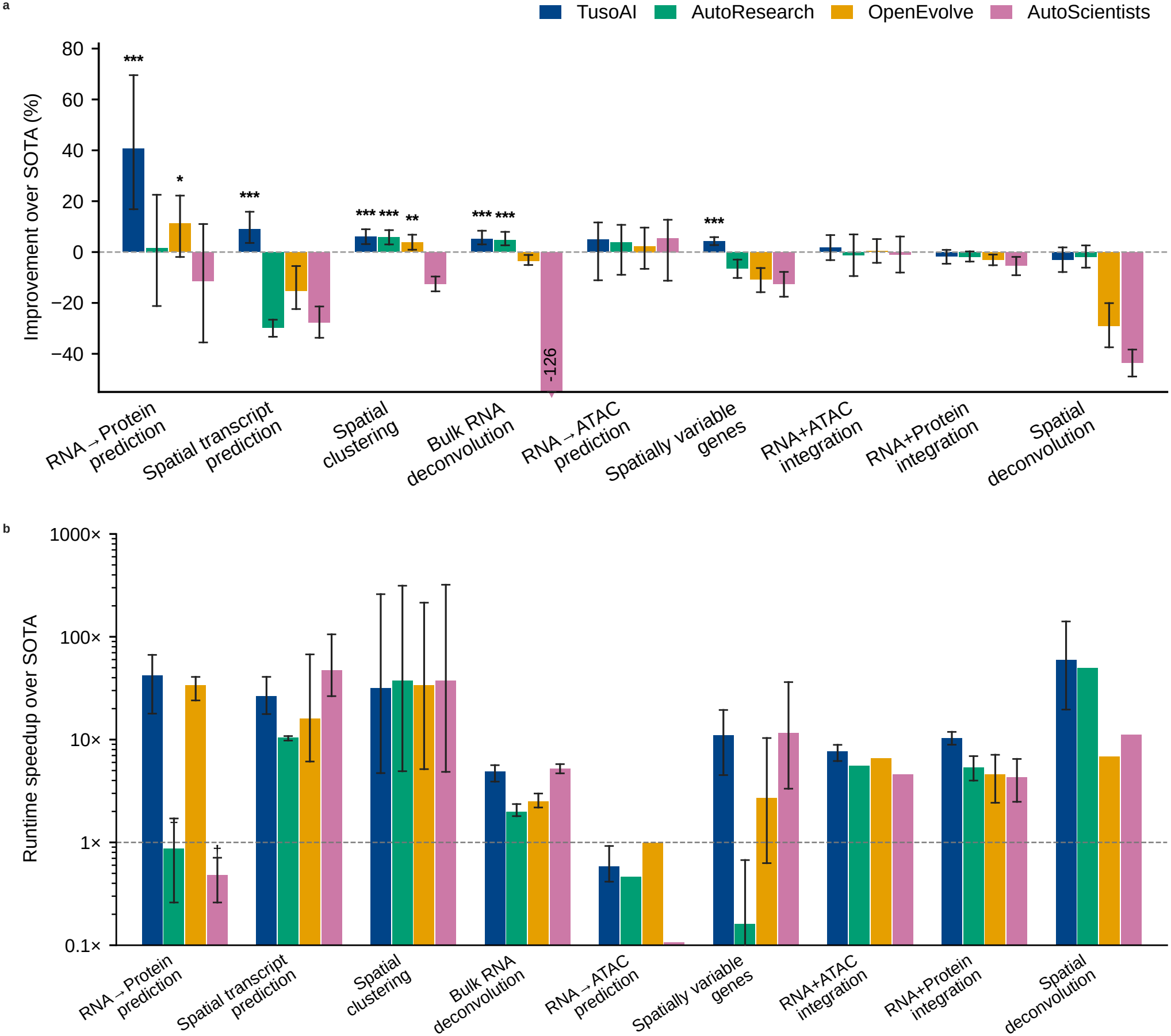
Comparison of agents for single-cell and spatial method development. Same as Fig. 2a,c, but comparing methods developed by TusoAI, AutoResearch, OpenEvolve, and AutoScientists under a $10 budget. **(a)** Percentage improvement in accuracy over the published reference for each task. **(b)** Runtime speedup relative to the published reference, calculated as the geometric mean of reference-to-method elapsed-time ratios. Colors denote agents. Dashed lines denote the reference accuracy in **a** and equal runtime in **b**; the runtime axis is logarithmic. Error bars denote 95% confidence intervals. Stars in **a** indicate improvement over the reference in one-sided normal-approximation tests (*, *P* < 0.05; **, *P* < 0.01; ***, *P* < 0.001; Methods). Spatial transcript prediction uses all 45 datasets for this comparison, whereas Fig. 2 uses the 37 evaluation datasets. Daggers denote runs stopped at the time limit, and “n/a” denotes unavailable results. Task names, benchmark sizes, reference methods, and main TusoAI results are summarized in Supp. Table 2.

**Supplementary Figure 2.**
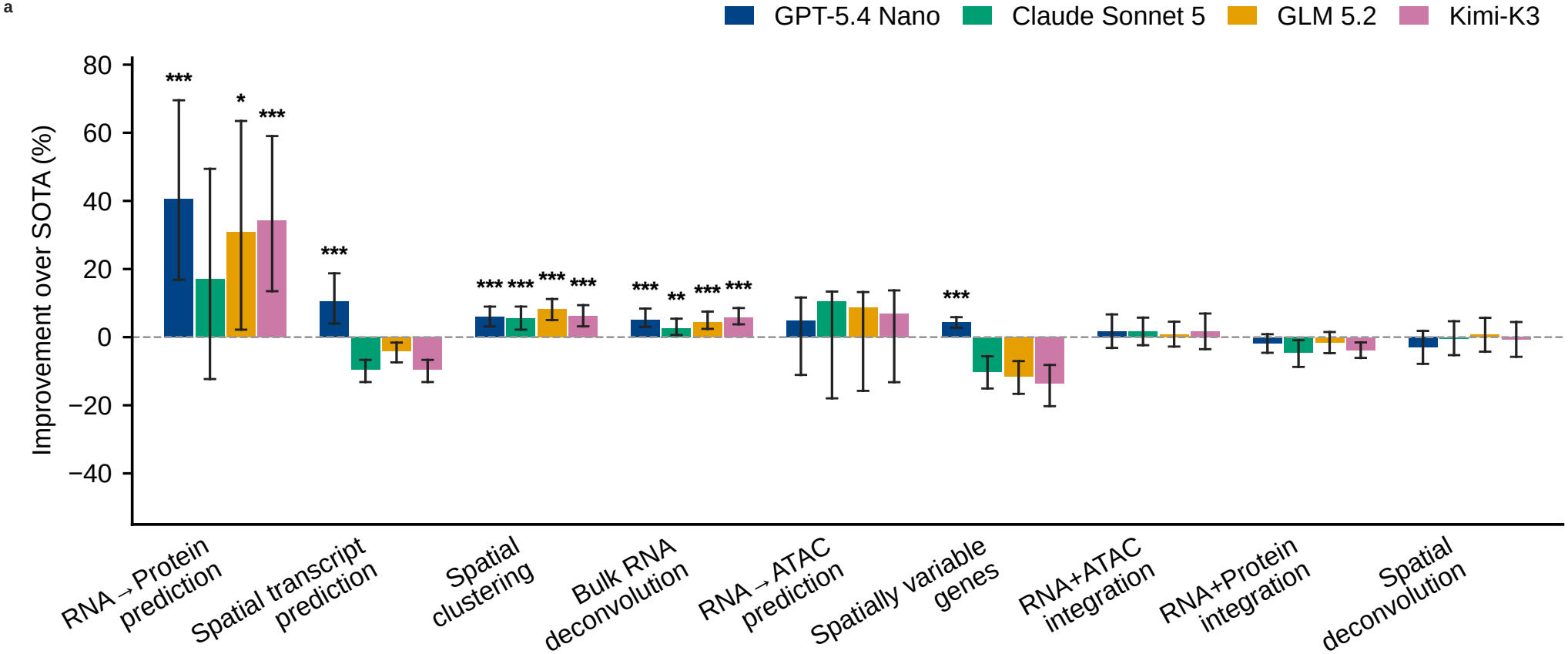
Single-cell and spatial method development with different language models. Same as Fig. 2a, but running TusoAI with GPT-5.4 Nano, Claude 5 Sonnet, GLM 5.2, or Kimi-K3. Each group of bars denotes one task, and colors denote language models. Comparisons use the same evaluation data within each task. The y-axis denotes percentage improvement in accuracy over the published reference, and the dashed line denotes equal accuracy. Error bars denote 95% paired-bootstrap confidence intervals under the task-specific estimators (Methods). Stars indicate improvement over the reference in one-sided normal-approximation tests (*, *P* < 0.05; **, *P* < 0.01; ***, *P* < 0.001). Task names, benchmark sizes, reference methods, and main TusoAI results are summarized in Supp. Table 2.

**Supplementary Figure 3.**
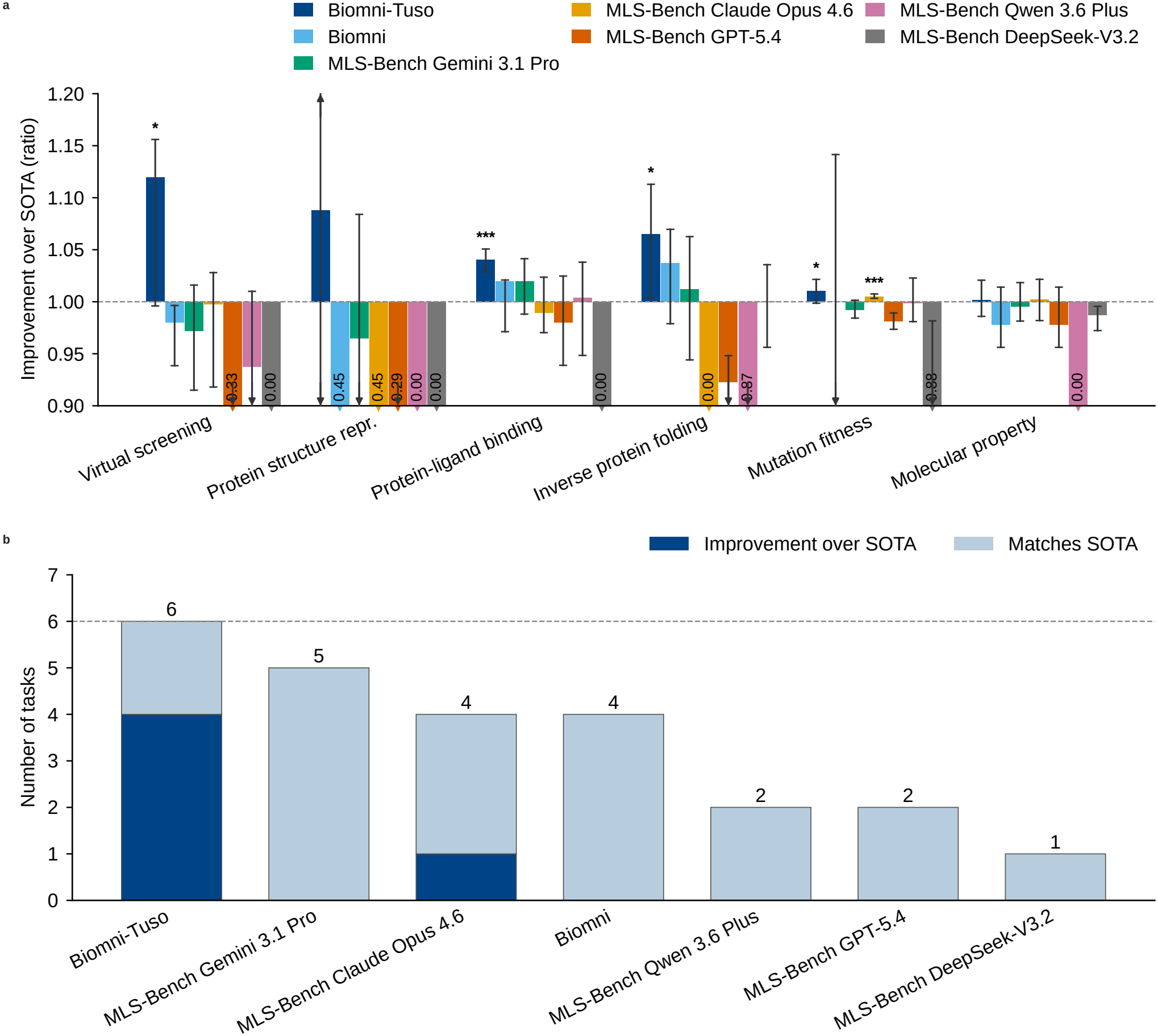
Iteration-matched comparison of agents on MLS-Bench. **(a)** Performance of methods developed by Biomni-Tuso, Biomni, and five MLS-Bench agents across six protein-biology tasks, using 20 development iterations per task. The y-axis denotes performance divided by the published reference performance; the dashed line denotes equal performance. Colors denote agents and their language-model backbones. Error bars denote 95% confidence intervals. Stars indicate improvement over the reference in one-sided normal-approximation tests (*, *P* < 0.05; **, *P* < 0.01; ***, *P* < 0.001). Arrows and adjacent values indicate results outside the plotted range; “n/a” denotes unavailable results. **(b)** Numbers of tasks significantly improved or matched relative to the reference, as classified from the comparisons in **a**. Dark and light blue denote improved and matched tasks, respectively. Biomni-Tuso performance ratios and agent-level counts of improved and matched tasks are summarized in Supp. Table 3.

**Supplementary Figure 4.**
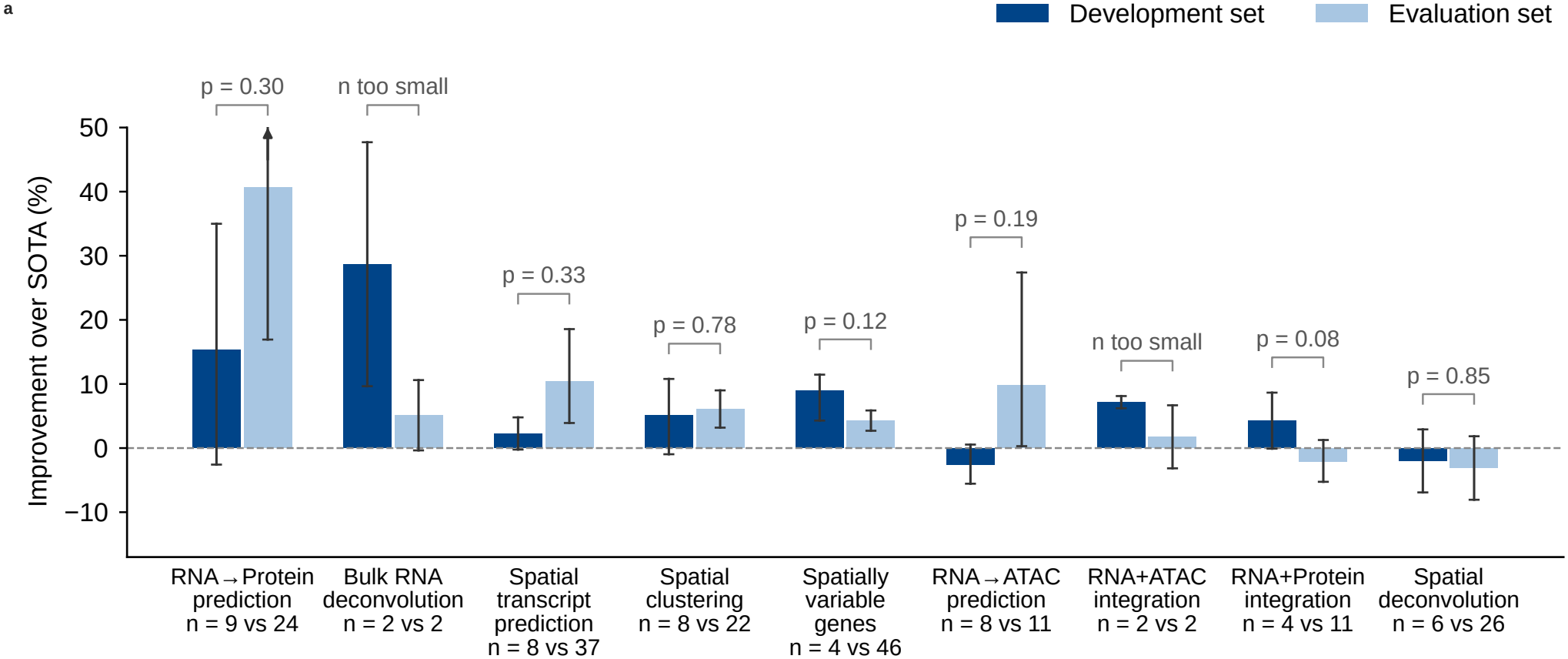
Comparison of single-cell and spatial performance on development and evaluation data. Percentage improvement in accuracy over the same published reference within each task, computed separately on development data (dark blue) and evaluation data (light blue). Counts below the x-axis give the numbers of benchmark units in the two partitions; units are task-specific datasets or splits. The dashed line denotes equal accuracy to the reference. Error bars denote 95% paired-bootstrap confidence intervals under the task-specific estimators. Brackets report two-sided label-permutation *P* values comparing development and evaluation performance. “n too small” denotes comparisons with two units in each partition, for which the permutation test has insufficient resolution. Full-benchmark sizes and corresponding main-evaluation summaries are reported in Supp. Table 2.

**Supplementary Figure 5.**
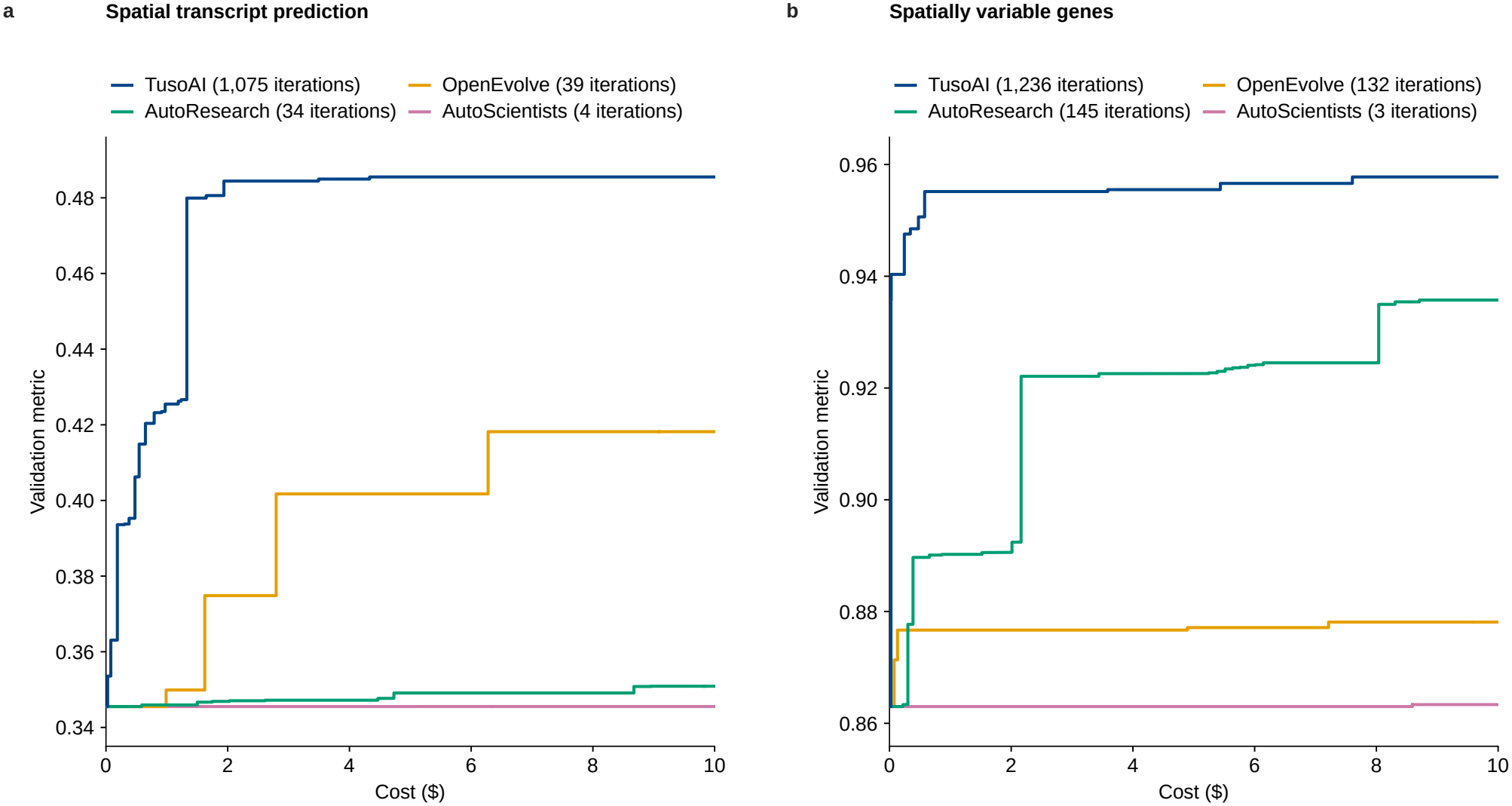
Development trajectories for single-cell and spatial methods. Development benchmark performance for **(a)** spatial transcript prediction and **(b)** spatially variable gene detection. The x-axis denotes cumulative language-model API cost in US dollars, and the y-axis denotes the development benchmark score. Colors denote TusoAI, AutoResearch, OpenEvolve, and AutoScientists, each run under a $10 budget. Numbers in the legends denote development iterations. Evaluation results are reported in Fig. 2 and Supp. Fig. 1; main TusoAI benchmark summaries are provided in Supp. Table 2.

**Supplementary Figure 6.**
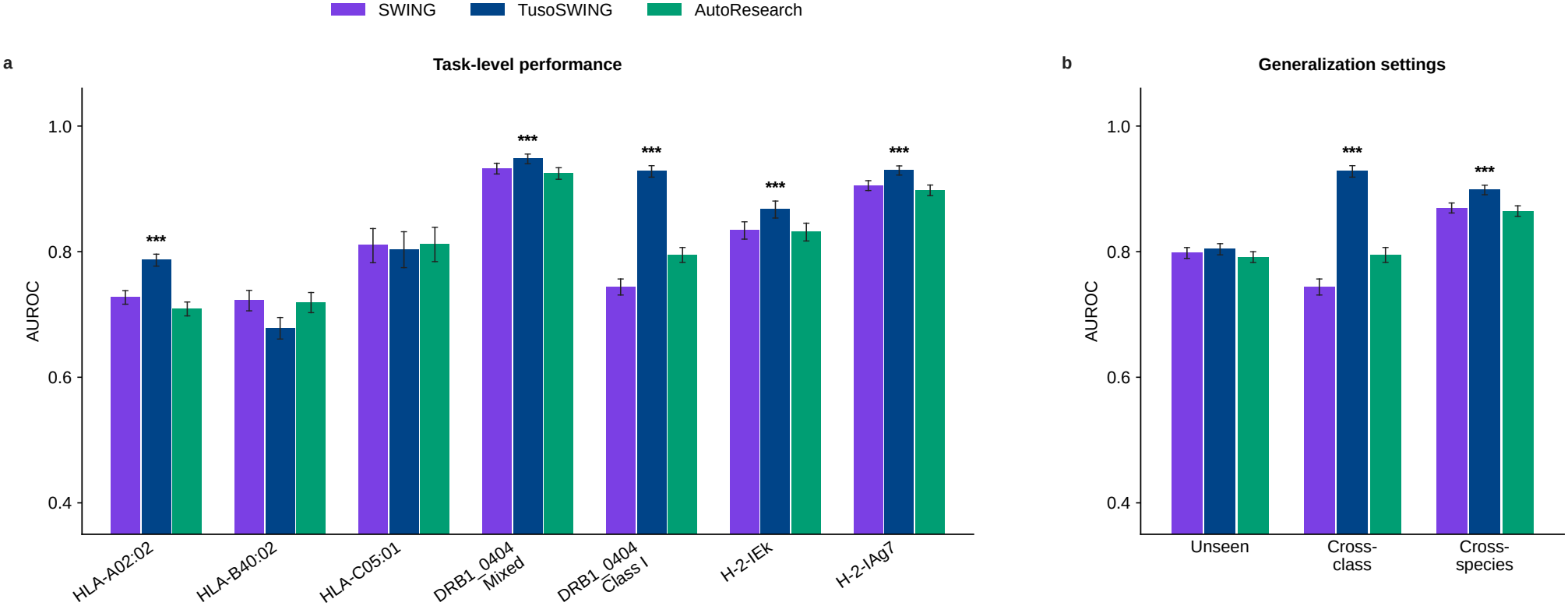
Comparison of TusoSWING, SWING, and AutoResearch across transfer tasks. **(a)** Area under the receiver operating characteristic curve (AUROC) for four unseen-target tasks, one Class I-to-Class II task, and two human-to-mouse tasks. Each group of bars denotes one task, and colors denote methods. **(b)** Mean AUROC within the unseen-target, cross-class, and cross-species settings, weighting tasks equally within each setting, as in Fig. 3c. Both panels exclude the development allele DRB1*01:02. AutoResearch used Claude 5 Sonnet and a $10 budget. Error bars for SWING and TusoSWING denote 95% confidence intervals from 10,000 paired peptide-cluster bootstrap samples. Stars indicate paired differences between TusoSWING and SWING in two-sided normal-approximation tests with bootstrap standard errors (*, *P* < 0.05; **, *P* < 0.01; ***, *P* < 0.001). SWING and TusoSWING AUROCs for the individual tasks and three evaluation settings are summarized in Supp. Table 4; development trajectories are shown in Supp. Fig. 11.

**Supplementary Figure 7.**
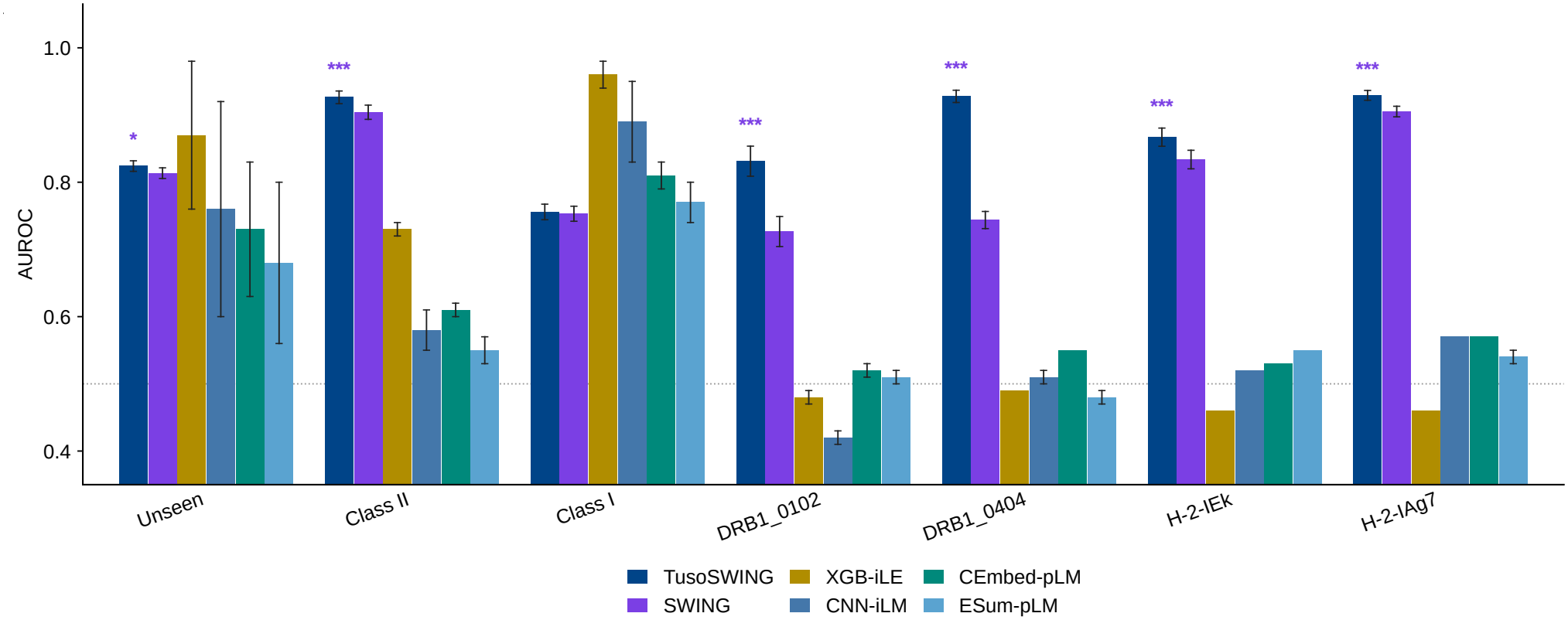
Comparison of peptide-MHC predictors in the original SWING evaluation settings. AUROC for TusoSWING, SWING, XGB-iLE, CNN-iLM, CEmbed-pLM, and ESum-pLM across the evaluation groups used in the original SWING study. Colors denote methods. These groups include the development allele DRB1*01:02, which is excluded from the primary evaluation in Fig. 3c and Supp. Fig. 6. Error bars for TusoSWING and SWING denote 95% paired peptide-cluster bootstrap confidence intervals. Stars indicate paired differences between TusoSWING and SWING in two-sided normal-approximation tests with bootstrap standard errors (*, *P* < 0.05; **, *P* < 0.01; ***, *P* < 0.001). SWING and TusoSWING summaries for these evaluation contexts are reported in Supp. Table 4.

**Supplementary Figure 8.**
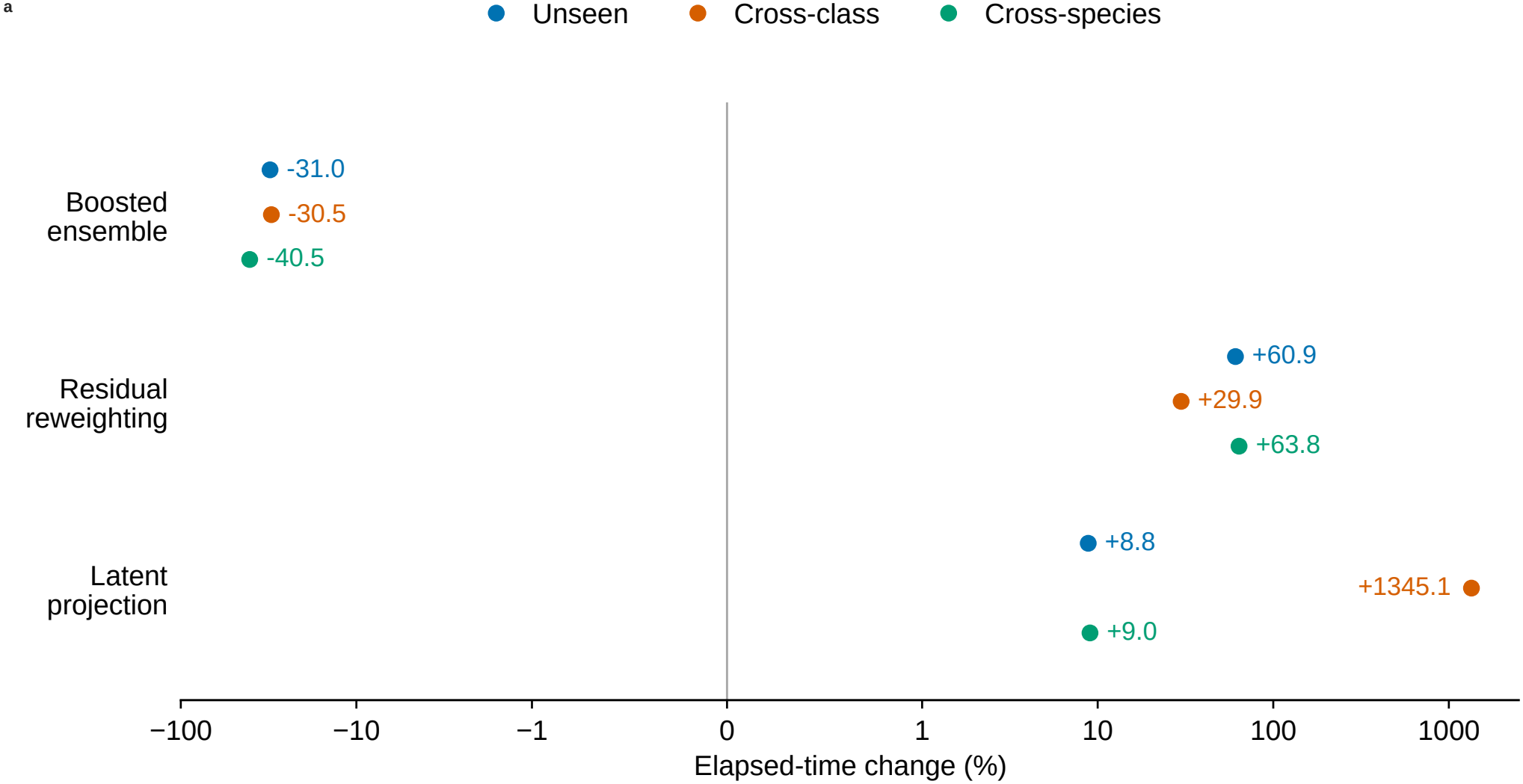
Runtime of TusoSWING after removal of individual model components. Percentage change in elapsed time relative to the complete TusoSWING model after replacing the boosted ensemble with logistic regression, removing residual reweighting, or removing latent projection. Each point denotes an equally weighted mean across tasks within one transfer setting; colors denote unseen-target, cross-class, and cross-species prediction. Negative values indicate faster execution of the modified method. The x-axis uses a symmetric logarithmic scale, the vertical line denotes unchanged runtime, and labels report the percentage changes. Corresponding accuracy ablations are shown in Fig. 3d.

**Supplementary Figure 9.**
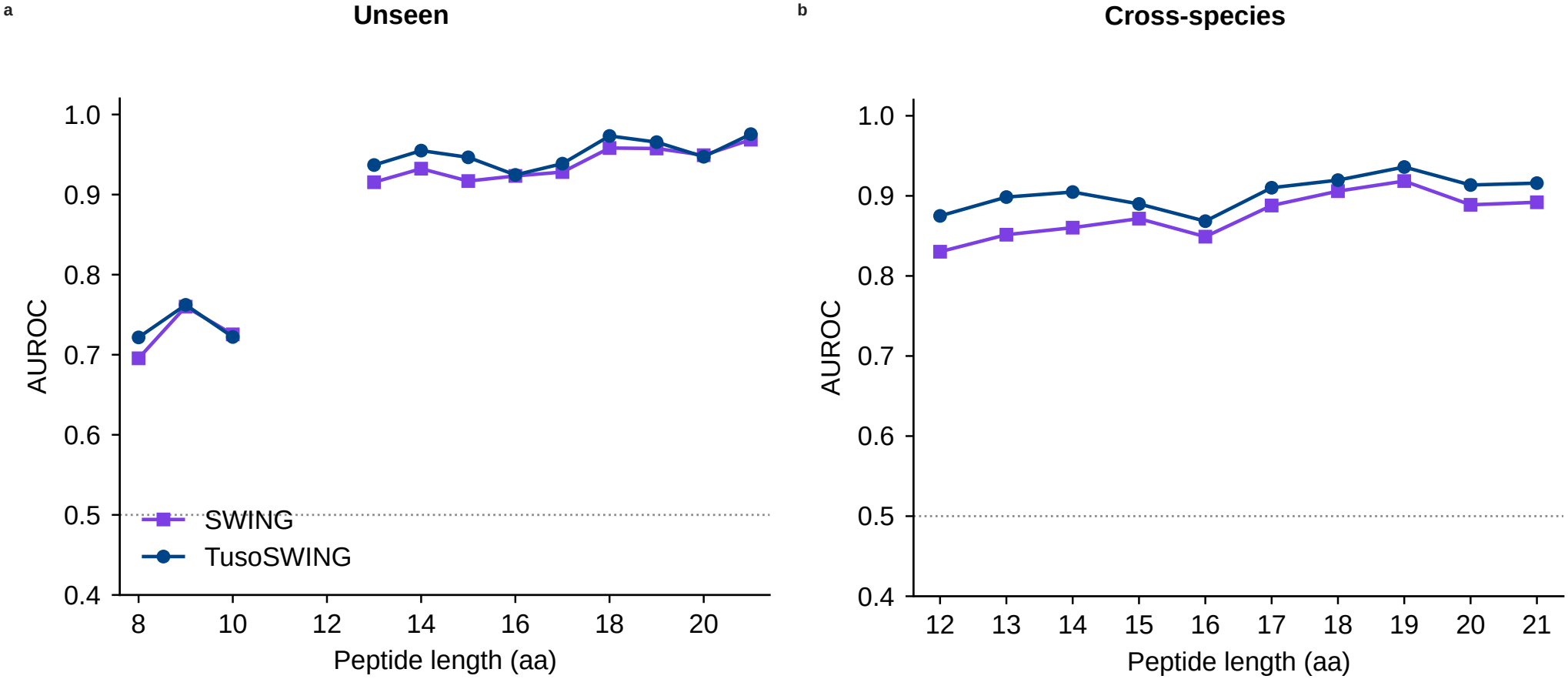
Peptide-length dependence of unseen-target and cross-species prediction. Same as Fig. 3e, but for **(a)** four unseen-target tasks and **(b)** two cross-species tasks. The x-axis denotes peptide length in amino acids, and the y-axis denotes mean AUROC. Purple squares denote SWING and blue circles denote TusoSWING. Each point averages equally over tasks containing both positive and negative peptides at that length; the eligible tasks can therefore differ between lengths. Both methods are evaluated on the same peptides at each length. Dashed lines denote AUROC = 0.5. The transfer tasks and their overall AUROCs are listed in Supp. Table 4.

**Supplementary Figure 10.**
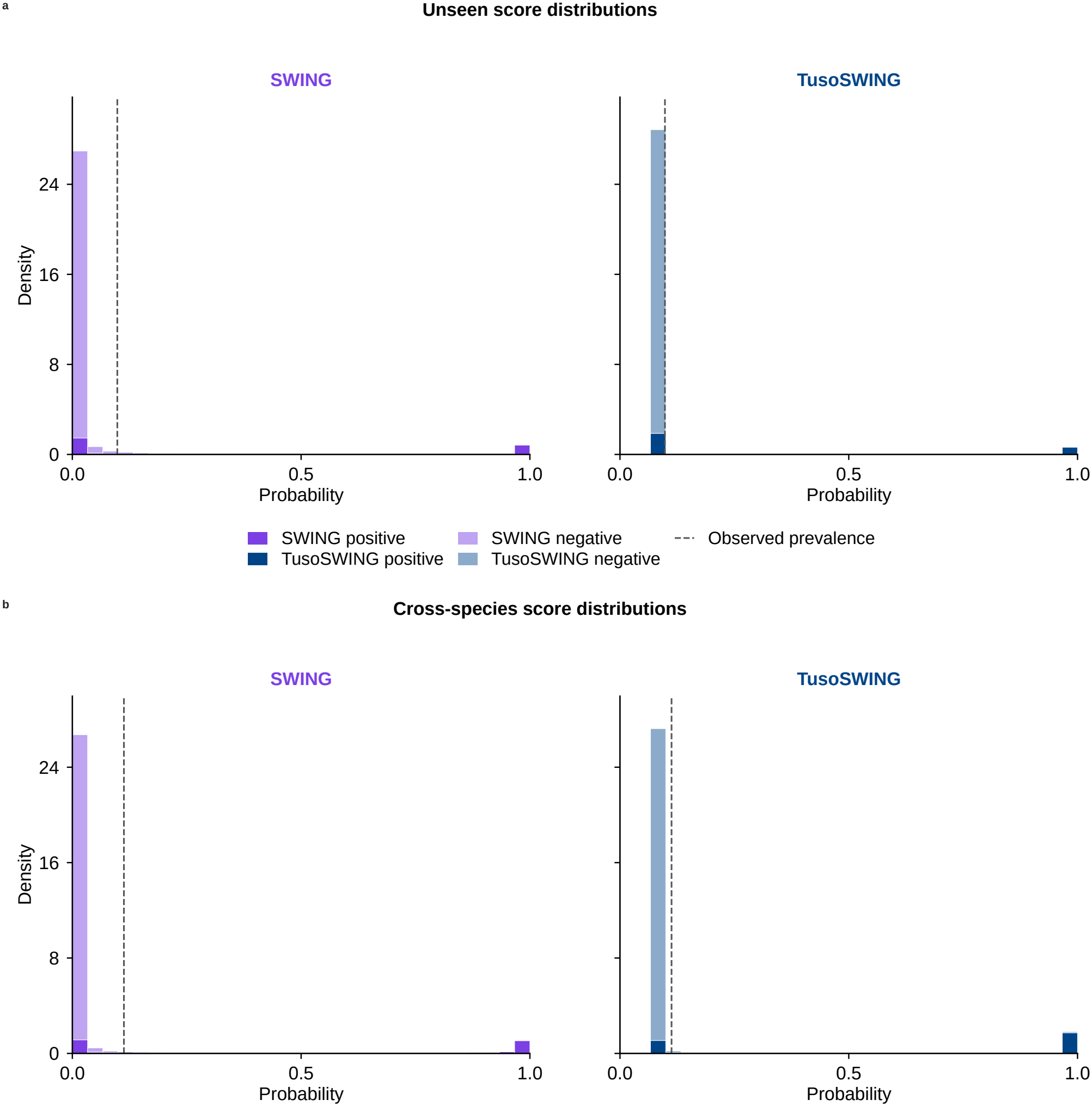
Prediction-score distributions for unseen-target and cross-species peptide-MHC binding. Same as Fig. 3f, but for **(a)** unseen-target and **(b)** cross-species prediction. Columns show SWING (left) and TusoSWING (right). The x-axis denotes predicted binding probability, and the y-axis denotes density. Dark and light colors denote positive and negative peptides, respectively. Histograms give equal weight to each task and have unit total area. Dashed vertical lines denote the task-weighted prevalence of positive peptides. Corresponding task-level AUROCs are reported in Supp. Fig. 6 and Supp. Table 4.

**Supplementary Figure 11.**
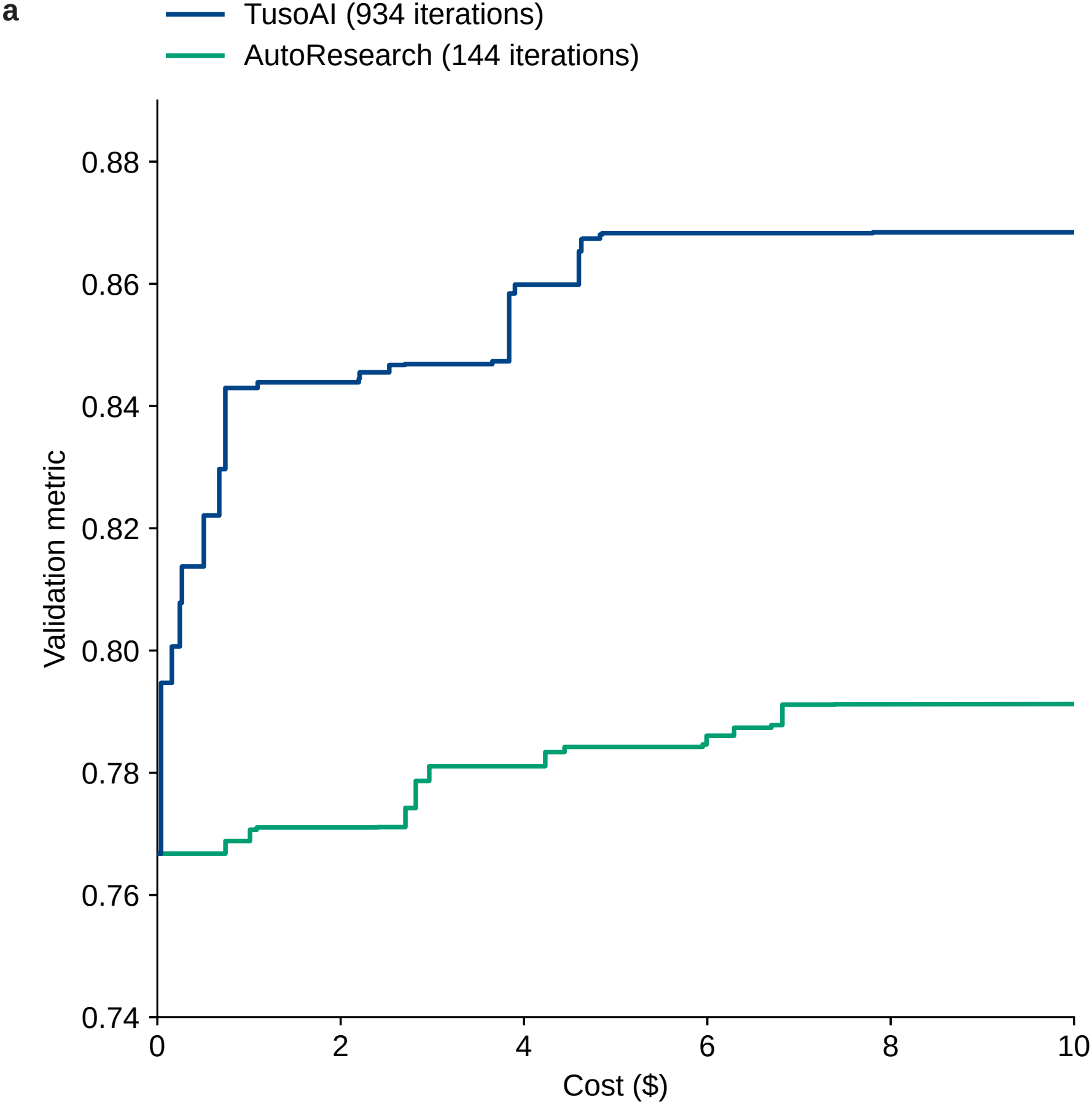
Development trajectories for the SWING prediction model. Comparison of TusoAI and AutoResearch under a $10 budget. The x-axis denotes cumulative language-model API cost in US dollars, and the y-axis denotes the development benchmark score. Blue and green lines denote TusoAI and AutoResearch, respectively; AutoResearch used Claude 5 Sonnet. Numbers in the legend denote development iterations. Evaluation results are reported in Fig. 3 and Supp. Fig. 6; SWING and TusoSWING task summaries are provided in Supp. Table 4.

**Supplementary Figure 12.**
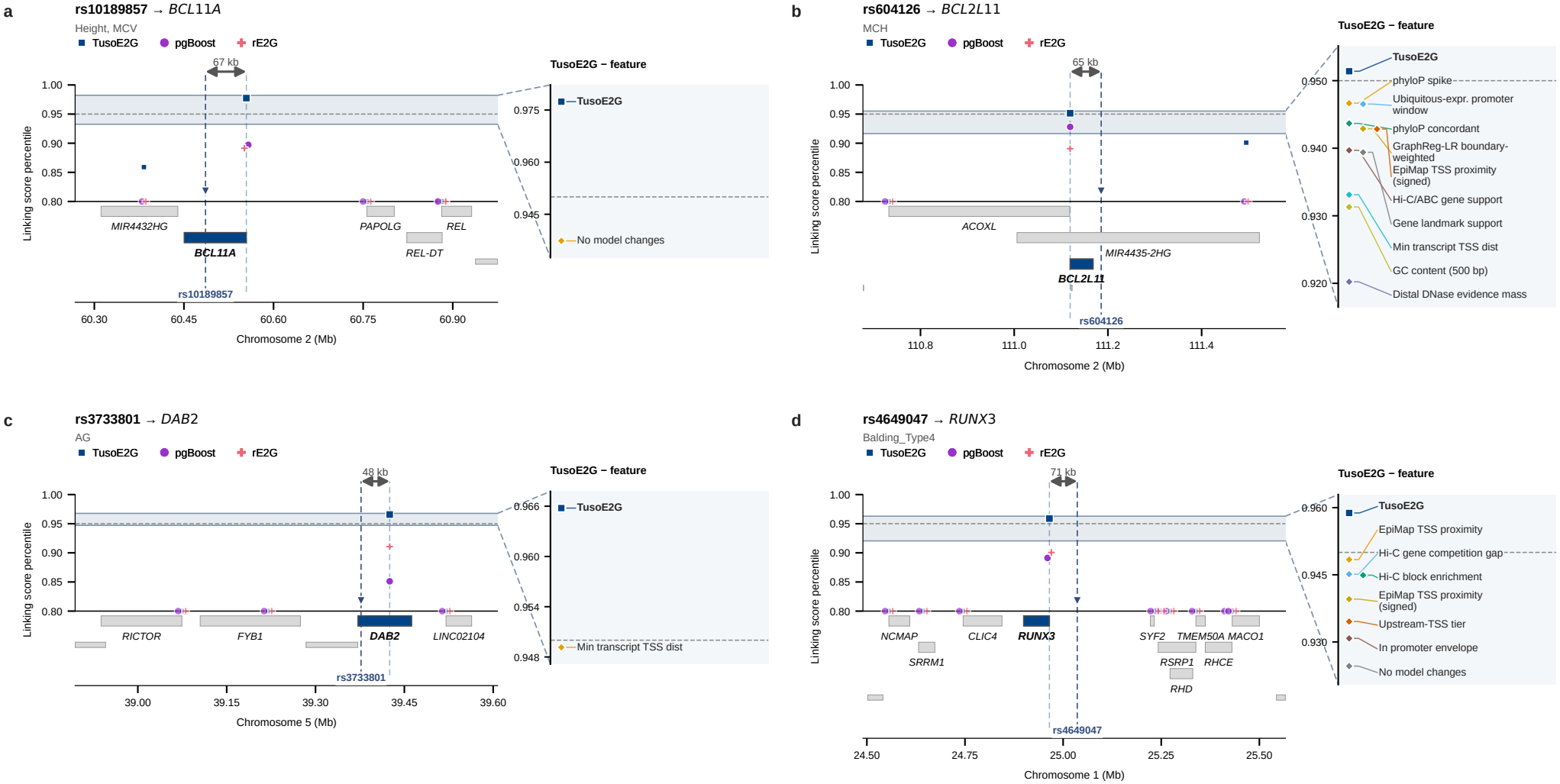
Additional examples of fine-mapped SNP-gene links prioritized by TusoE2G. Same as Fig. 4h,i, but for **(a)** rs10189857-*BCL11A*, **(b)** rs604126-*BCL2L11*, **(c)** rs3733801-*DAB2*, and **(d)** rs4649047-*RUNX3*, with SNP-to-transcription-start-site distances of 67,398, 64,710, 48,347, and 71,026 bp, respectively. The x-axis denotes genomic position in GRCh38, and the y-axis denotes the method-specific linking-score percentile. Blue, purple, and pink denote TusoE2G, pgBoost, and ENCODE-rE2G, respectively. Dashed horizontal lines mark the top 5% threshold defined across all eligible SNP-gene pairs at distances greater than 1 kb; colored marks along gene bodies identify links exceeding this threshold. Insets show the target-gene score for the complete TusoE2G model and after the indicated feature or model changes.

**Supplementary Figure 13.**
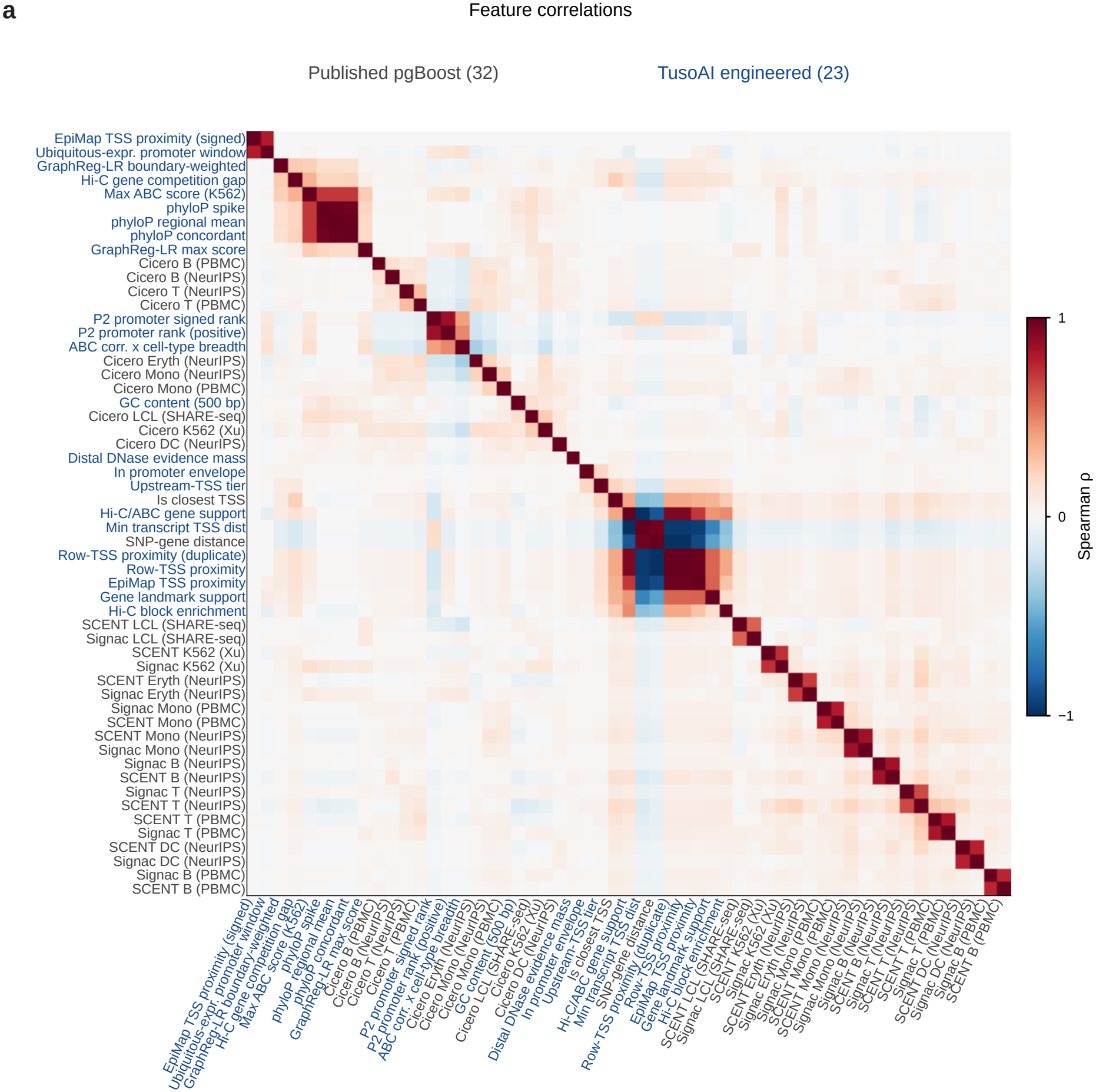
Correlations among TusoE2G predictors. Pairwise Spearman correlations among the 55 predictors used by TusoE2G. Rows and columns denote individual predictors; gray and blue annotation strips distinguish the 32 published pgBoost predictors from the 23 engineered predictors, respectively. Red and blue heatmap colors denote positive and negative correlations, respectively, with intensity indicating correlation magnitude. The predictor groups are described in Fig. 4b and Supp. Note 13. Selected ablation results are reported in Fig. 4f,g and Supp. Table 7.

**Supplementary Figure 14.**
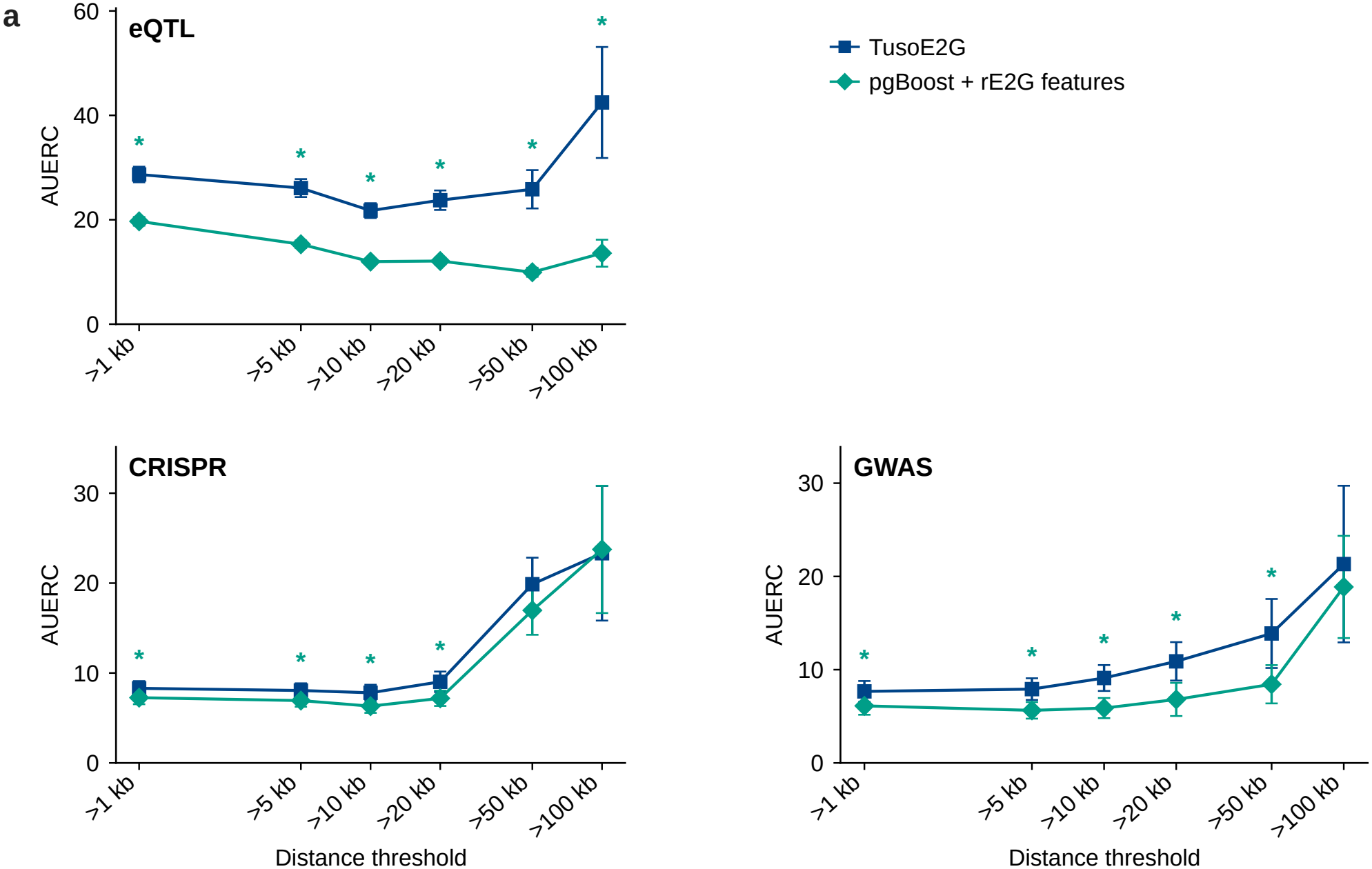
Comparison of TusoE2G with direct addition of ENCODE-rE2G features to pgBoost. Recall-weighted area under the enrichment-recall curve (AUERC) for TusoE2G (blue squares) and pgBoost augmented with ENCODE-rE2G annotations (green diamonds), evaluated on eQTL (top), CRISPR (bottom left), and GWAS (bottom right) benchmarks across all chromosomes. The augmented pgBoost model uses its 32 original predictors and 46 annotations from each of K562 and GM12878, for a total of 124 predictors. The x-axis denotes the minimum SNP-to-transcription-start-site distance. Predictions use leave-one-chromosome-out fitting. Error bars denote one standard error estimated by gene-cluster bootstrap resampling. Green stars indicate higher AUERC for TusoE2G in paired one-sided normal-approximation tests (*P* < 0.05). The TusoE2G feature representation is shown in Fig. 4b.

**Supplementary Figure 15.**
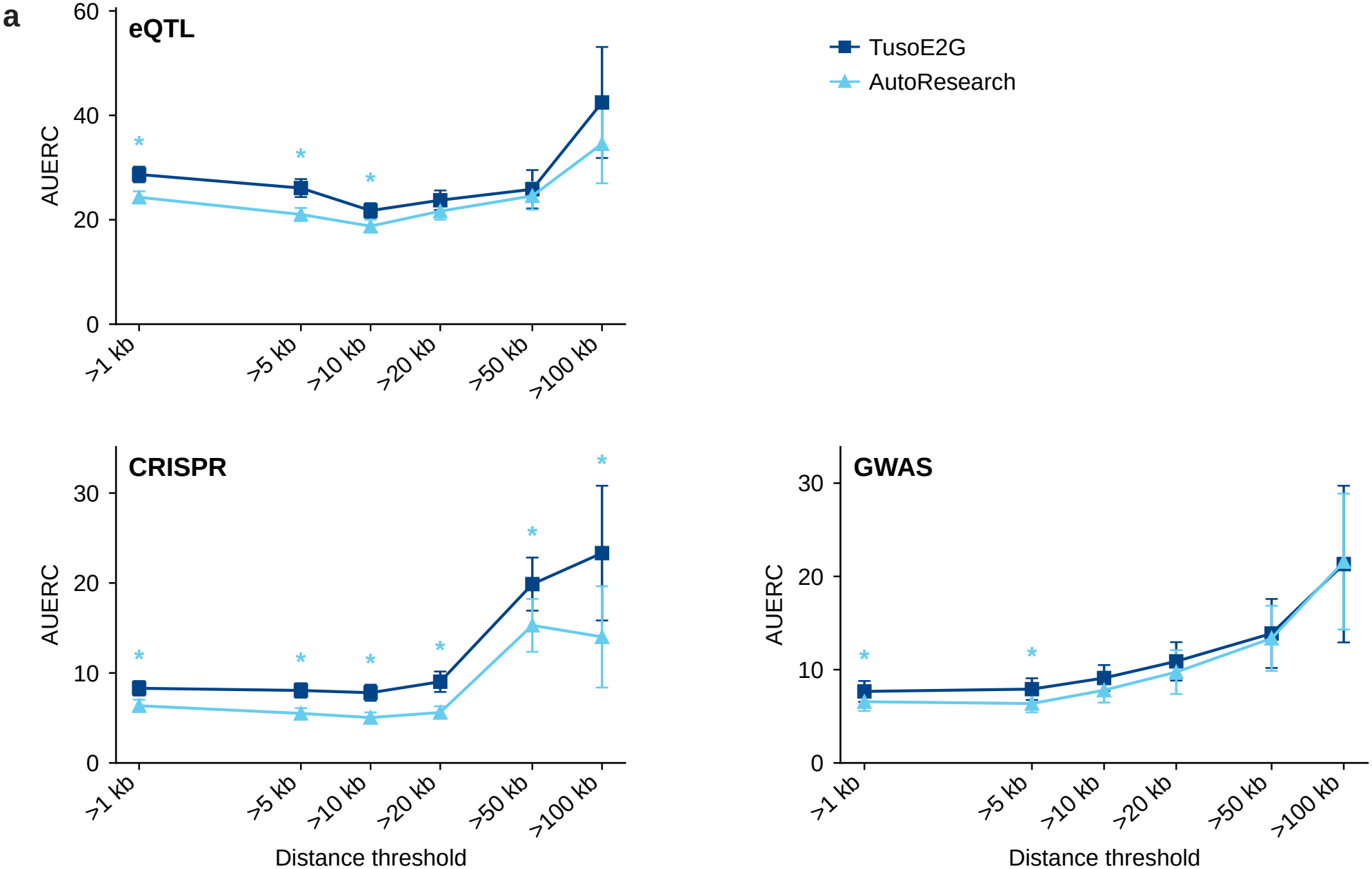
Comparison of TusoE2G with an enhancer-gene linking method developed by AutoResearch. AUERC for TusoE2G (blue squares) and AutoResearch (light-blue triangles), evaluated on eQTL (top), CRISPR (bottom left), and GWAS (bottom right) benchmarks across all chromosomes. AutoResearch received a $100 budget and instructions to consider the auxiliary data files together; inputs derived from competing methods’ predictions were excluded. The x-axis denotes the minimum SNP-to-transcription-start-site distance. Predictions use leave-one-chromosome-out fitting. Error bars denote one standard error estimated by gene-cluster bootstrap resampling. Stars indicate higher AUERC for TusoE2G in paired one-sided normal-approximation tests (*P* < 0.05). Development trajectories and data usage are reported in Supp. Fig. 21.

**Supplementary Figure 16.**
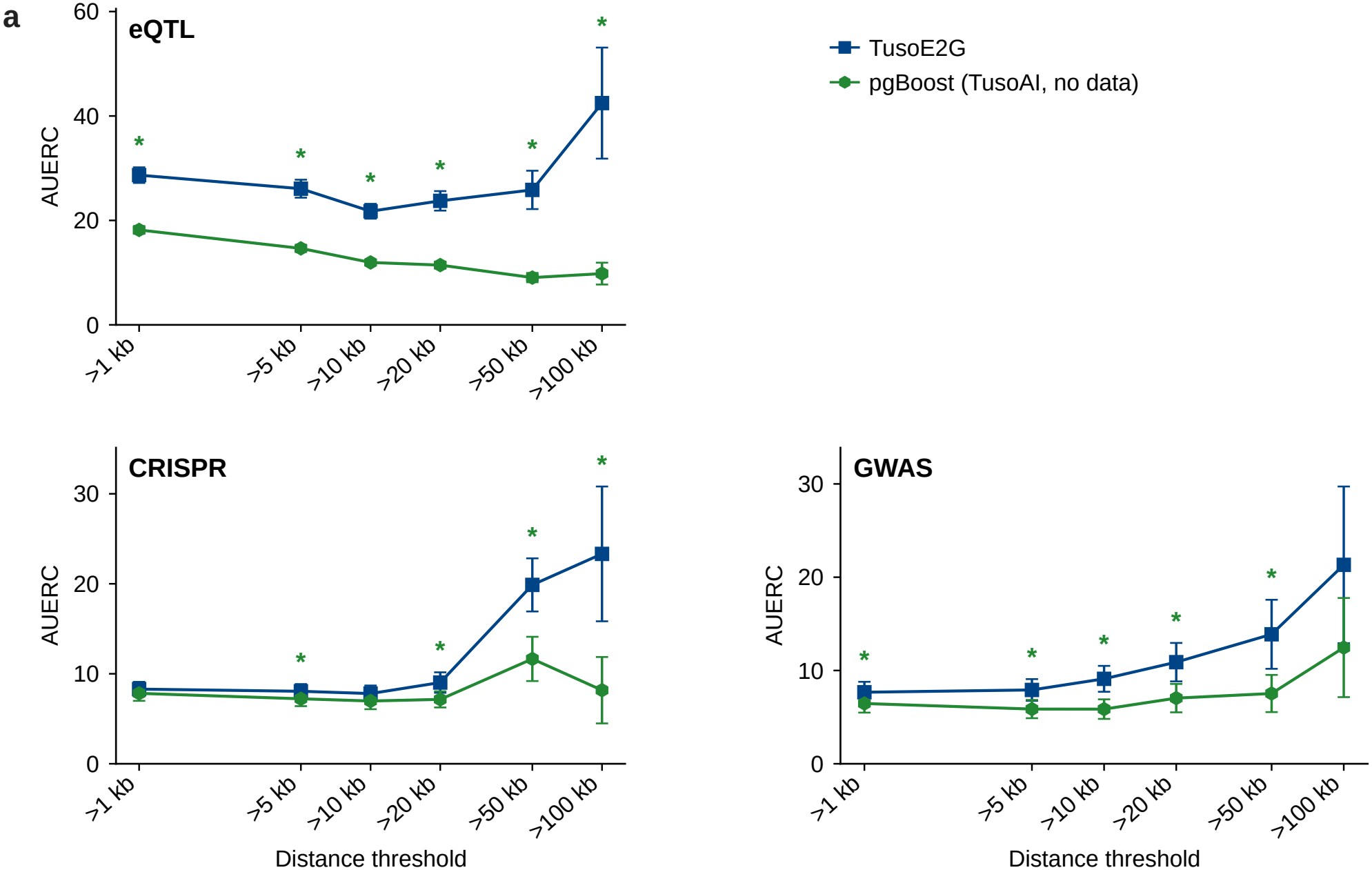
Contribution of auxiliary predictors to TusoE2G performance. AUERC for the complete TusoE2G model (blue squares) and the same ensemble architecture using only the 32 original pgBoost predictors (green circles). Results are shown for eQTL (top), CRISPR (bottom left), and GWAS (bottom right) benchmarks across all chromosomes. The x-axis denotes the minimum SNP-to-transcription-start-site distance. Both models use leave-one-chromosome-out fitting. Error bars denote one standard error estimated by gene-cluster bootstrap resampling. Green stars indicate higher AUERC for the complete model in paired one-sided normal-approximation tests (*P* < 0.05). Selected feature ablations are reported in Fig. 4f,g and Supp. Table 7.

**Supplementary Figure 17.**
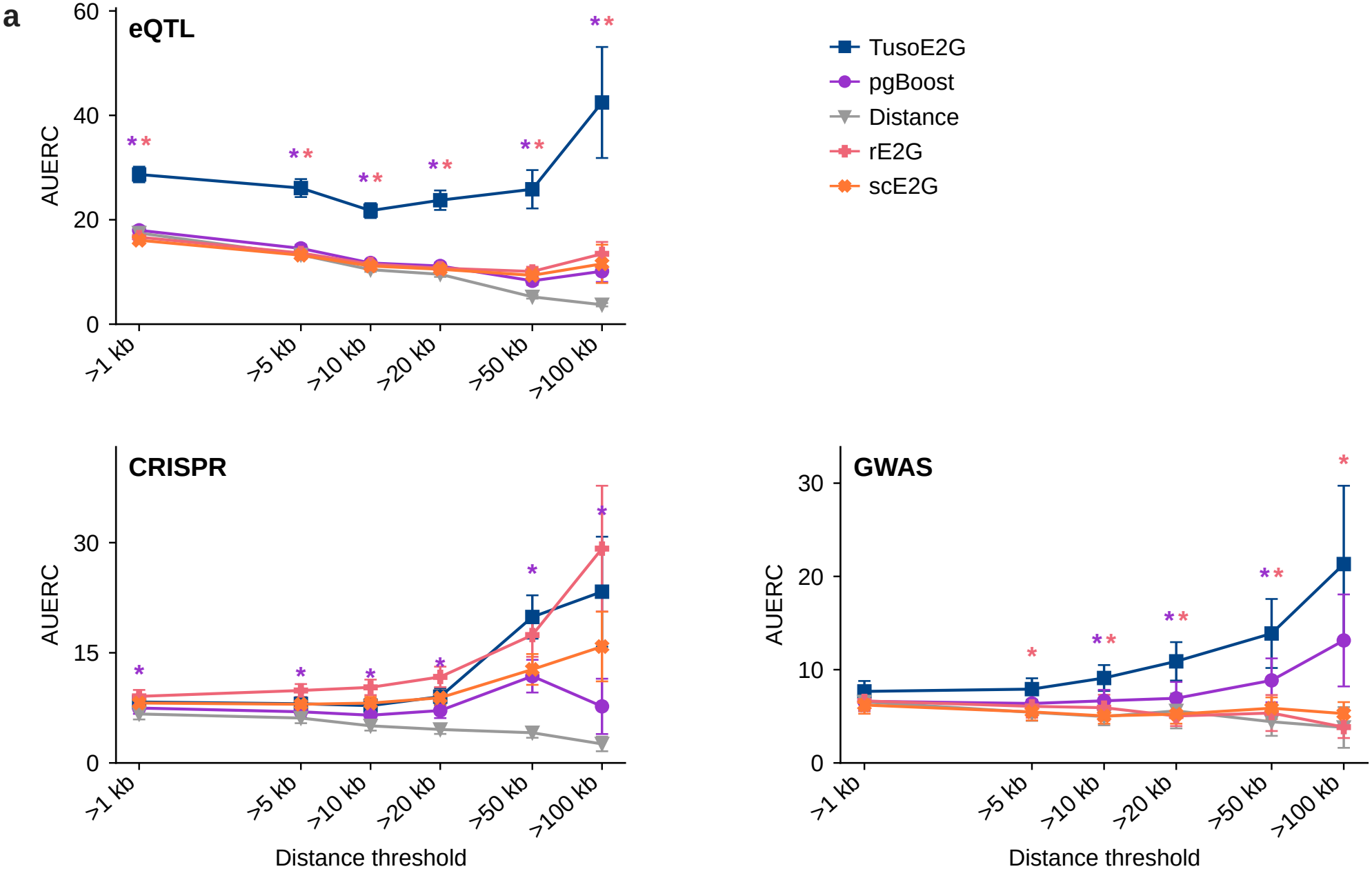
Comparison of enhancer-gene linking methods across all chromosomes. Same as Fig. 4c-e, but including all chromosomes for the eQTL and CRISPR evaluations and adding distance-based prioritization and scE2G as comparators. Colors denote TusoE2G, pgBoost, distance-based prioritization, ENCODE-rE2G, and scE2G. Plots show eQTL (top), CRISPR (bottom left), and GWAS (bottom right) performance. The x-axis denotes the minimum SNP-to-transcription-start-site distance, and the y-axis denotes AUERC. Predictions follow the leave-one-chromosome-out protocol. Error bars denote one standard error estimated by gene-cluster bootstrap resampling. Purple and pink stars indicate higher AUERC for TusoE2G than pgBoost and ENCODE-rE2G, respectively, in paired one-sided normal-approximation tests (*P* < 0.05).

**Supplementary Figure 18.**
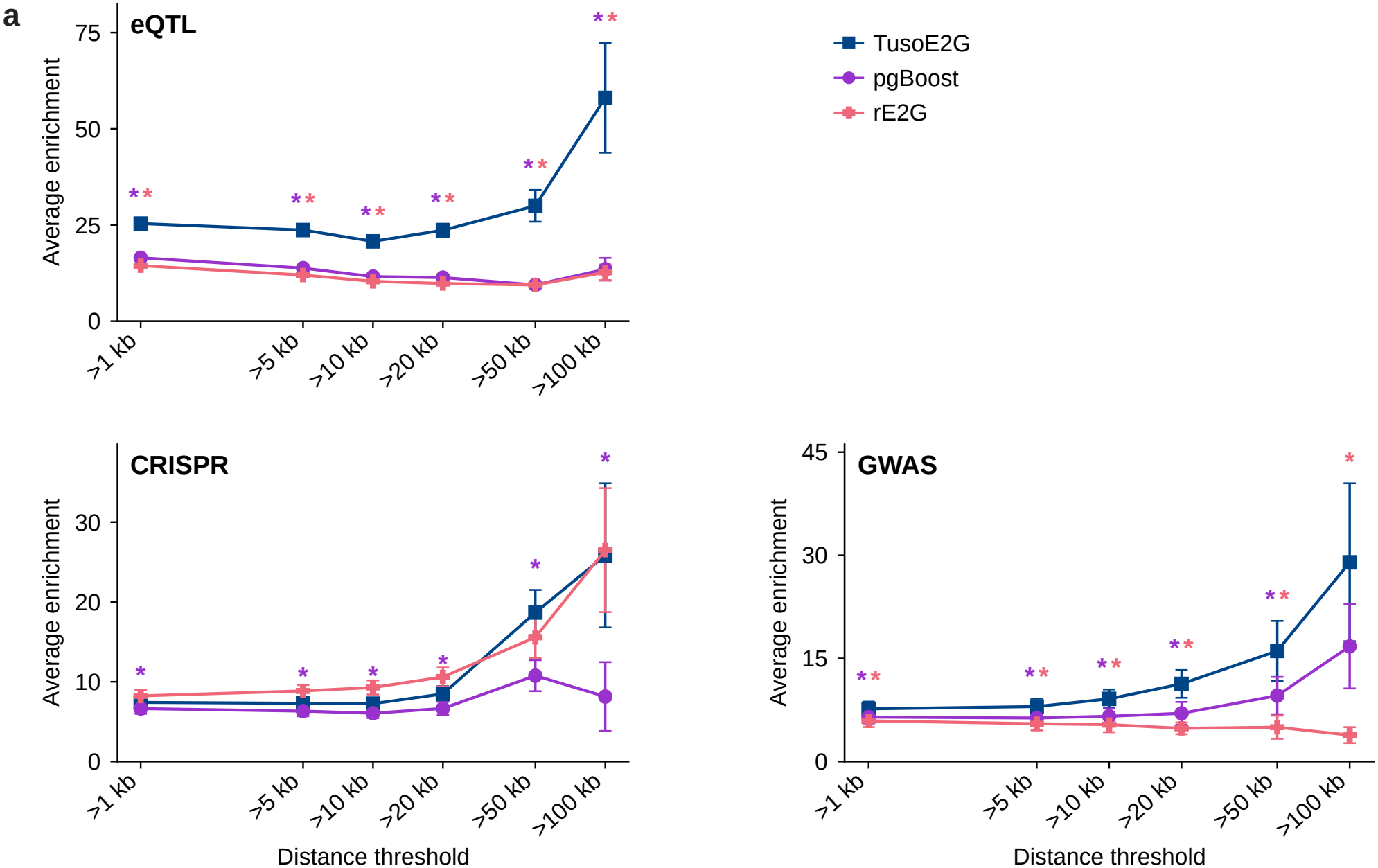
Comparison of enhancer-gene linking methods using average enrichment. Same all-chromosome evaluation as Supp. Fig. 17, but comparing TusoE2G, pgBoost, and ENCODE-rE2G using average enrichment instead of AUERC. Plots show eQTL (top), CRISPR (bottom left), and GWAS (bottom right) performance. The x-axis denotes the minimum SNP-to-transcription-start-site distance. Within each benchmark and distance threshold, enrichment is averaged over the same recall interval for all methods, from 0.01 to the maximum recall attained by ENCODE-rE2G. Error bars denote one standard error estimated by gene-cluster bootstrap resampling. Purple and pink stars indicate higher average enrichment for TusoE2G than pgBoost and ENCODE-rE2G, respectively, in paired one-sided normal-approximation tests (*P* < 0.05).

**Supplementary Figure 19.**
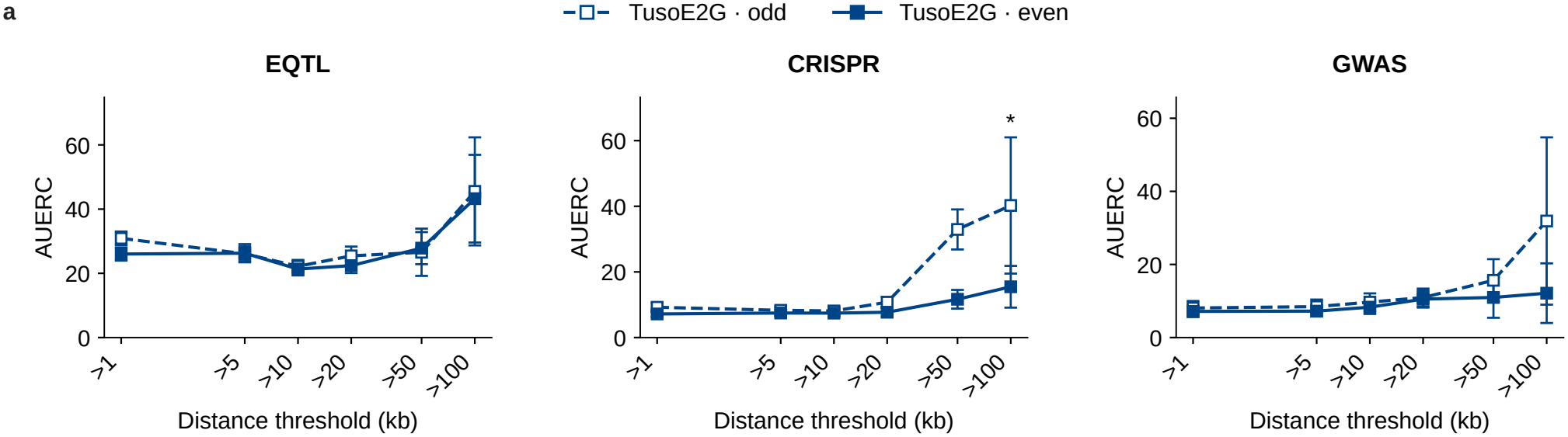
Comparison of TusoE2G performance between odd and even chromosomes. AUERC for eQTL (left), CRISPR (middle), and GWAS (right) benchmarks, computed separately on odd and even chromosomes. Open squares with dashed lines denote odd chromosomes; filled squares with solid lines denote even chromosomes. Both groups are subsets of the same leave-one-chromosome-out predictions. The x-axis denotes the minimum SNP-to-transcription-start-site distance. Error bars denote one standard error estimated by gene-cluster bootstrap resampling. Black stars indicate differences between chromosome groups in two-sided normal-approximation tests (*P* < 0.05). Comparisons with pgBoost and ENCODE-rE2G within each chromosome group are reported in Supp. Fig. 20.

**Supplementary Figure 20.**
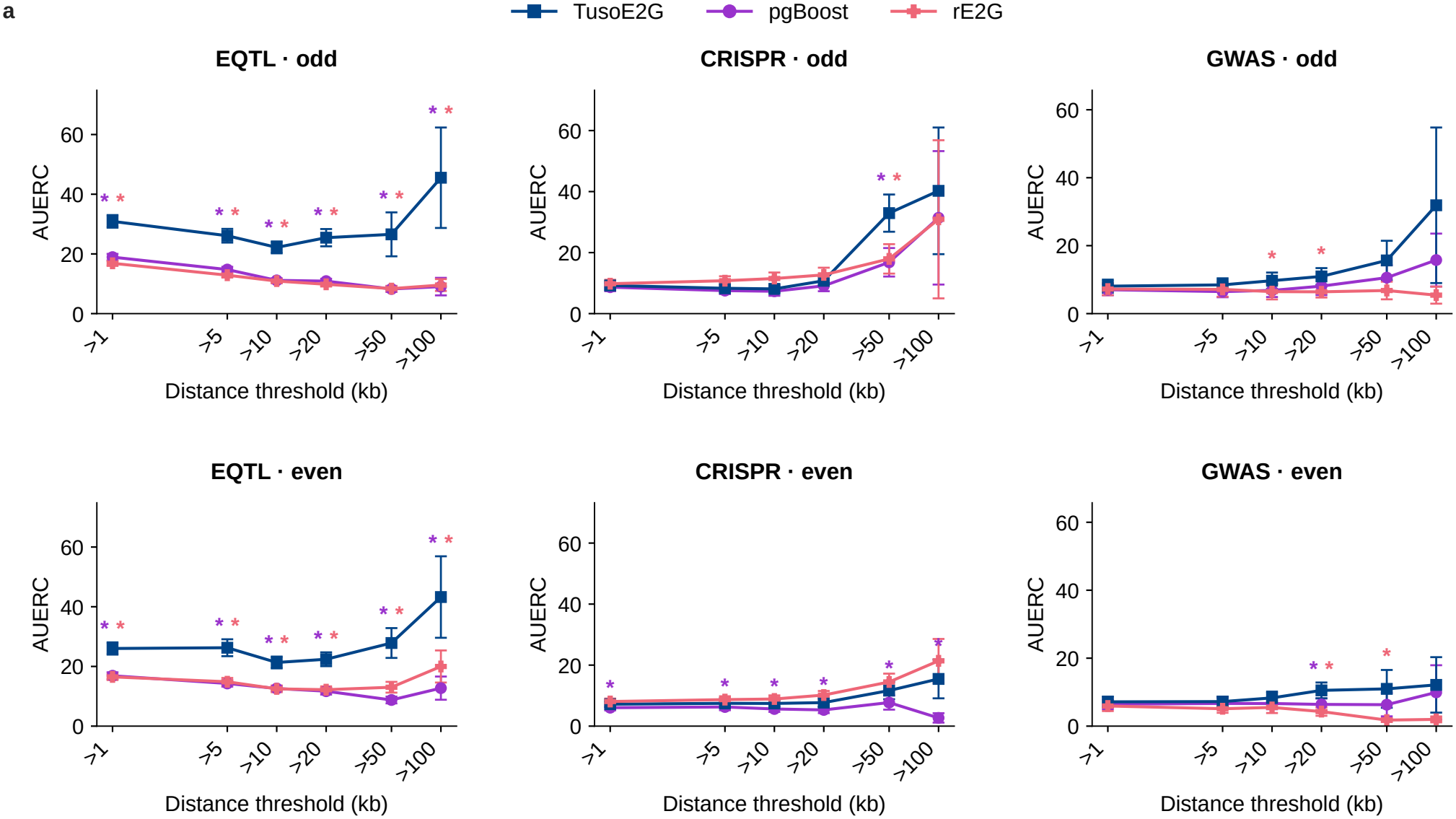
Comparison of enhancer-gene linking methods within odd and even chromosomes. AUERC for TusoE2G (blue), pgBoost (purple), and ENCODE-rE2G (pink), computed separately on odd chromosomes (top row) and even chromosomes (bottom row). Columns denote eQTL, CRISPR, and GWAS benchmarks. The x-axis denotes the minimum SNP-to-transcription-start-site distance; y-axis scales are matched between chromosome groups within each benchmark. Each chromosome group is selected from the same leave-one-chromosome-out predictions. Error bars denote one standard error estimated by gene-cluster bootstrap resampling. Purple and pink stars indicate higher AUERC for TusoE2G than pgBoost and ENCODE-rE2G, respectively, within the same chromosome group in paired one-sided normal-approximation tests (*P* < 0.05). Between-group comparisons for TusoE2G are reported in Supp. Fig. 19.

**Supplementary Figure 21.**
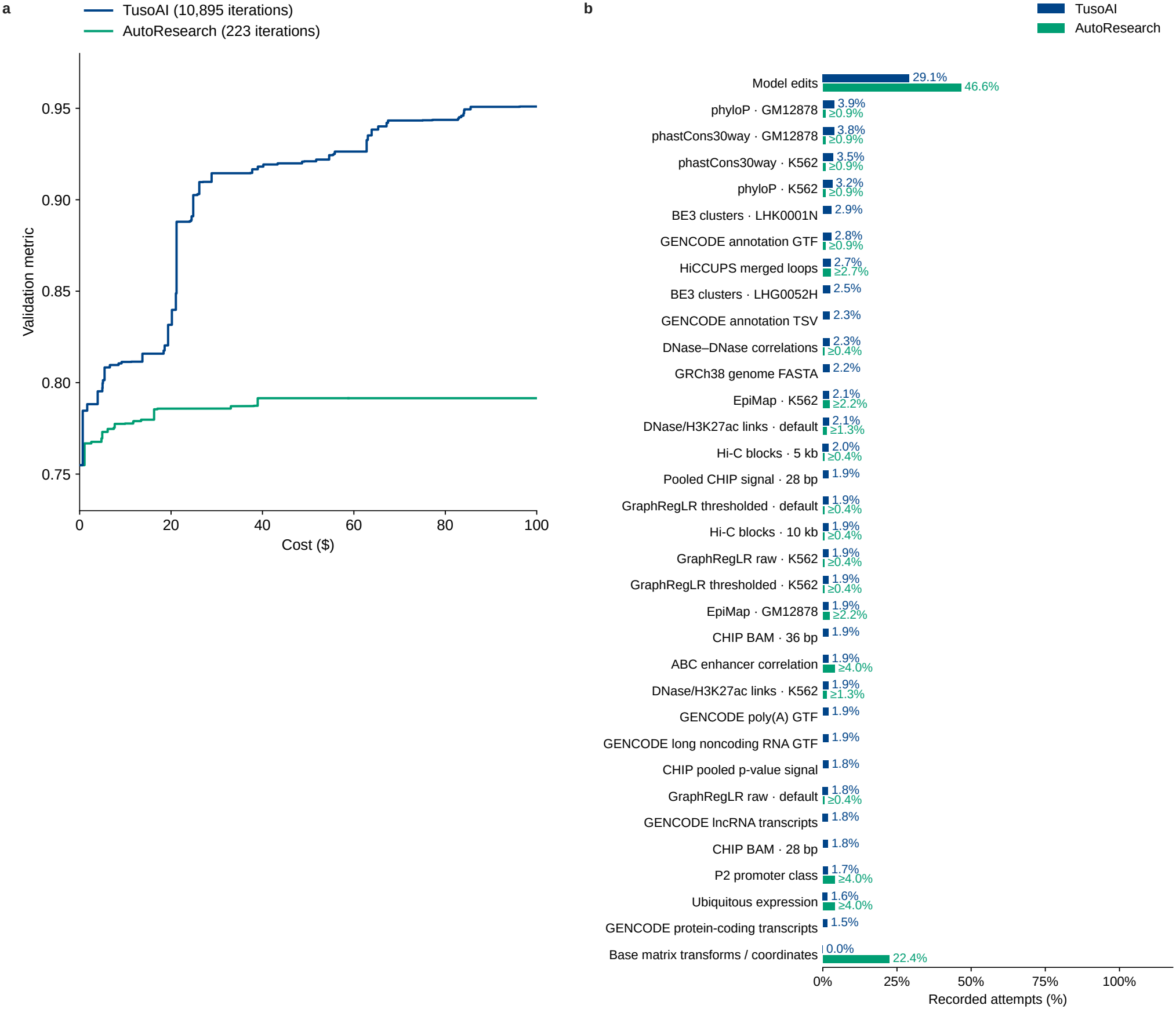
Development trajectories and data usage for enhancer-gene linking. **(a)** Development benchmark performance for TusoAI and AutoResearch under a $100 budget. The x-axis denotes cumulative language-model API cost in US dollars, and the y-axis denotes the development benchmark score. Numbers in the legend denote development iterations. **(b)** Percentages of development attempts involving model changes or the indicated data sources. Rows denote model changes or data sources, and the x-axis denotes the percentage of attempts; ≥ denotes a lower bound. Blue and green denote TusoAI and AutoResearch, respectively, in both panels. Evaluation results are reported in Fig. 4 and Supp. Fig. 15.

**Supplementary Figure 22.**
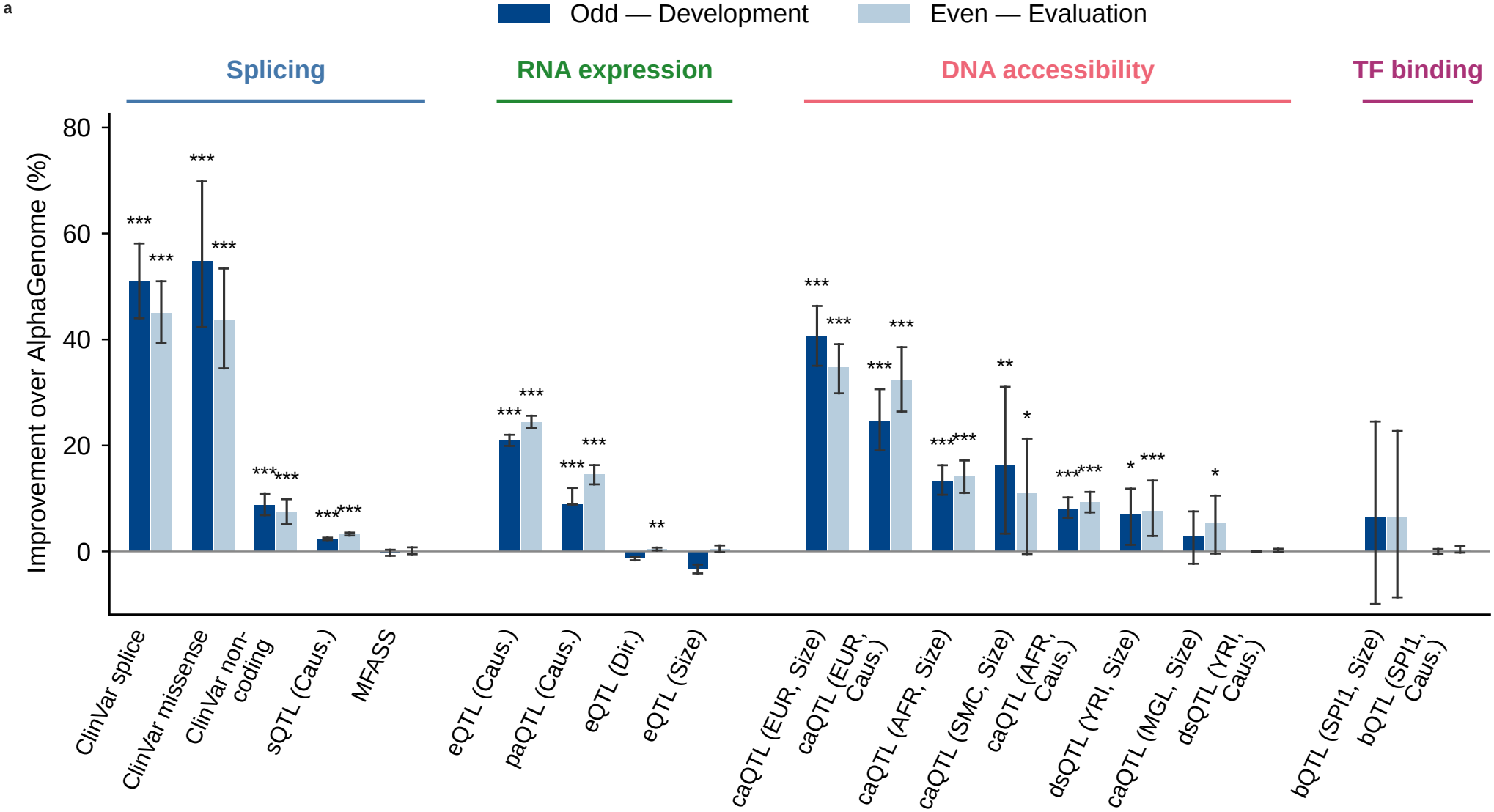
TusoVEP performance in development and evaluation chromosome partitions. **(a)** Relative improvement over AlphaGenome across 19 benchmarks, using development chromosomes (dark blue) and evaluation chromosomes (light blue). Development comprises odd-numbered chromosomes; evaluation comprises even-numbered chromosomes. Both partitions use predictions from the same nested chromosome-grouped cross-validation procedure. Relative improvement is 100(*s*_TusoVEP_ −*s*_AlphaGenome_)/ |*s*_AlphaGenome_ |, where *s* is the benchmark-specific score. Error bars denote 95% confidence intervals from 1,000 paired variant-level bootstrap samples. Stars indicate one-sided bootstrap tests of improvement over AlphaGenome within each partition (*, *P* < 0.05; **, *P* < 0.01; ***, *P* < 0.001). Benchmark definitions and prediction counts are reported in Supp. Table 8. The evaluation-partition results are also shown in Fig. 5c.

**Supplementary Figure 23.**
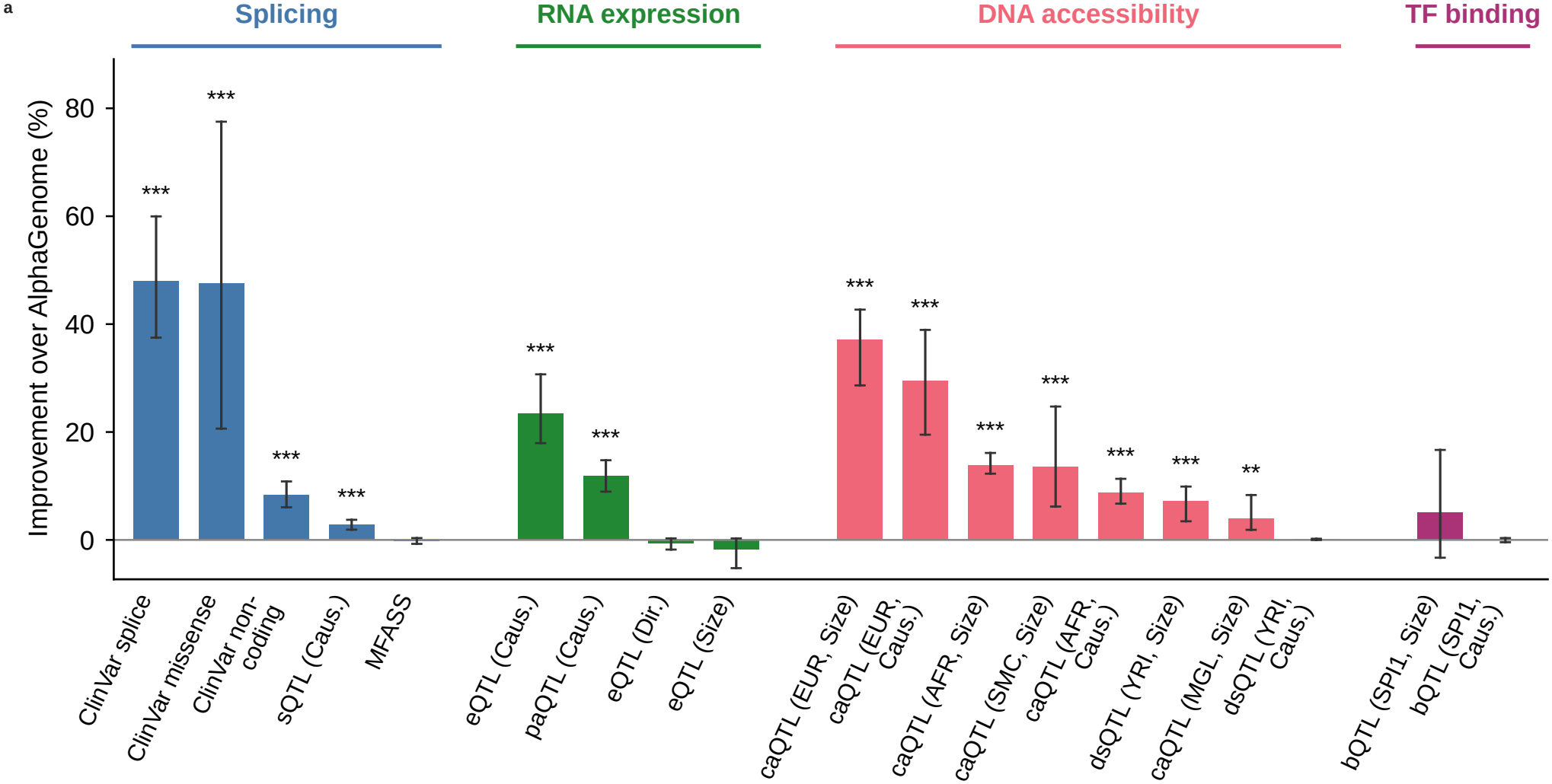
TusoVEP performance across all chromosomes. **(a)** Relative improvement over AlphaGenome across 19 benchmarks, combining all available chromosomes. Bars show percentage improvements in the benchmark-specific metrics, with count-weighted aggregation across tissues where applicable. Colors distinguish the benchmark categories indicated above the plot. Error bars denote 95% confidence intervals from 1,000 paired chromosome-cluster bootstrap samples. Stars indicate one-sided bootstrap tests of improvement over AlphaGenome (*, *P* < 0.05; **, *P* < 0.01; ***, *P* < 0.001). The corresponding raw scores are reported in Supp. Fig. 24; benchmark definitions and prediction counts are reported in Supp. Table 8.

**Supplementary Figure 24.**
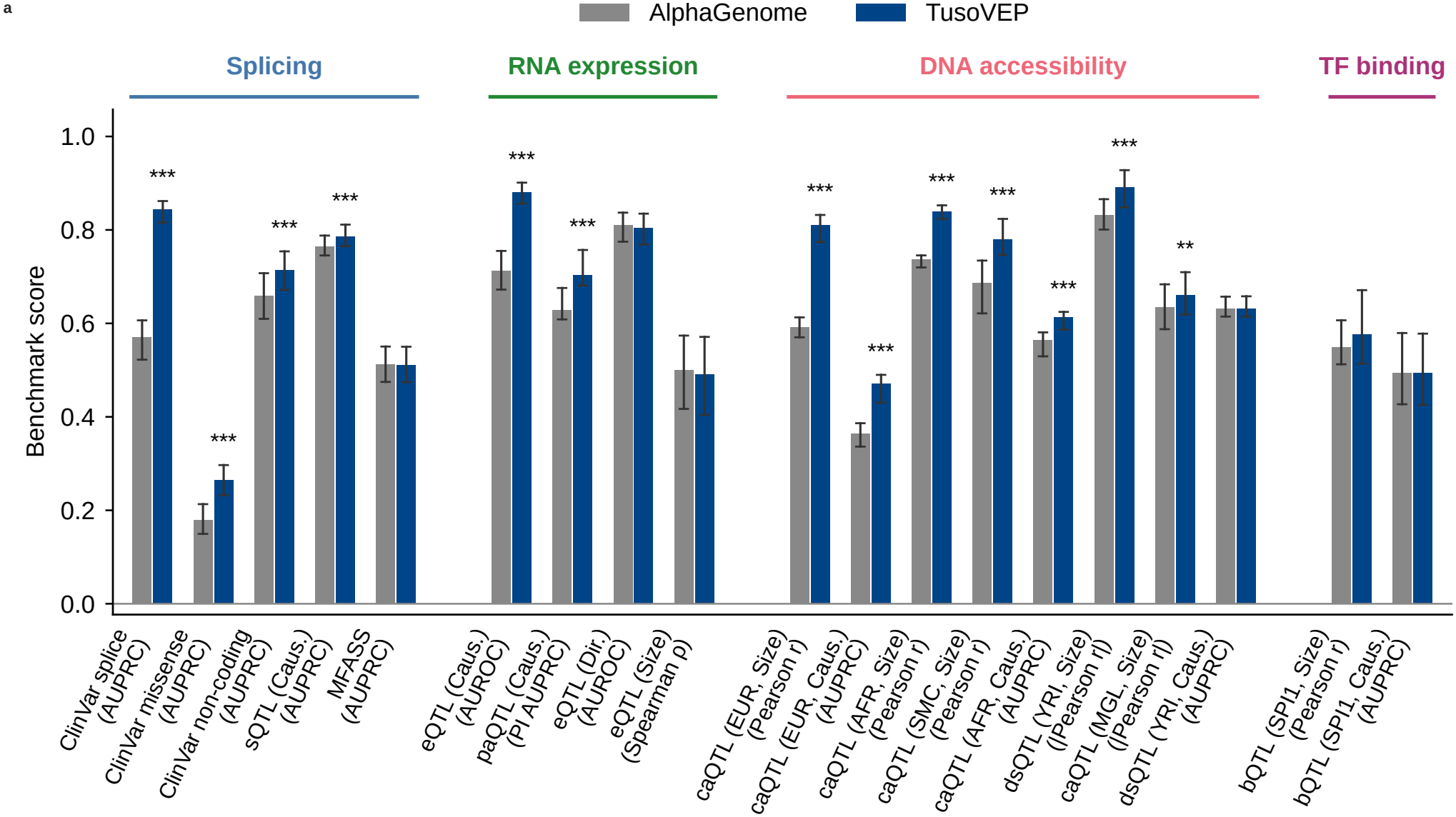
Raw benchmark scores for AlphaGenome and TusoVEP. **(a)** AlphaGenome (gray) and TusoVEP (blue) scores across the 19 all-chromosome benchmarks in Supp. Fig. 23. Each pair of bars reports the metric indicated below the benchmark name. Error bars denote 95% confidence intervals from 1,000 paired chromosome-cluster bootstrap samples. Stars indicate one-sided bootstrap tests of improvement over AlphaGenome (*, *P* < 0.05; **, *P* < 0.01; ***, *P* < 0.001). Benchmark definitions and prediction counts are reported in Supp. Table 8.

**Supplementary Figure 25.**
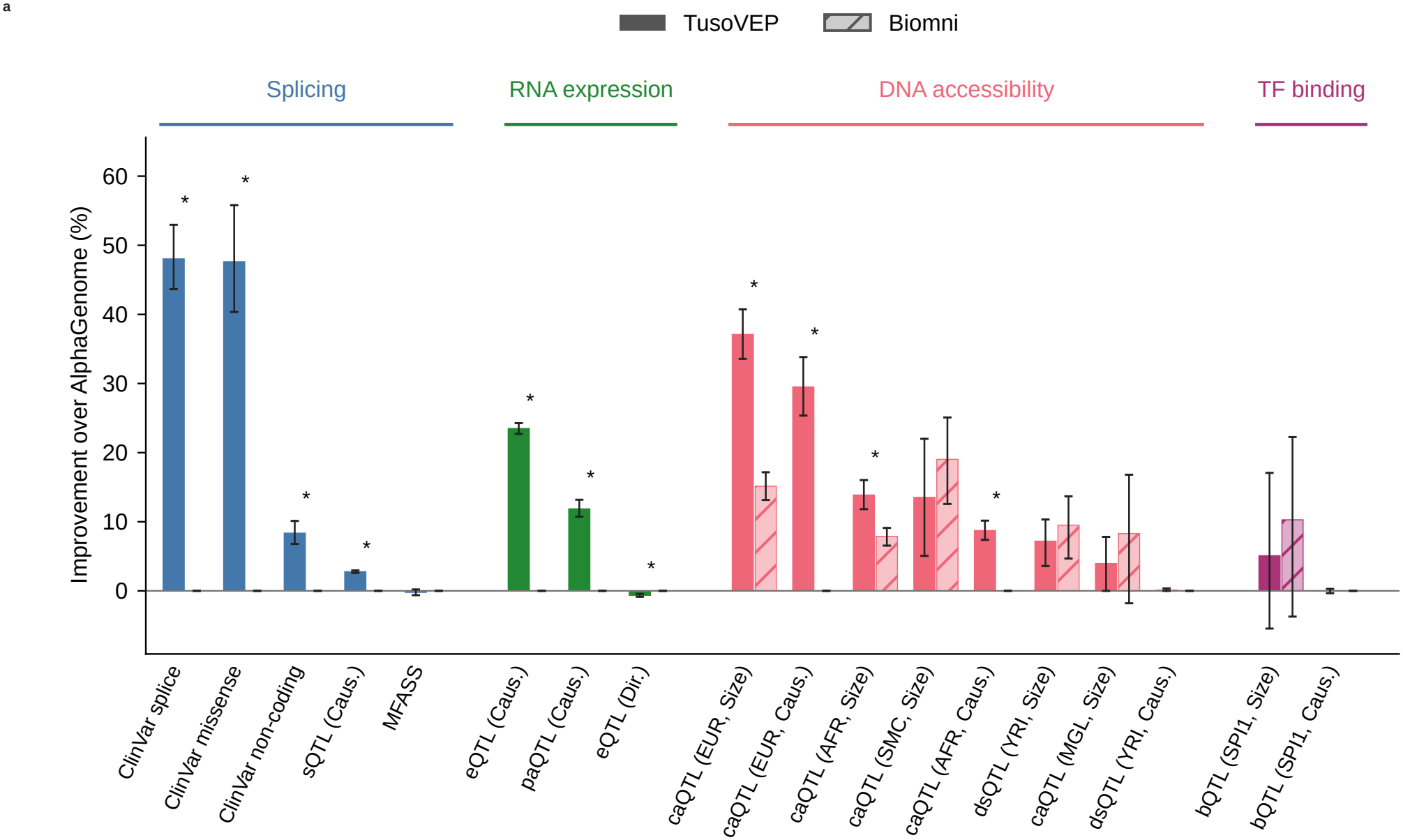
Comparison of TusoVEP and Biomni across variant-effect prediction benchmarks. **(a)** Relative improvement over AlphaGenome for TusoVEP (solid bars) and Biomni (hatched bars) across 19 benchmarks. Biomni was run for 500 iterations. Results combine all available chromosomes. Effect-size scores use absolute Pearson correlation for the microglial caQTL and Yoruba dsQTL benchmarks. Colors distinguish the benchmark categories indicated above the plot. Error bars denote 95% confidence intervals from variant-level bootstrap resampling. A star marks the higher-scoring method when the two confidence intervals do not overlap. Benchmark definitions are reported in Supp. Table 8.

**Supplementary Figure 26.**
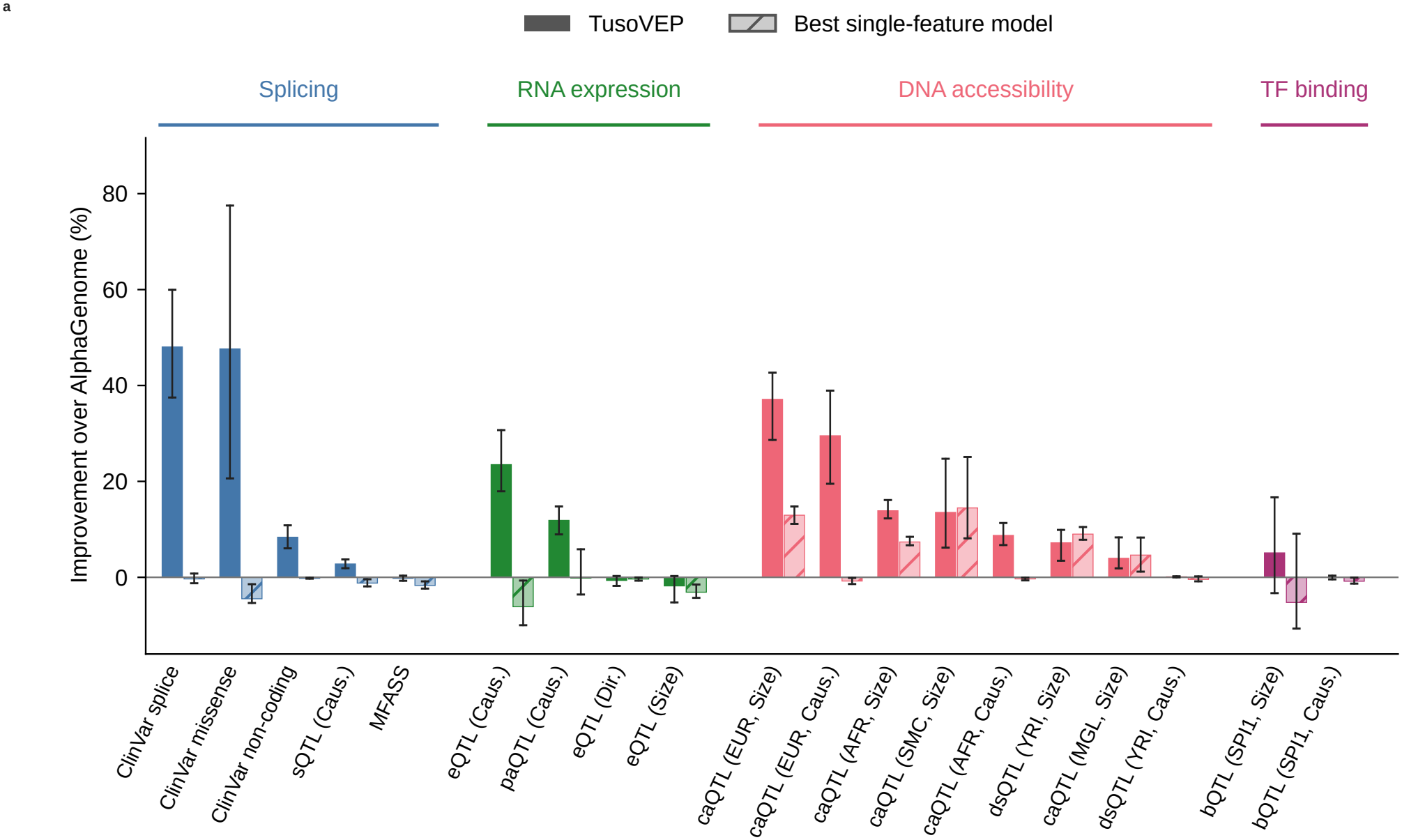
Comparison of TusoVEP with supervised models using only AlphaGenome scores. **(a)** Relative improvement over AlphaGenome for TusoVEP (solid bars) and the best of five supervised single-feature models (hatched bars) across 19 benchmarks. The single-feature models use only the published AlphaGenome variant score; TusoVEP additionally uses genomic annotations and context features. Colors distinguish the benchmark categories indicated above the plot. Benchmark definitions are reported in Supp. Table 8.

**Supplementary Figure 27.**
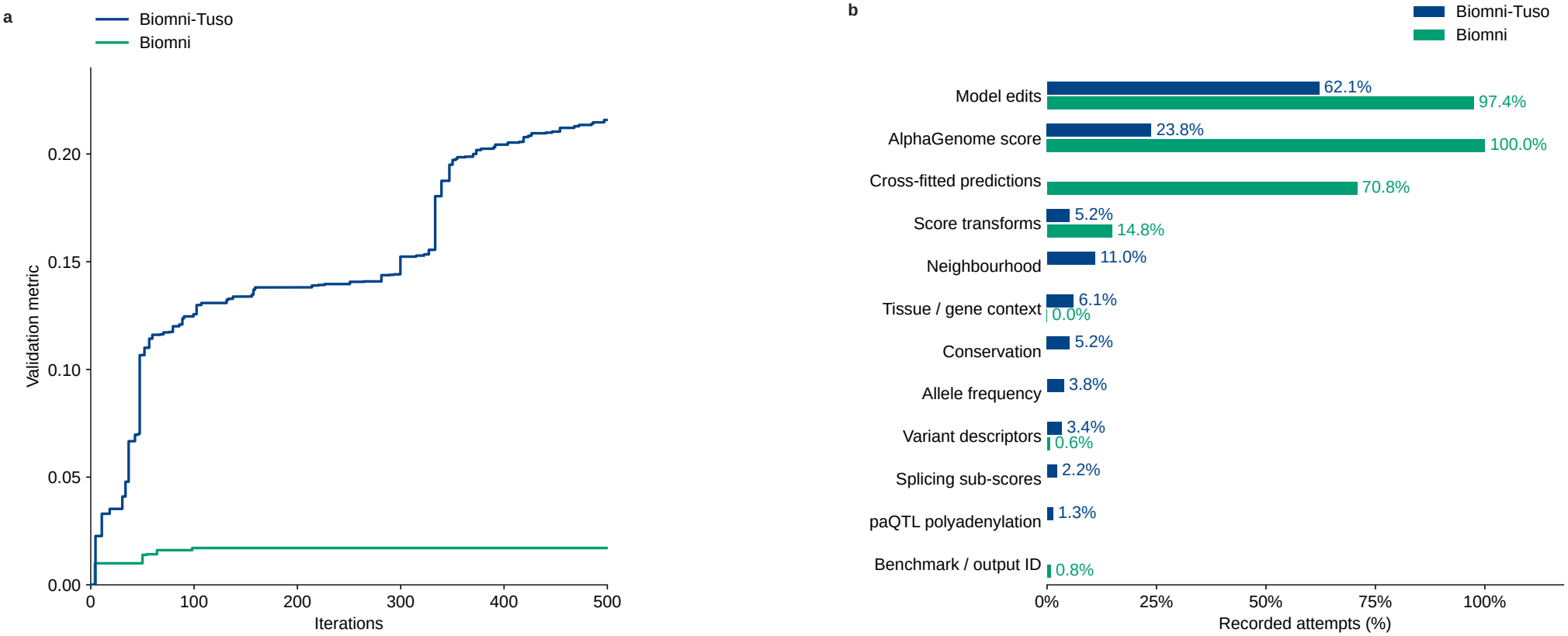
Development trajectories and feature exploration for TusoVEP. **(a)** Development benchmark score as a function of iteration for Biomni-Tuso (blue) and Biomni (green), each run for 500 iterations. **(b)** Percentage of attempts involving model edits or each indicated feature category. Categories are not mutually exclusive. Final evaluation results are reported in Fig. 5 and Supp. Fig. 25.

**Supplementary Figure 28.**
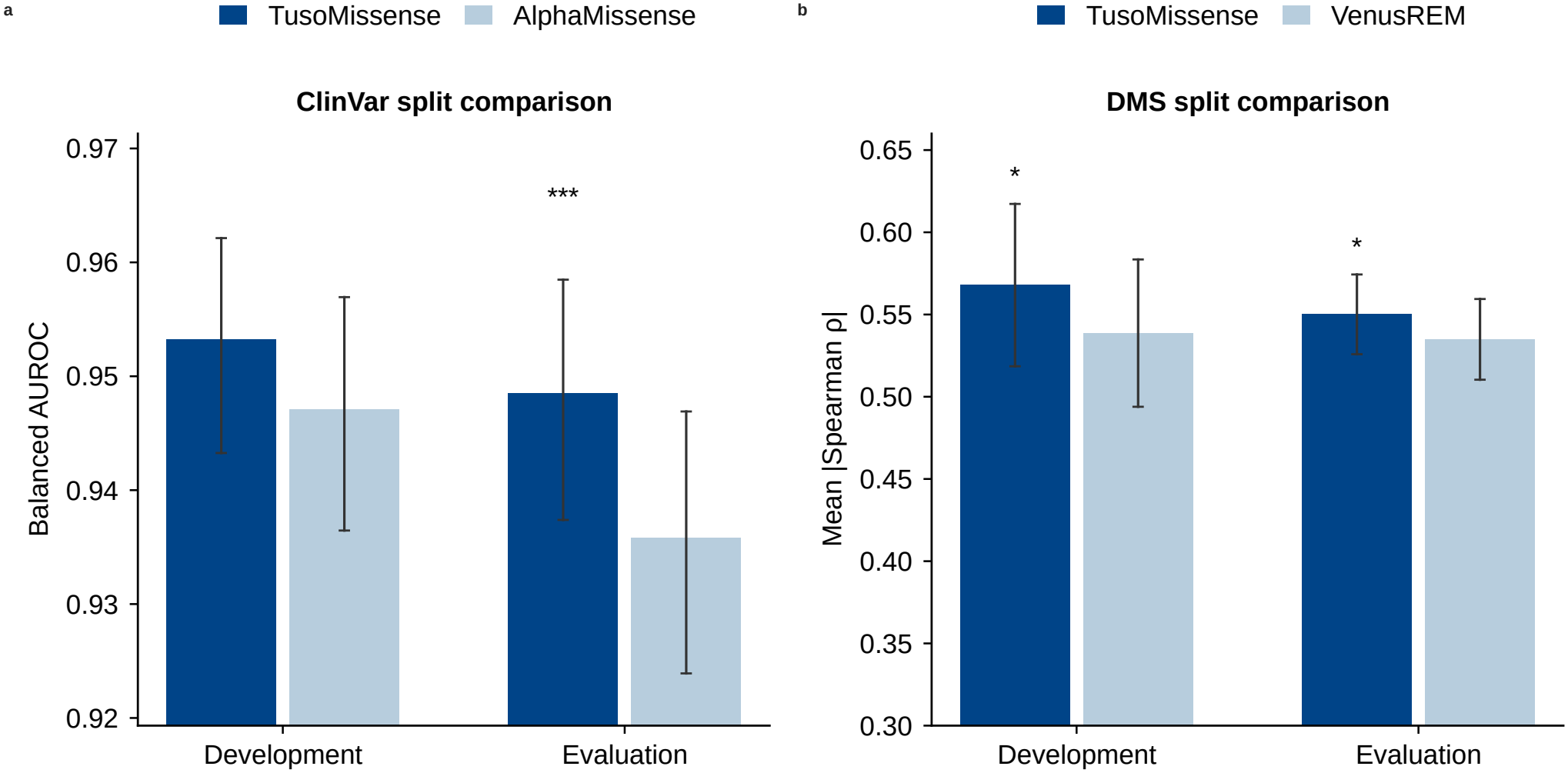
TusoMissense performance in development and evaluation cohorts. **(a)** Clinical pathogenicity prediction by TusoMissense and AlphaMissense in development and evaluation cohorts containing 10,652 and 9,862 variants, respectively. Scores are pooled within-gene-class-balanced AUROCs averaged over five balancing samples. **(b)** Functional prediction by TusoMissense and VenusREM across 43 development and 174 evaluation deep mutational scanning (DMS) assays. Scores are equally weighted mean absolute within-assay Spearman correlations. Dark and light blue bars denote TusoMissense and the comparator, respectively. Error bars denote 95% confidence intervals from 99,999 paired cluster-bootstrap samples, resampling genes in **a** and assays in **b**. Stars indicate two-sided bootstrap comparisons within each cohort, with Holm adjustment for the DMS comparisons (*, *P* < 0.05; **, *P* < 0.01; ***, *P* < 0.001). Cohort definitions and numerical results are reported in Supp. Table 10.

**Supplementary Figure 29.**
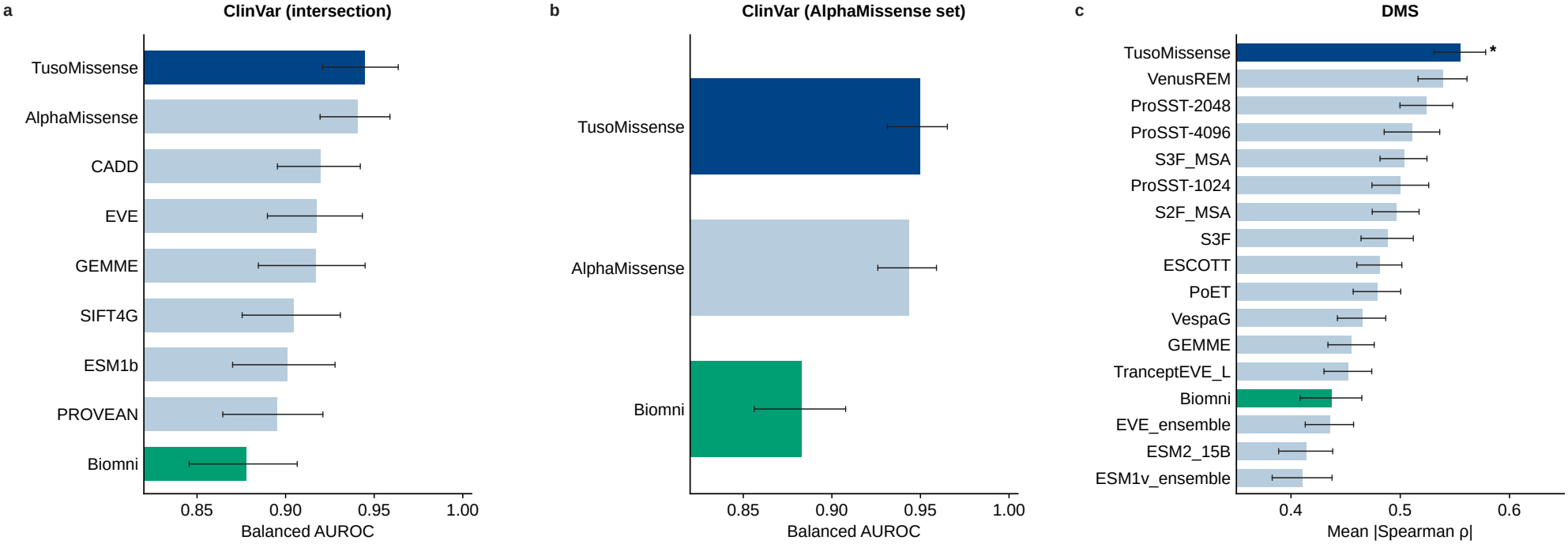
Comparison of TusoMissense and Biomni on matched clinical and DMS cohorts. **(a)** Clinical pathogenicity prediction in the test cohort, restricted to variants with predictions from all indicated methods. **(b)** Clinical pathogenicity prediction in the evaluation cohort. **(c)** Functional prediction across 552,281 single-substitution variants from 174 evaluation DMS assays with predictions from all 17 methods. Biomni was run for 500 iterations. Clinical and DMS metrics are as in Supp. Fig. 28. Blue, green, and light blue bars denote TusoMissense, Biomni, and published predictors^119–128^, respectively. Error bars denote 95% confidence intervals from 99,999 paired gene- or assay-cluster bootstrap samples. Stars indicate two-sided bootstrap comparisons of TusoMissense with the strongest observed comparator after Holm adjustment within the comparison family (*, *P* < 0.05; **, *P* < 0.01; ***, *P* < 0.001). Cohort definitions and numerical results are reported in Supp. Table 10.

**Supplementary Figure 30.**
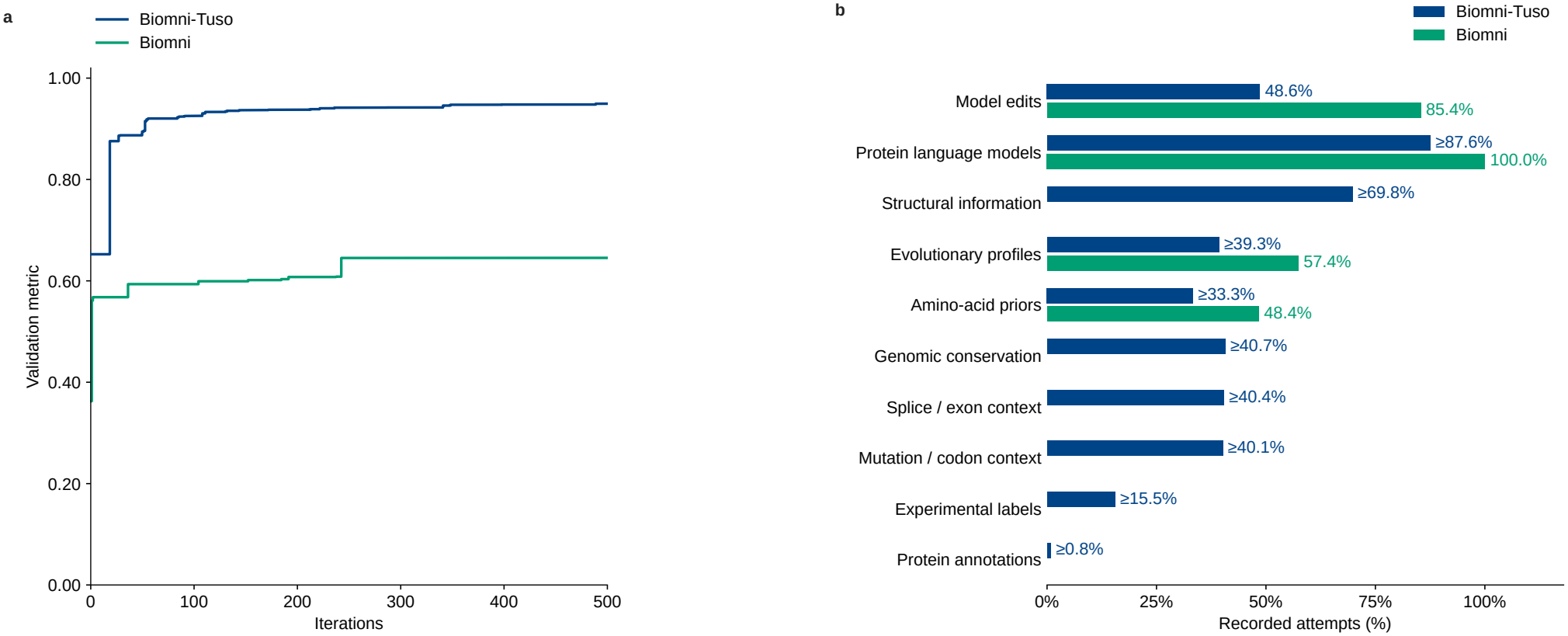
Development trajectories and feature exploration for TusoMissense. **(a)** Development benchmark score as a function of iteration for Biomni-Tuso (blue) and Biomni (green), each run for 500 iterations. **(b)** Percentage of attempts involving model edits or the indicated protein, structural, evolutionary, and genomic feature categories. Categories are not mutually exclusive; ≥denotes a lower bound on usage. Final clinical and functional evaluation results are reported in Fig. 6 and Supp. Fig. 29.

**Supplementary Figure 31.**
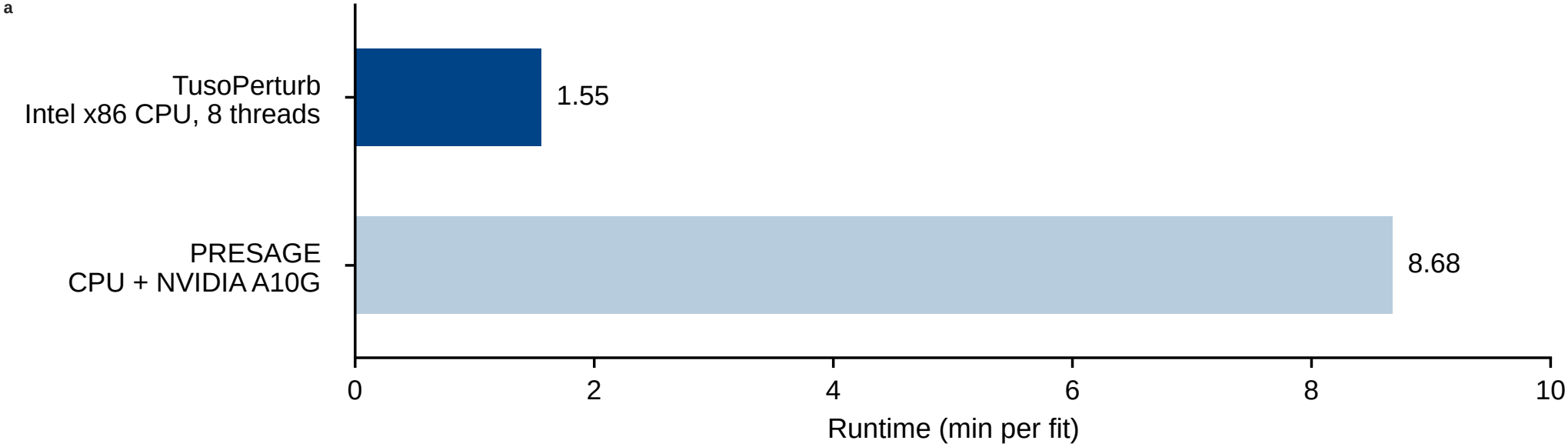
Runtime comparison of TusoPerturb and PRESAGE. **(a)** Mean runtime per expression-prediction workflow fit across 24 fits per method, comprising four datasets, two processing conditions, and three split seeds, with equal weight assigned to each dataset. TusoPerturb required 1.55 minutes using an eight-thread Intel x86 CPU without a GPU, compared with 8.68 minutes for PRESAGE using CPU and an NVIDIA A10G GPU, corresponding to a 5.58-fold runtime ratio. Timings include processing, reconstruction, and scoring.

**Supplementary Figure 32.**
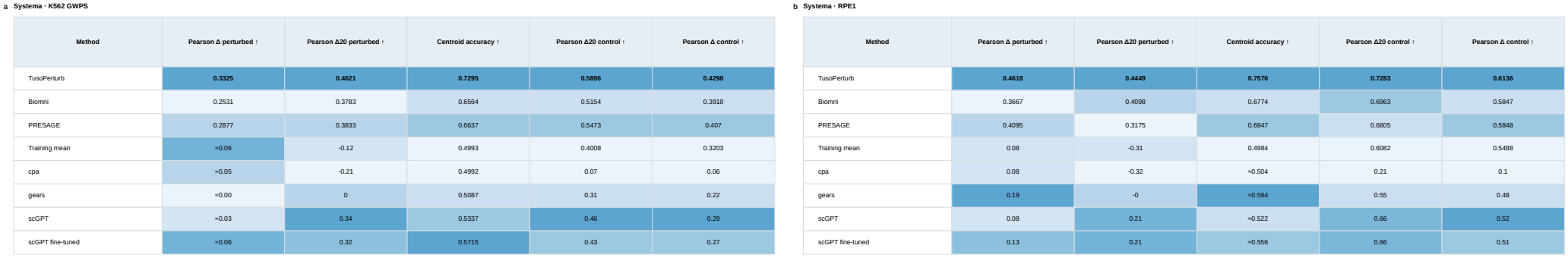
Systema results for unseen-gene perturbation prediction. **(a,b)** Results for K562 genome-wide and RPE1 essential screens, respectively. Rows denote methods and columns denote the five Systema metrics. Upward arrows indicate that higher values are better. Only point estimates are displayed. Blue shading denotes descriptive ranks within compatible evaluation-support groups; boldface marks TusoPerturb estimates that are best or tied for best within the corresponding group. Benchmark contexts and evaluation repeats are reported in Supp. Table 12; aggregate comparisons are reported in Fig. 7c and Supp. Table 14.

**Supplementary Figure 33.**
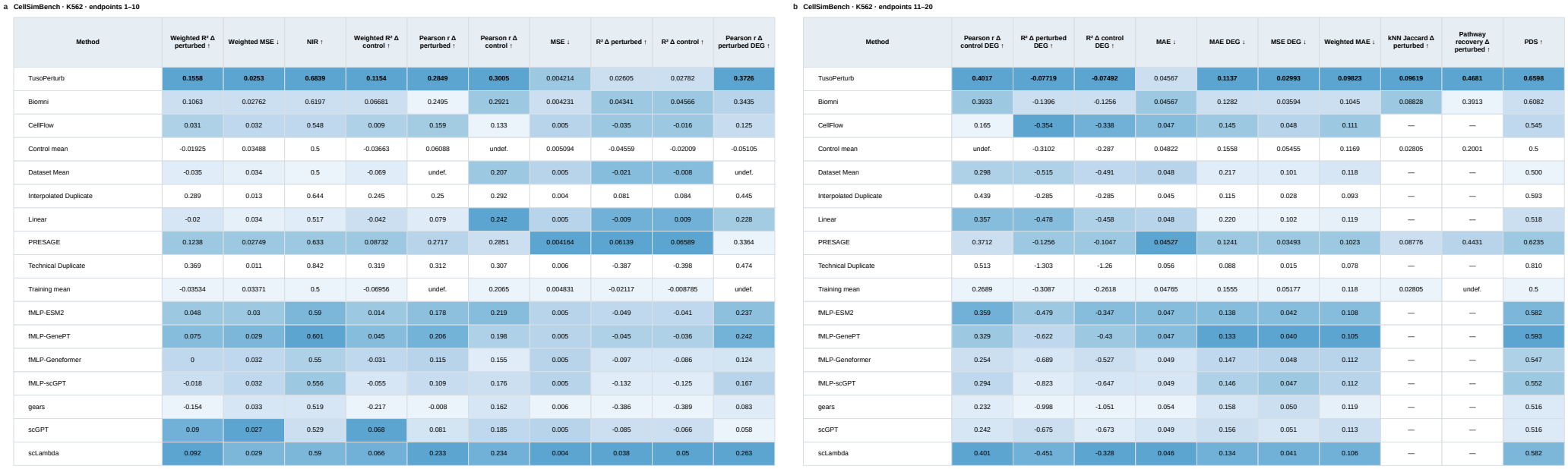
CellSimBench results for K562 essential perturbations. **(a,b)** Results for the first ten and remaining ten CellSimBench endpoints, respectively. Rows denote methods and columns denote metrics, including weighted and unweighted expression errors and correlations, normalized inverse rank (NIR), neighborhood similarity, and pathway recovery. Upward and downward arrows indicate whether higher or lower values are better. undef. denotes an undefined score. Only point estimates are displayed. Blue shading denotes descriptive ranks within compatible evaluation-support groups; boldface marks TusoPerturb estimates that are best or tied for best within the corresponding group. Benchmark contexts and evaluation repeats are reported in Supp. Table 12. The selected-metric comparison is reported in Fig. 7d.

**Supplementary Figure 34.**
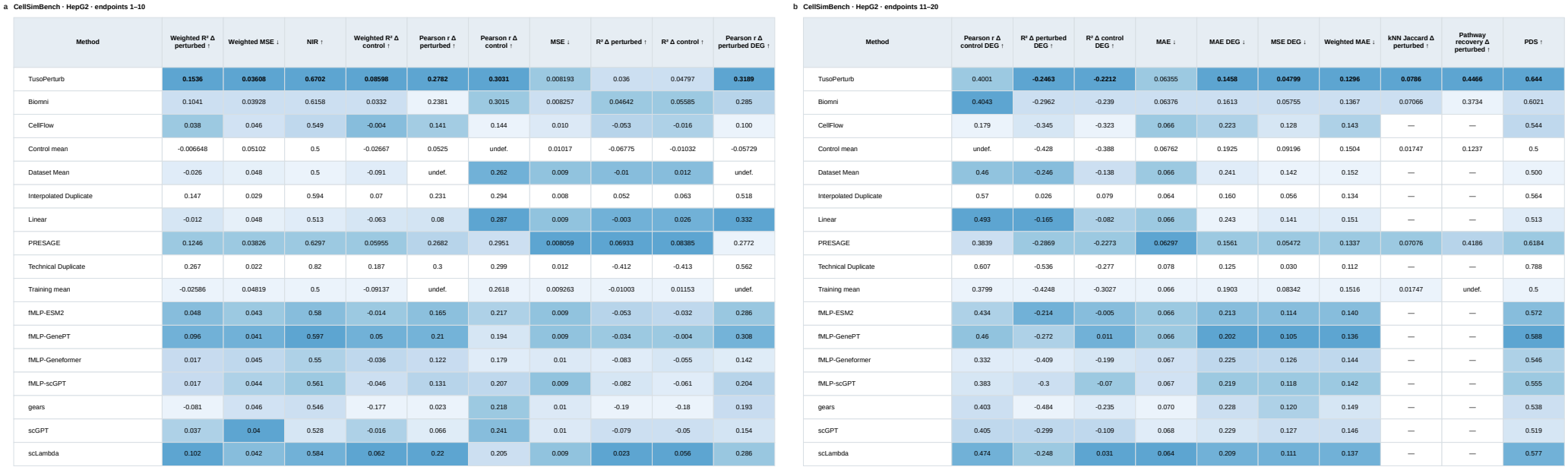
CellSimBench results for HepG2 perturbations. **(a,b)** Same as Supp. Fig. 33, but using the HepG2 screen instead of the K562 essential screen.

**Supplementary Figure 35.**
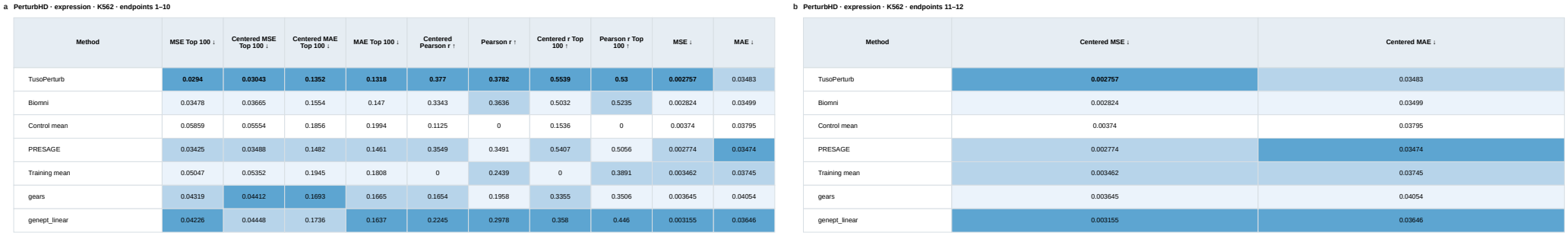
PerturbHD expression-prediction results for K562 essential perturbations. **(a)** Results for the ten primary expression-prediction metrics, including mean squared error (MSE), mean absolute error (MAE), and Pearson correlation across all genes or the top 100 differentially expressed genes. **(b)** Additional centered MSE and MAE results. Rows denote methods and columns denote metrics; upward and downward arrows indicate whether higher or lower values are better. Only point estimates are displayed. Blue shading denotes descriptive ranks within compatible evaluation-support groups; boldface marks TusoPerturb estimates that are best or tied for best within the corresponding group. Benchmark contexts and evaluation repeats are reported in Supp. Table 12; aggregate comparisons are reported in Fig. 7e and Supp. Table 14.

**Supplementary Figure 36.**
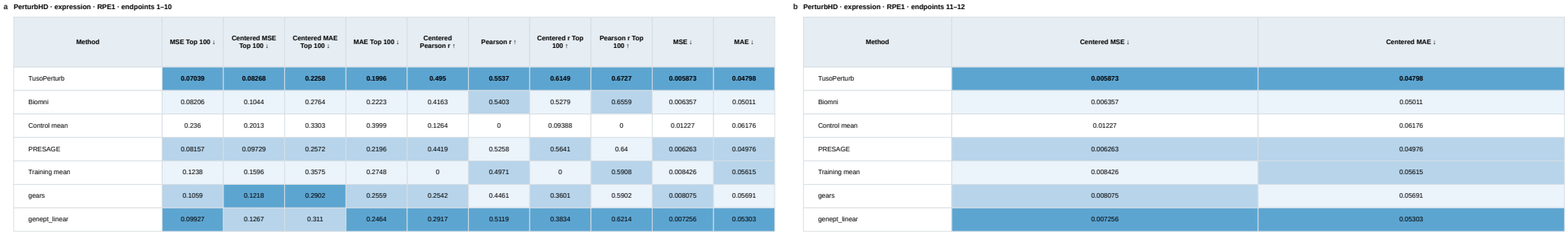
PerturbHD expression-prediction results for RPE1 essential perturbations. **(a,b)** Same as Supp. Fig. 35, but using the RPE1 essential screen instead of the K562 essential screen.

**Supplementary Figure 37.**
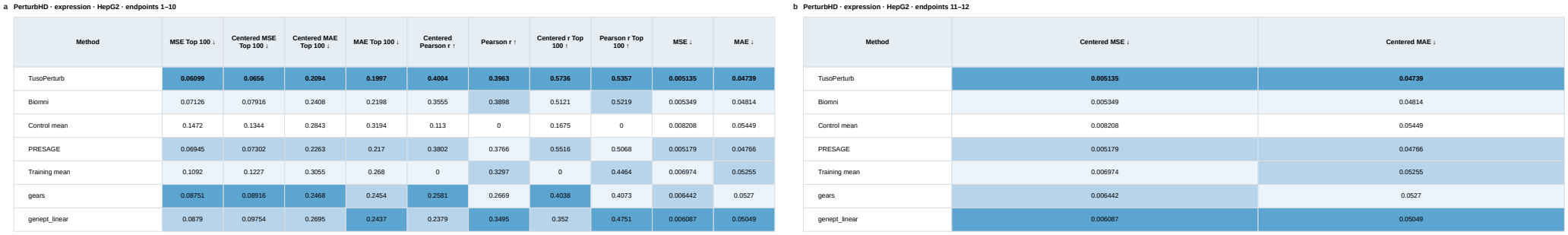
PerturbHD expression-prediction results for HepG2 perturbations. **(a,b)** Same as Supp. Fig. 35, but using the HepG2 screen instead of the K562 essential screen.

**Supplementary Figure 38.**
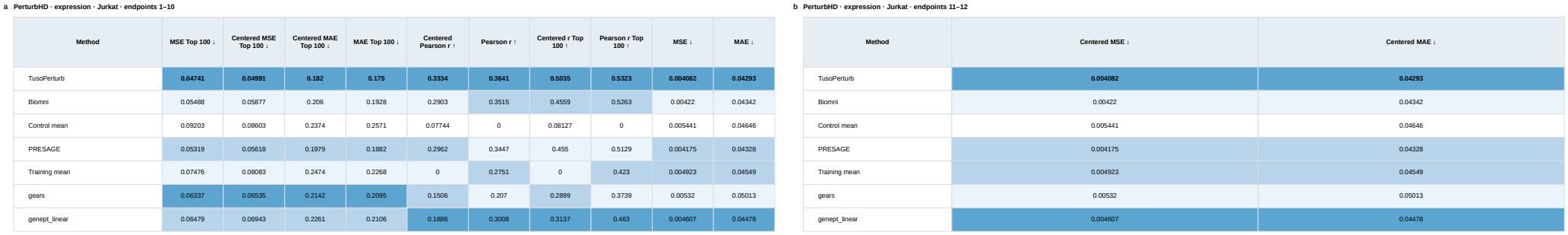
PerturbHD expression-prediction results for Jurkat perturbations. **(a,b)** Same as Supp. Fig. 35, but using the Jurkat screen instead of the K562 essential screen.

**Supplementary Figure 39.**
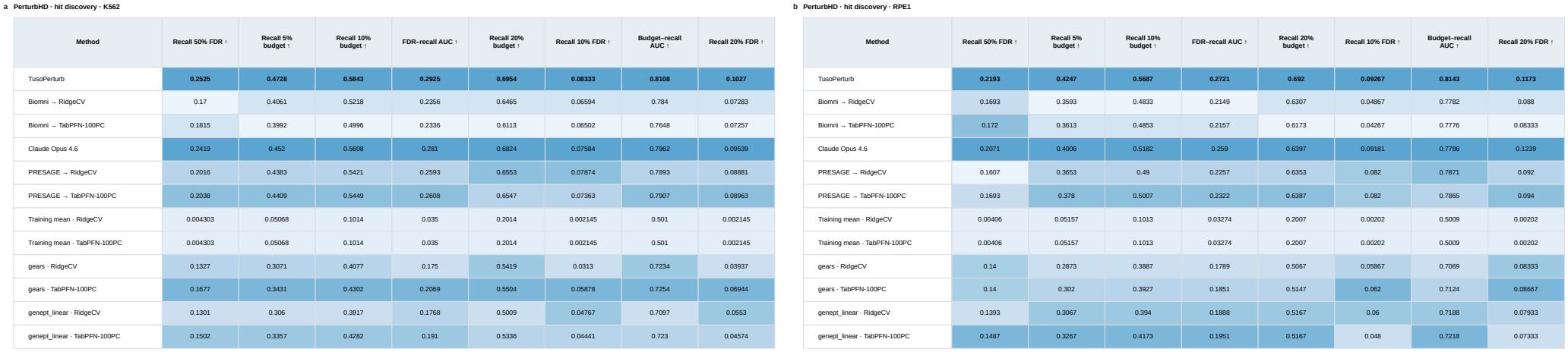
PerturbHD pathway-discovery results for K562 and RPE1 essential perturbations. **(a,b)** Results for K562 essential and RPE1 essential screens, respectively. Rows denote methods and columns denote the eight discovery metrics: recall at false discovery rate (FDR) thresholds of 10%, 20%, and 50%; recall at screening budgets of 5%, 10%, and 20%; and areas under the FDR-recall and budget-recall curves. All metrics are higher-is-better. Separate rows report RidgeCV and TabPFN-100PC downstream predictors where indicated. Only point estimates are displayed. Blue shading denotes descriptive ranks within compatible evaluation-support groups; boldface marks TusoPerturb estimates that are best or tied for best within the corresponding group. Benchmark contexts and evaluation repeats are reported in Supp. Table 12; aggregate comparisons are reported in Fig. 7f and Supp. Table 14.

**Supplementary Figure 40.**
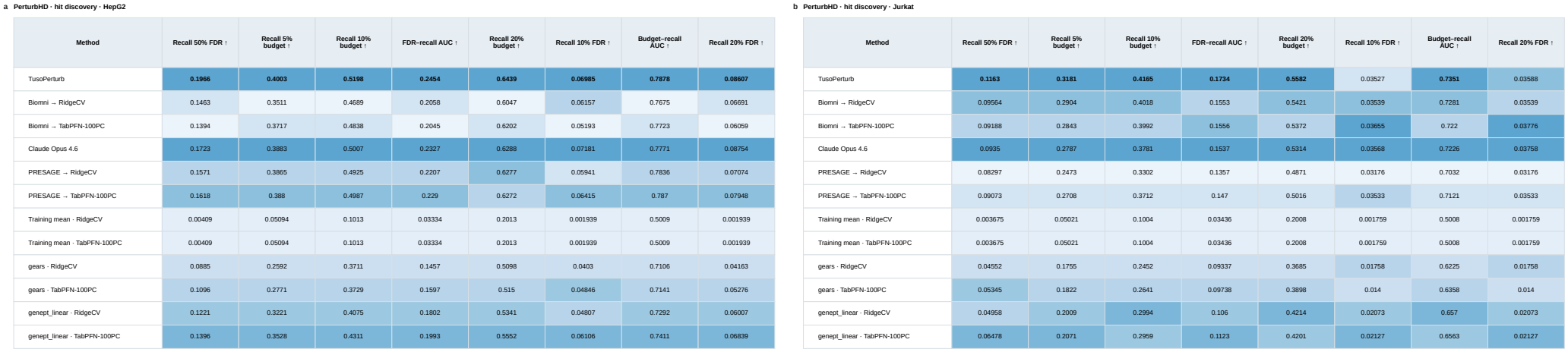
PerturbHD pathway-discovery results for HepG2 and Jurkat perturbations. **(a,b)** Same as Supp. Fig. 39, but using the HepG2 and Jurkat screens, respectively, instead of the K562 essential and RPE1 essential screens.

**Supplementary Figure 41.**
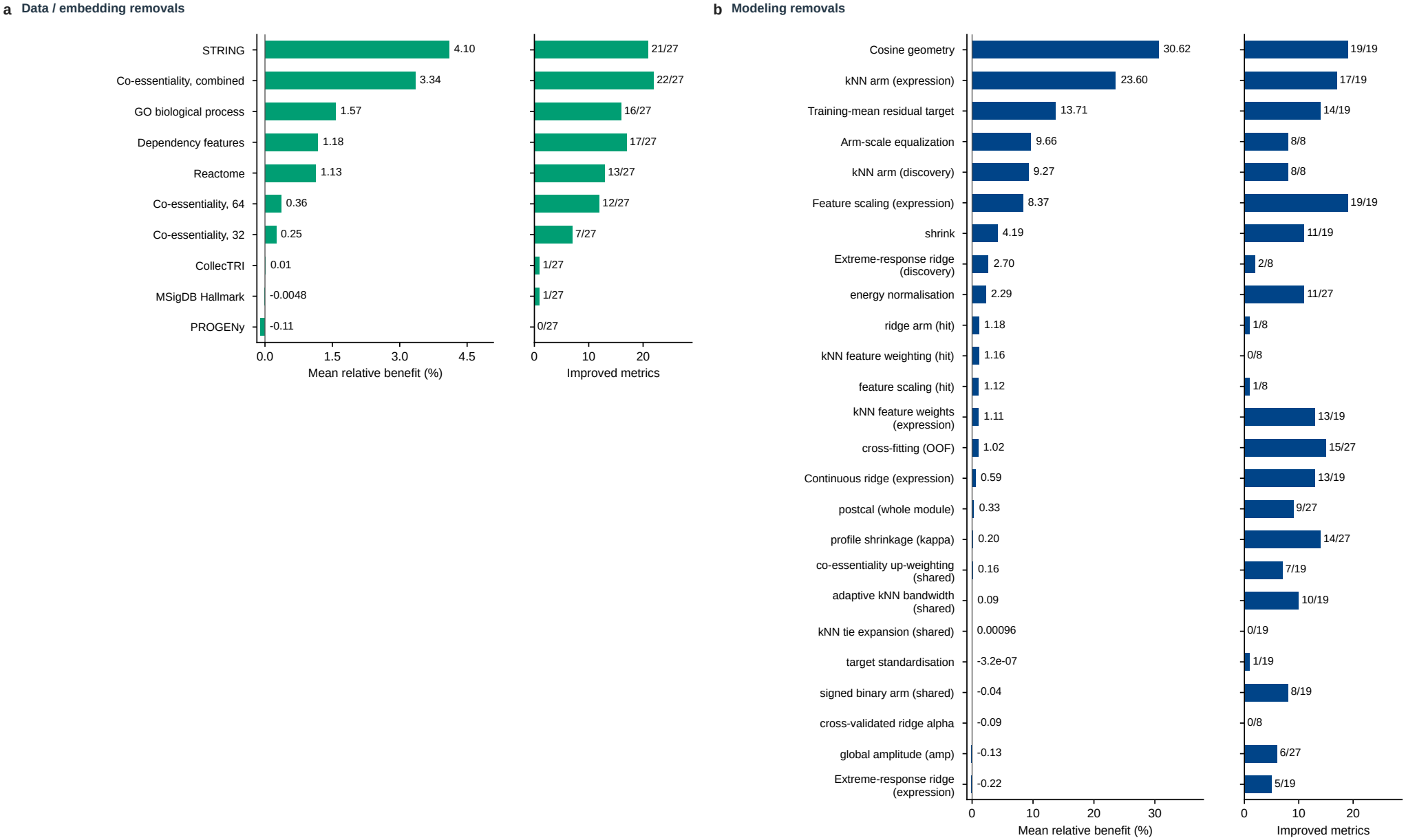
Ablation analysis of TusoPerturb. **(a)** Mean relative effects and numbers of significantly improved metrics for ten data and embedding removals. **(b)** Corresponding results for 25 modeling removals, including preprocessing, response construction, expression and discovery prediction, and calibration. Left plots show mean percentage effects, calculated from direction-adjusted full-minus-ablated differences divided by the absolute full-model dataset mean, with equal dataset weights within each metric before averaging across applicable metrics. Positive values favor the complete method. Right plots count metrics with a positive mean paired effect and an unadjusted two-sided one-sample *t*-test *P* < 0.05 across matched folds or split seeds. Labels give the number improved out of 19 expression metrics, eight discovery metrics, or 27 combined metrics, as applicable. Five removals that left predictions unchanged are excluded. Numerical results are reported in Supp. Table 15.

**Supplementary Figure 42.**
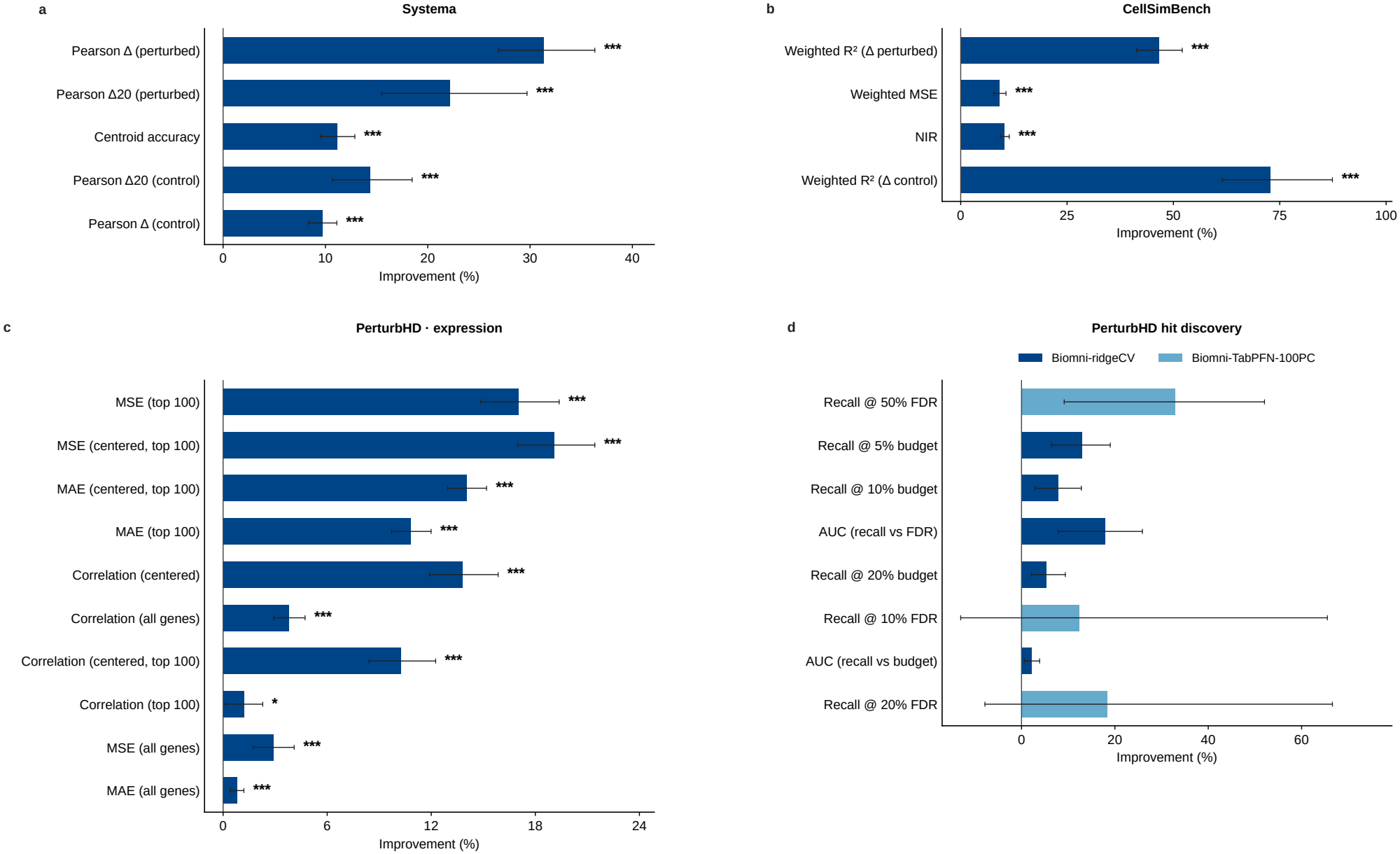
Comparison of TusoPerturb and Biomni across perturbation-prediction benchmarks. **(a-d)** Relative improvement over Biomni on Systema, CellSimBench, PerturbHD expression, and PerturbHD discovery, respectively. Biomni was run for 500 iterations. Bars report 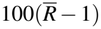, where *R* is TusoPerturb/Biomni for higher-is-better metrics and Biomni/TusoPerturb for lower-is-better metrics, averaged equally over eligible datasets. Panel **d** reports separate comparisons with Biomni’s RidgeCV and TabPFN-100PC discovery predictors, giving 27 comparisons in total. Benchmark contexts are reported in Supp. Table 12.

**Supplementary Figure 43.**
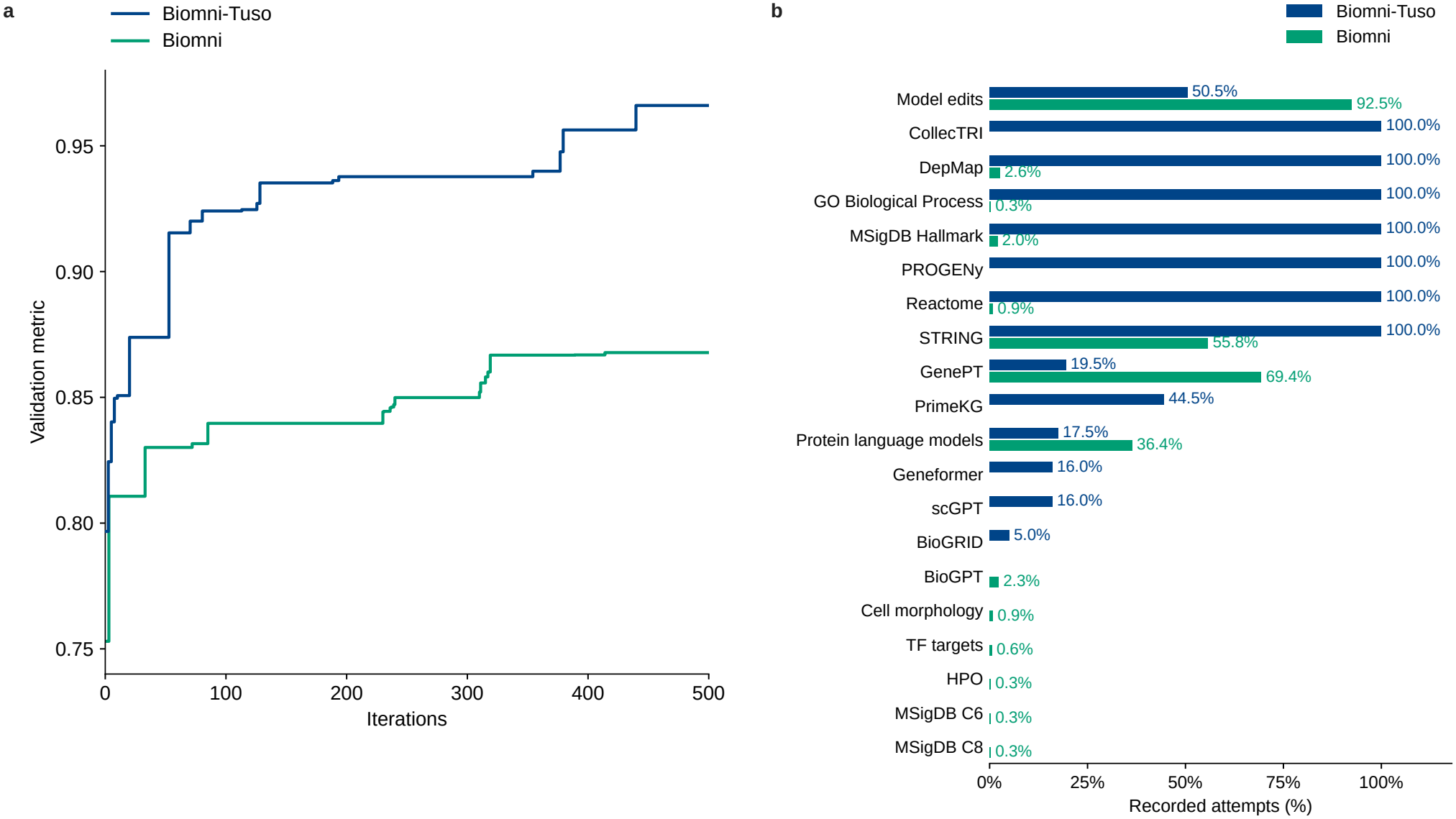
Development trajectories and data exploration for TusoPerturb. **(a)** Development benchmark score as a function of iteration for Biomni-Tuso (blue) and Biomni (green), each run for 500 iterations. **(b)** Percentage of attempts involving model edits or each indicated gene representation or data source. Categories are not mutually exclusive. Final evaluation results are reported in Fig. 7 and Supp. Fig. 42.

